# Cell type Interaction Decomposition resolves bulk gene co-expression into cell type abundance and co-regulation

**DOI:** 10.64898/2026.12.04.771454

**Authors:** Won-Min Song

## Abstract

Gene co-expression in bulk RNA-seq is widely used to nominate pathways, regulators and ligand-receptor interactions, yet each bulk correlation mixes co-regulation within and between cell types with shifts in cell type composition. Here we present Cell type Interaction Decomposition (CID), which takes the output of single-cell-guided deconvolution and splits the bulk covariance of each gene pair exactly into a cell type × cell type matrix, and each entry into abundance, co-regulation and recruitment-like components with studentized tests. Across four melanoma immunotherapy cohorts, the co-abundance of cell types accounted for most ligand-receptor co-expression and was the only component that replicated between cohorts. In three primary melanoma cohorts, CID resolved bulk co-expression networks into cell type-specific subnetworks, and connectivity in the tumor subnetwork tracked CRISPR gene dependency about twice as strongly as in the bulk networks. In simulated tissues, CID assigned planted signals to their designed components and ranked ligand-receptor interactions above a median-activity call, and its recruitment-like calls were supported by spatial co-localization in melanoma metastases. Deconvolution error inflated false positives, which an empirical null corrected at a cost in power. CID is available as an open-source R package.

## Introduction

Bulk RNA-seq is among the most abundant high-throughput sequencing data due to its accessibility and low cost, and its publicly accessible cohorts far outnumber single-cell and spatial datasets. The large sample sizes allow reliable identification of disease-relevant biomarkers and pathways. However, the mixed nature of signals from diverse cell types in bulk RNA-seq blurs the cell type resolution, hence obscures the pathways and mechanisms discovered from respective studies. Accordingly, methods that estimate samplewise cell type-specific expression, such as CIBERSORTx, TCA, bMIND, BayesPrism and CODEFACS, have been developed to inform cell type-resolved gene expressions on the count scale (1–5). These cell type deconvolution methods act on the premise that bulk expression of a gene is the sum of abundance × per-cell expression over cell types (6), and have been instrumental to pinpoint cell populations whose abundance shifts in different conditions across different tissues (7–10).

On the other hand, cell type resolved gene covariances have not been addressed to dissect cell type contexts of gene interaction signals in bulk RNA-seq data. Gene interaction network analysis, also known as gene co-expression analysis, has been instrumental to identify *de novo* pathways and regulators of disease progression/therapy responses as potential therapeutic targets (11–20). Underlying these, pairwise gene correlation is measured on log-normalized expression, where the mean-variance relationship is stabilized (21, 22), and widely used network frameworks such as WGCNA and MEGENA are built on this (23, 24). The logarithmic scales in inferring these gene correlations conflict with the count scales upon which cell type specific gene expressions are inferred, and consequently, this alone cannot tell how much of a bulk correlation arises within a cell type, between two cell types, or from shifts in cell type composition(25).

Herein, we introduce Cell type Interaction Decomposition (CID) to bridge this gap to understand how the ecosystems of distinct cell types contribute to the pairwise gene covariances. Per gene pair, CID calculates the exact contributions from distinct cell types and their pairwise interactions, and compartmentalizes these contributions further into gene co-regulations and abundances. This framework allows seamless translation of the CID decomposed covariances to identify i) significant ligand-receptor (LR) interactions between different cell types, and ii) recruitment-like events to detect significant cell type influx/outflux associated to genes or certain cell types.

We validate CID through simulated data with ground-truth. Firstly, we generated simulated bulk RNA-seq with ground-truth gene co-regulations and cell type co-abundances to evaluate whether CID detects the co-regulations and co-abundances amongst different cell types as intended. We further generated spatially resolved single-cell RNA-seq with ground-truth abundances, cell type specific gene regulatory networks and LR interactions to assimilate complex tissue ecosystem.

We applied CID to real data to provide insights on relevant cell type resolved gene interactions and pathways. I) CID was applied in conjunction with gene co-expression networks from multiple primary melanoma bulk RNA-seq cohorts to resolve cell type specific gene networks. II) Using spatial transcriptomes of metastatic melanoma, we validated CID’s capacity to detect the recruitment-like events through generating pseudo-bulk RNA-seq with the ground-truth spatial contexts. III) Lastly, we applied CID to LR interactions in multiple immune checkpoint blockade (ICB) treated melanoma cohorts to facilitate nomination of cell type resolved genes interactions that differ between non-responders and responders.

Overall, we present CID as a versatile framework to advance the synergy between bulk RNA-seq and single-cell/spatial RNA-seq data and gain robust insights on the pathways and mechanisms underlying tissue of interest.

## Materials and Methods

### Overview and notation

CID dissects the covariance of two genes in log2 bulk RNA-seq into cell type × cell type terms, using cell type-resolved expression from single-cell-guided deconvolution. First, bulk expression is deconvolved into cell type-resolved expression and mRNA fractions. Second, each sample’s centered log2 bulk value is split exactly into cell type contributions by the logarithmic mean Divisia index (LMDI) (26–28), such that the bulk covariance of genes *g* and *h* decomposes into a *K* × *K* matrix of cell type × cell type covariances (the CID matrix), with within-cell type covariances on the diagonal and cross-cell type covariances off the diagonal. Third, each entry is split into abundance (A), per-cell co-regulation (E) and mixed (M) blocks by a two-factor LMDI, and tested by a studentized covariance statistic.

For sample *i*, gene *g* and cell type *k*, *T_ig_* denotes the count scale bulk expression, *b_ig_* its log2 value, *Z_ikg_* the cell type-resolved count expression, *w_ik_* the abundance and *x_ikg_* the per-cell expression (notation in **Supplementary Table 1**). The linear-scale bulk is a sum of abundance × per-cell expression terms plus a remainder η that carries the prior count:

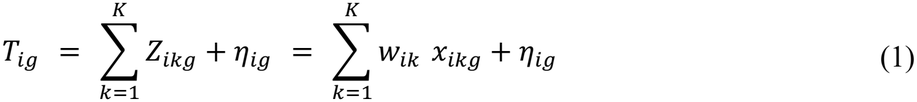

### Biological Resources

The single-cell reference was the melanoma atlas of Biermann et al. (29) (GEO: GSE200218), and the spatial data were the Slide-seqV2 sections of the same study (GEO: GSE185386). Bulk RNA-seq came from three primary melanoma cohorts (TCGA SKCM (30), Kunz et al. (31) and Badal et al. (32)) and from the ICB cohorts of Liu et al. (33), Riaz et al. (34), Gide et al. (35) and Hugo et al. (36). Accessions are given under Data availability.

### Normalization and cell type-resolved expression

#### Bulk normalization

Raw counts *c_ig_* were normalized by trimmed mean of M-values (TMM) factors *f_i_* in edgeR (37). With library size *ℓ_i_*, the effective library size is *N_i_* = *ℓ_i_ f_i_* and *y_ig_* = 10⁶ *c_ig_* / *N_i_*. Log2 expression *b_ig_* was computed with an average prior count of 2 scaled to each library, as in edgeR’s cpm(log = TRUE). All CID covariances are computed on *b_ig_*.

#### Cell type-resolved expression

Bulk CPM *y_ig_* was deconvolved with InstaPrism (38), a fast implementation of BayesPrism (4), against a single-cell reference. For the melanoma cohorts, we used the Biermann et al. (29) atlas at cell-state resolution (*K* = 24 states), after removing low-quality cells, doublets and contaminants. The expected expression of each gene in each cell state gives *Z_ikg_*, which sums over cell types to the input bulk (Σ*_k_ Z_ikg_* = *y_ig_*).

#### Cell type abundance

Abundance is the mRNA fraction of each cell type. If per-cell expression is defined as *Z_ikg_* divided by the share-scaled fraction (the share of each cell type in the total deconvolved expression of a sample, Σ_g_ Z_ikg_ / Σ_g_ y_ig_, which sums to one over cell types), log *x_ikg_* carries a factor −log *f_i_* shared by all genes and cell types, which inflates the co-regulation and mixed blocks when TMM factors vary with composition. To remove it, each cell type profile is closed at 10⁶:

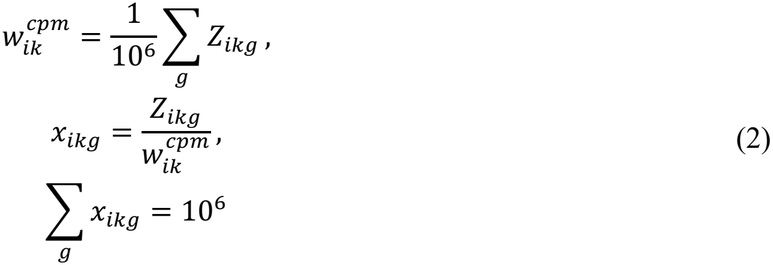

such that the normalization factor moves into the abundance contribution (Σ*_k_ w*^cpm^*_ik_* ≈ 1/*f_i_*; mrna_fractions(*Z*, scale = “cpm”)). All analyses reported here use *w*^cpm^ (a comparison with the share-scaled abundance in the Liu cohort is given in **Supplementary Table 2**).

#### Size factor as a separate term

Under this closure, the size factor *s_i_* = Σ*_k_ w*^cpm^*_ik_* is shared by every cell type of a sample. Since *f_i_* also tracks composition (**Supplementary Figure S1**), we factor it out as a third LMDI factor, writing *Z_ik_* = *s_i_* · (*w_ik_* / *s_i_*) · *x_ik_*. The per-cell expression contribution is unchanged, and the abundance contribution then reflects the closed composition *w_ik_* / *s_i_* only. Covariance terms that involve the size factor contribution are reported as a separate size block that is not tested, so that A + E + M + size equals the LMDI total exactly. Details and a sensitivity analysis are in **Supplementary Methods**.

### Decomposing log2 bulk covariance by cell type (LMDI)

We split each sample’s centered log2 bulk value exactly into cell type contributions by the LMDI (26–28), an index decomposition method that leaves no residual and does not rescale contributions to force them to add up. The logarithmic mean of two positive numbers is defined by

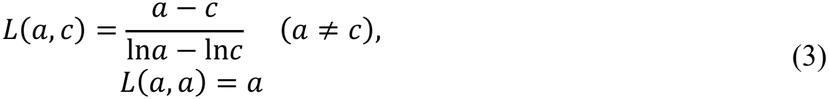

#### Reference levels and contributions

For gene *g*, let *G_g_* be the geometric mean of *T_ig_* across samples, and treat η as component *K* + 1. The reference level of each component is its average share of the bulk, scaled to *G_g_*. Since both the components and their references sum to the bulk, the centered log2 bulk value splits exactly:

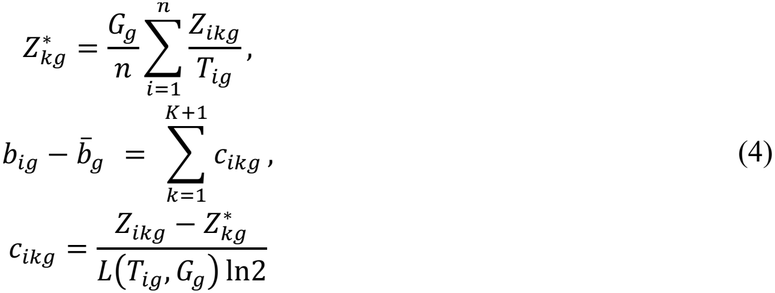

Notably, cell type *k* is credited with its departure from its own usual level (*Z_ikg_* − *Z*\**_kg_*), and not with its share of the gene. Hence, a cell type that expresses gene *g* at a high but stable level contributes little, however large its share.

#### Cell type × cell type covariance

For an ordered gene pair (*g*, *h*), e.g. ligand *g* and receptor *h*, the CID matrix is the covariance between the contribution of gene *g* in cell type *k* (the sender) and that of gene *h* in cell type *l* (the receiver). Since the covariance is bilinear, the bulk covariance equals the sum of all entries (see detailed derivation in **Supplementary Methods**):

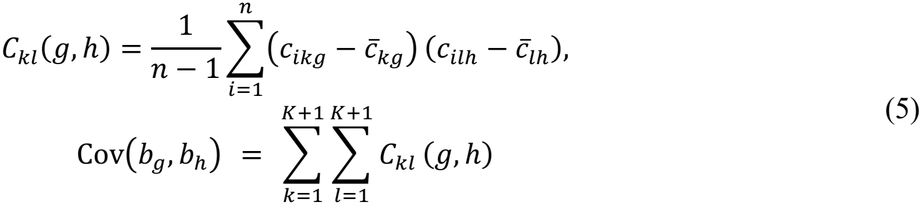

Grouping the entries gives the within-cell type terms (*k* = *l* ≤ *K*), the cross-cell type terms (*k* ≠ *l*, both ≤ *K*) and the η terms (*k* or *l* = *K* + 1). We report each entry on the correlation scale, *ρ_kl_* = *C_kl_* / (sd(*b_g_*)·sd(*b_h_*)), on which all entries plus the η terms add up to the bulk Pearson correlation. A single entry can exceed 1 in absolute value when the contributions of different cell types cancel, e.g. when tumor and immune abundance trade off.

### Separating abundance from per-cell co-regulation (two-factor LMDI)

Two genes can co-vary within cell type *k* only because the amount of *k* varies across samples, without any change in per-cell expression. To separate such abundance-driven covariance from co-regulation, we write the per-cell expression into *Z_ikg_* = *w_ik_ x_ikg_* and factor each reference level in the same way, *Z*\**_kg_* = *w*\**_kg_ x*\**_kg_*, with the per-cell reference *x*\**_kg_* set to the geometric mean of *x_ikg_* across samples. Since ln *Z* − ln *Z*\* = ln(*w* / *w*\*) + ln(*x* / *x*\*), the logarithmic-mean identity splits each LMDI contribution exactly into an abundance contribution (*a*) and a per-cell expression contribution (*e*):

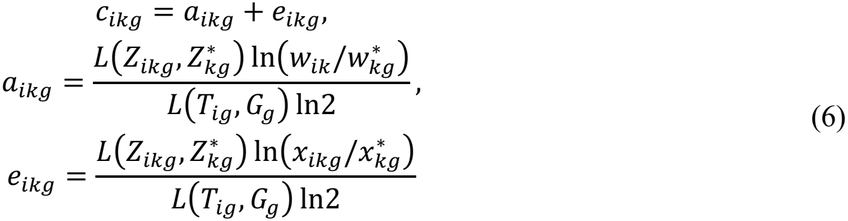

Substituting *c* = *a* + *e* into Eq. (5) gives the three blocks of Eq. (14): *A_kl_* = Cov(*a_kg_*, *a_lh_*), *E_kl_* = Cov(*e_kg_*, *e_lh_*) and *M_kl_* = Cov(*a_kg_*, *e_lh_*) + Cov(*e_kg_*, *a_lh_*) (**Supplementary Table 3**). All blocks are reported on the correlation scale. We report all three, since some abundance-coupled covariance is biologically meaningful: for instance, a chemokine that recruits receptor-bearing cells appears in M at the sender → receiver entry.

### Statistical Analyses

#### Studentized test statistic

The contributions of both genes carry composition-dependent scaling: in *a_ikg_* and *e_ikg_*, sample *i* is weighted by functions of the composition that are shared across genes. Under the null of no co-regulation, the contributions of the two genes are therefore uncorrelated but not independent. Permuting samples assumes exchangeability, and the permutation distribution becomes too narrow. DiCiccio & Romano (39) showed that studentization restores validity: the studentized permutation test is exact under independence, and asymptotically valid for uncorrelated but dependent variables.

For a block entry with centered per-sample contributions *u* and *v* (*u* = *e_kg_* and *v* = *e_lh_* for E), let *d_i_* = *u_i_ v_i_*. For M, *d_i_* is the sum of the two cross products of the centered *a* and *e* contributions. The test statistic is

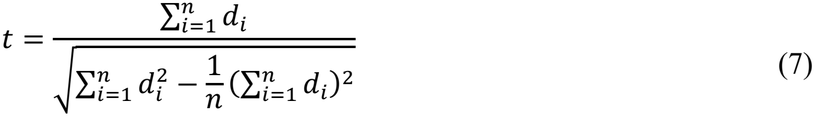

which has the form of a heteroscedasticity-consistent *t* statistic for a covariance. Then, the p-value is given by *p* = 2Φ(−|*t*|).

#### Multiple testing and filters

P-values were adjusted by the Benjamini-Hochberg (BH) procedure (40) across the K² entries of each gene pair, separately for each block. An entry was called significant at BH adjusted *p* < 0.05 when both genes were detected (count > 0) in ≥ 5% of reference cells of their cell types. We further applied |ρ| ≥ 0.01. All tests are two-sided.

#### Empirical-null recalibration for deconvolved inputs

When *Z* is estimated from bulk, every gene pair tested in an entry (*k*, *l*) inherits the same estimation error, and the studentized statistics of the E and M blocks are shifted and over-dispersed under the null. Following Efron (41), for each directed entry (*k*, *l*) and block, we estimated the null from the tested pairs by central matching, with μ₀ the median of *t* and σ₀ its interquartile range divided by 2Φ⁻¹(0.75), and re-standardized

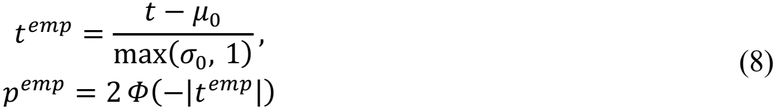

followed by BH adjustment. Entries with fewer than 30 finite statistics used the fit pooled across entries of that block, and σ₀ ≥ 1 prevents the over-correction beyond the nominal significance. The fit assumes that most tested pairs in an entry do not interact, which holds for the E and M blocks of an LR screen; we did not apply it to the abundance block, where composition makes covariation pervasive by design.

#### Software and use of generative AI

CID is implemented as an R package (version 0.2.0; see Data availability). Code for the package and the analyses was developed with the assistance of a generative AI tool, Claude (Anthropic; primarily the Claude Opus 5.5 and Claude Fable 5.2 models, accessed between 23 October and 30 November 2026). All code and results were reviewed and verified by the author (see Acknowledgements).

### Simulation framework

#### Generative simulation

We developed a simulator (simulate_cid_components) that generates bulk RNA-seq from known cell type proportions under the model assumed by the decomposition, *Z_ikg_* = *w_ik_ x_ikg_*. We simulated *K* = 4 cell types (tumor, T cell, myeloid, fibroblast), six planted genes and 3,000 background genes. Cell type abundance was logit-normal (mean shares 67%, 13%, 11% and 9%). Each sample had a recruitment factor *r_i_* and a myeloid co-regulation factor *f_i_*, drawn independently from N(0, 1). Three kinds of covariance were planted: A1–A2, two T cell-specific genes that co-vary through T-cell abundance only; B1–B2, two myeloid genes whose per-cell expression follows *f_i_* (log effect 0.5); and L–R, a tumor ligand whose per-cell expression follows *r_i_* (0.6) while *r_i_* also raises T-cell abundance (0.8) with R, a T cell-specific receptor. Every gene in every cell type received independent log-scale noise (SD *σ_x_*, default 0.1), each cell type profile was closed to 10⁶, library sizes varied log-normally around 30 million reads, and counts were Poisson. In place of deconvolution, the true cell type proportions were rescaled to add up to the observed bulk CPM, so that only sequencing noise separates the proportions from the truth. Each dataset was then processed by the same pipeline as the real data. Distributions, parameter values and expected results are given in **Supplementary Methods** and **Supplementary Tables 4–7**.

#### Null calibration and noise sensitivity

Gene pairs drawn at random from the background share no factor; hence, any E, M or P call is a false positive, and the false-positive rate is the fraction of all K² entries with *p* < 0.05. We compared the plain and studentized permutation tests on 150 pairs at *n* = 120 (200 permutations each), and the normal approximation on 250 pairs each at *n* = 25 and 50 (**Supplementary Table 8**). For noise sensitivity, we varied the spread of the cell type profiles and *σ_x_* over ten levels from 0.1 to 3, one at a time, with 50 datasets per level, and scored detection in the intended block, mismatch to another block and the null false-positive rate (**Supplementary Section 1.1**; **Supplementary Figure S2**).

#### scMultiSim tissues

We further validated CID with scMultiSim (42), which simulates single cells with a ground-truth gene regulatory network (GRN) within each cell and ligand-receptor signaling between neighboring cells on a spatial grid (**Supplementary Figure S3a**). Each bulk sample was one tissue of 400 cells (Tumor, Fibro, Tcell, Myeloid) with logit-normal composition, summed into a pseudobulk and drawn with Poisson noise at ∼20 million reads. All tissues shared the 100-gene, 6-TF GRN, the cell type identities and two LR pairs (Tumor → Tcell and Fibro → Myeloid). A samplewise factor drove a particular transcription factor, TF80, in Myeloid cells only (15 GRN targets; expected to be in E block as significant co-regulation at Myeloid × Myeloid interactions), a recruitment factor raised a ligand per Myeloid cell and Tcell abundance (expected in M), and a pair of T cell markers carried abundance only. Nulls were 200 gene pairs with no shared regulator or regulatory path. The extended design used eight LR pairs on eight directed cell type pairs. Settings and the patches applied to scMultiSim 1.2.0 are listed in **Supplementary Methods**.

#### Cell type-specific expression

CID was applied to the ground-truth cell type proportions, and to InstaPrism deconvolution against a separately simulated single-cell reference (1,800 cells). A third arm used MuSiC cell fractions (43) estimated against the same reference. For methods that estimate only fractions, the bulk was allocated to cell types with the fractions *ŵ_ik_* and the reference mean profiles *φ_kg_*:

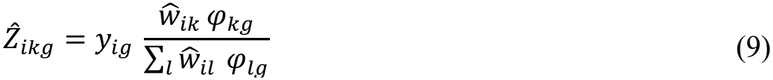

and the mRNA fractions were derived by CPM closure as above (**Supplementary Section 1.2**; **Supplementary Figure S4c**). As an upper bound, the same tests were applied to the true per-cell profiles (oracle).

#### Comparison with other ligand-receptor calls

LIRICS (5) calls an interaction active in a sample when the ligand and the receptor exceed their median expression in the deconvolved profiles of the sender and the receiver. We re-implemented this activity rule and tested the association of ligand-high senders with receptor-high receivers across samples, with the Spearman correlation of the deconvolved profiles and the bulk Pearson correlation as baselines. Designed entries were ranked against null entries by AUROC, and counted as detected at BH-adjusted *p* < 0.05 over all candidate entries.

The deconvolution benchmark on real-gene pseudobulk (InstaPrism, MuSiC, CIBERSORT (44) and xCell (45)) and the power analysis by sample size are described in **Supplementary Methods** (**Supplementary Sections 1.3 and 1.4**; **Supplementary Figures S5 and S6**; **Supplementary Table 9**).

### Application to primary melanoma co-expression networks

#### Cohorts and networks

We used the bulk RNA-seq counts of three primary melanoma cohorts: TCGA SKCM (*n* = 103) (30), Kunz et al. (31) (*n* = 56) and Badal et al. (32) (*n* = 51). The MEGENA co-expression network (24) of TCGA SKCM was taken from our previous work (11), and the networks of the Kunz and Badal cohorts were built for this study using same workflow applied to the TCGA SKCM cohort. As a baseline comparison, we used MEGENA networks separately built from log2-CPM normalized tumor-specific expression of each cohort (**Supplementary Section 2**).

#### Deconvolution

Counts were TMM-normalized to log2 CPM with prior count 2 and deconvolved by InstaPrism against the Biermann et al. (29) reference at cell-state resolution (24 states). The cell type-resolved expression was then summed into 7 major cell types (B/plasma, endothelial, epithelial, myeloid, stromal, T/NK and tumor cells), and abundance was closed at 10⁶ CPM per cell type over all deconvolved genes.

#### CID on network edges

Every edge with both genes resolved by deconvolution (40,512, 41,361 and 40,639 edges in Kunz, Badal and TCGA) was decomposed into its 7 × 7 entries by the two-factor LMDI, with the size factor as a separate term. P-values were taken from the normal approximation of the studentized statistics and BH-adjusted across edges within each entry and block. We did not apply the empirical-null recalibration here as MEGENA edges are preselected for strong bulk correlations and this violates the assumption of abundant null pairs needed for the recalibration.

#### Cell type networks

A within-cell type network for cell type *k* kept the edges whose (*k*, *k*) entry passed BH-adjusted *p* < 0.05 with ρ ≥ 0.01 (tumor networks) or ρ ≥ 0.05 (cell type signature analysis), with both genes detected in ≥ 5% of reference cells of *k*, using the total, co-regulation or abundance block; edge weights were the ρ of that block. Dominant-edge networks kept the edges whose largest total entry was (*k*, *k*) and carried at least half of a positive bulk correlation, with the same detection filter. As controls, the bulk network was restricted to edges with both genes detected in ≥ 5% of reference cells of the cell type.

#### DepMap

We used the CRISPR gene effect (Chronos; as of DepMap Public release 25Q3) (46) for the 75 cell lines of the skin lineage. For each network, node strength was the sum of the weights of the edges of each gene (0 for genes absent from the network), over the genes of the bulk network with DepMap scores. For each cell line, we computed the Spearman correlation between node strength and gene effect.

#### Perturbation signatures

Differentially expressed genes after shRNA knockdown in A375 cells from LINCS (47) were taken at fold change > 1.2 and FDR < 0.05, keeping signatures with ≥ 5 genes. For each knocked-down gene present in a network, we tested its 5-step neighborhood for enrichment of the up- and down-regulated genes by one-sided Fisher’s exact test (FET), with the union of the genes of the compared networks of the cohort as background and BH adjustment across signatures within each network, cohort and direction.

#### Cell type signatures

MSigDB C8 cell type signatures (v2025.1) (48) were restricted to the genes of the three bulk networks and grouped into five families by their names: T/NK (32 signatures), B/plasma (18), myeloid (46), stromal (57) and endothelial (50). The genes of each within-cell type network were tested against every signature by one-sided FET with BH adjustment. Specificity was the fraction of signatures enriched (FDR < 0.05) in the matched family minus the mean fraction in the other four families. As a size control, we drew 20 random gene sets of the same size as each CID network from the expressed genes of the cell type.

### Application to immune checkpoint blockade cohorts

#### Cohorts and response groups

We analyzed pre-treatment melanoma bulk RNA-seq from four ICB cohorts: Liu et al. (33) (anti-PD-1), Riaz et al. (34) (nivolumab, ipilimumab-naive and ipilimumab-progressed patients pooled), and Gide et al. (35) (anti-PD-1 alone, and anti-PD-1 + anti-CTLA-4). Liu was analyzed from its deposited raw counts. Riaz and both Gide cohorts were obtained from the CIDE compendium (https://cide.ccr.cancer.gov), which provides gene-level log2(TPM + 1) with clinical annotations. In Liu, responders (RE) had a complete or partial response by RECIST and non-responders (NR) had stable or progressive disease. Since the CIDE cohorts lack RECIST labels, patients with progression-free survival ≥ 182 days were labeled RE, patients who progressed before 182 days were labeled NR, and patients censored before 182 days were excluded. Each cohort was analyzed separately by response group (**Supplementary Table 10**).

#### Rebuilding counts from TPM

For the CIDE cohorts, we rebuilt expected counts from TPM, with *L_g_* the union of the exons of gene *g* in GENCODE v44 (49) and *D* = 3 × 10⁷ a nominal sequencing depth:

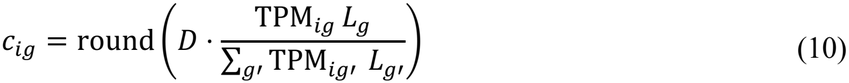

This inverts the length normalization up to the per-sample depth, which TMM normalization then removes. The rebuilt counts were processed exactly as raw counts. We assessed the reconstruction against the deposited raw counts of the Riaz cohort (GEO GSE91061) by per-gene correlation of TMM log2 CPM, agreement of gene-gene correlations, and re-running CID on the raw counts (**Supplementary Figure S7**; **Supplementary Table 11**).

#### Ligand-receptor pairs

We retrieved interactions from CellChatDB.human (50) and kept those annotated as secreted signaling, those with a cytokine ligand, and those whose ligand or receptor matches an immune checkpoint family, i.e. 1,350 interactions over 579 genes. Multi-subunit ligands and receptors were expanded into every ligand subunit × receptor subunit gene pair. The ligand is always gene *g* in sender cell type *k*, and the receptor is gene *h* in receiver cell type *l*. A sender → receiver call for an interaction requires every subunit gene pair to pass the significance and detection filters. Cross-cohort summaries use the 764 gene pairs testable in all four cohorts.

#### Per-cohort analysis

Each cohort and response group was deconvolved by InstaPrism against the same reference at cell-state resolution (24 states), with abundance closed at 10⁶ CPM per cell state and the size factor as a separate LMDI term. CID was run with cid_lr_workflow(). The co-regulation block, the mixed block and its two halves were recalibrated against the empirical null of each sender → receiver entry and response group; the abundance block and Pearson residuals used the theoretical null. Entries were called at BH-adjusted *p* < 0.05 within each gene pair, with both genes detected in ≥ 5% of reference cells of their cell states, and |ρ| ≥ 0.01. All settings were identical across cohorts.

#### Cross-cohort summary

Over the common entries, we measured concordance between every pair of cohorts as the Spearman correlation of entry effect sizes over entries called in either cohort, per block and response group, together with their sign agreement, and replication as the number of entries called in the same block and response group in at least two cohorts. The number expected by chance assumed that calls were placed independently in each cohort at its observed call rate (Poisson-binomial over the four per-cohort rates).

#### Mixed-block halves

For a cross-state entry, the mixed block is the sum of two covariances, which can be tested separately:

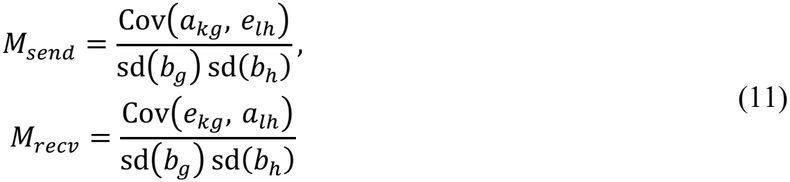

*M*_send_ corresponds to sender abundance with per-cell receptor expression in the receiver; *M*_recv_ corresponds to per-cell ligand expression in the sender with receiver abundance, i.e. a recruitment-like signal in the strict sense. Each half was tested with the statistic of Eq. (7) and recalibrated against the empirical null of its entry.

#### Combination across cohorts

For every entry tested in all four cohorts, the per-cohort recalibrated statistics were combined by Stouffer’s method (51, 52), *Z* = Σ*_c_ t_c_* / √4, with two-sided p-values BH-adjusted across the sender × receiver entries of each gene pair and ρ averaged over cohorts; the abundance block was combined on its theoretical statistics. An entry was called significant at FDR < 0.05 with |mean ρ| ≥ 0.01 and the same sign as *Z* in ≥ 3 of 4 cohorts.

#### Abundance × co-regulation quadrants

The cohort-combined entries were averaged per pathway × sender → receiver triplet over cross-cell type entries, and each triplet was placed in a quadrant by the signs of its mean co-regulation and abundance ρ. For each axis, *Z* was the mean of the entry Stouffer *Z* over the gene pairs of the triplet, which assumes fully dependent gene pairs and is therefore conservative. The two axes were combined by a chi-square test with 2 degrees of freedom and BH-adjusted within each response group, and a triplet was called at q < 0.05 with |*Z*| ≥ 1.96 on both axes (cid_quadrants()).

#### Direct test of response differences

A CID call in one response group only does not test the difference between groups. We therefore tested NR − RE differences directly by permuting the response labels of whole samples within each cohort. For a triplet with gene pairs P, the ρ of each gene pair was computed within each response group *G* of cohort *c* from the samplewise LMDI contributions, recomputed on the samples of that group, and averaged over the gene pairs. The test statistic for block *b* was the NR − RE difference of this mean, averaged over the *C* = 4 cohorts:

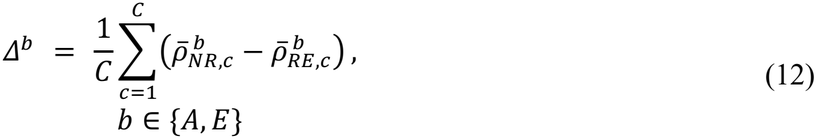

In each of 5,000 permutations, the response labels were shuffled among the samples of each cohort independently, keeping the group sizes, and Δ was recomputed, including the LMDI contributions and their within-group centering. The two-sided p-value was the fraction of permutations whose centered statistic was at least as extreme as the observed one, with one added to numerator and denominator. The pooled per-sample view, the further checks of the MHC-I → CD8 axis, the pathway-level tests and the cell type networks per pathway are described in **Supplementary Methods**.

### Spatial validation of the recruitment-like block

#### Slide-seqV2 data and reference

We used the Slide-seqV2 (53) spatial transcriptomes of melanoma metastases from Biermann et al. (29): 16 sections from 11 patients (11 sections of brain metastases and 5 of extracranial metastases). To match the nuclear and spatial readouts, we built the InstaPrism reference from the single-nucleus RNA-seq of the same study only (24 cell states, 108,456 nuclei) (**Supplementary Section 3**).

#### Tiles as pseudobulk samples

Each section was cut into square 200 µm tiles on a fixed grid, the bead counts of each tile were summed, and tiles with ≥ 20,000 UMI and ≥ 50 beads were kept as pseudobulk samples. The tile size was chosen on the three deepest sections by comparing 100–500 µm tiles for the number of tiles and the number of LR genes detected in at least half of them. Two sections had too few beads to tile and two were nearly pure tumor, leaving 12 sections with 116–194 tiles each.

#### Deconvolution and CID across tiles

Tile counts were scaled to CPM and deconvolved by InstaPrism at cell-state resolution, and the cell type-resolved expression was obtained by allocating each tile’s CPM over states by Eq. (9), with abundance closed at 10⁶ CPM per state. Within each section, CID was run across tiles on the LR interactions defined above, restricted to genes detected in ≥ 50% of tiles (285–638 genes per section) and to cell states that made up ≥ 1% of the tile mRNA in ≥ 10% of tiles (3–7 states), with the size term separate and the empirical-null recalibration per sender → receiver entry. A cross-state entry was called in the receiver half of the mixed block (*M*_recv_; Eq. (11)) at BH-adjusted *p* < 0.05 and |ρ| ≥ 0.01, with ≥ 5% of reference nuclei expressing the ligand in the sender and the receptor in the receiver. Unlike the ICB analysis, a call here is a single gene pair.

#### Marker-defined bead classes

As ground truth independent of the deconvolution reference, each bead was assigned to one of six classes by the summed raw counts of canonical marker genes fixed before the analysis: tumor (MLANA, PMEL, TYR, DCT, TYRP1; ≥ 2 counts), myeloid (C1QA, C1QB, C1QC, CD163, CD14, LYZ, TYROBP, FCER1G, P2RY12, CX3CR1), stromal (COL1A1, COL1A2, COL3A1, DCN, LUM, RGS5), endothelial (PECAM1, VWF, CLDN5, CDH5), T/NK (CD3E, CD3D, CD2, CD8A, NKG7, GZMB) and B/plasma (JCHAIN, MZB1, CD79A), each with ≥ 1 count. A bead was assigned only when exactly one class was present. Across the 16 sections (460,206 beads), 53.0% of beads were assigned (**Supplementary Table 12a**). Reference states were mapped to these classes.

#### Ligand-dependent receiver enrichment

For each section, radius *r* ∈ {25, 50, 100, 200} µm, sender class *k*, receiver class *l* and ligand *g* tested by tile CID, we took the sender beads with ≥ 3 neighbors within *r* (≥ 100 such beads required) and computed for each sender bead *b* the fraction *f_b_* of its neighbors that belong to class *l*. This extends the neighborhood enrichment tests of Giotto and Squidpy (54, 55) by conditioning on ligand detection in the sender bead, an idea related to MISTy (56). To compare sender beads with and without the ligand at the same sequencing depth, we fitted

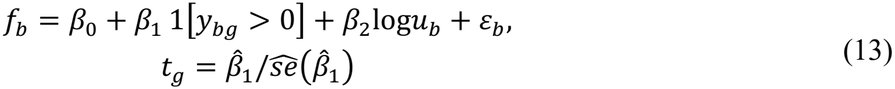

where *y_bg_* is the count of ligand *g* on bead *b* and *u_b_* its total UMI. Ligands detected on fewer than 10 sender beads, or absent from fewer than 10, were skipped. As in Eq. (8), *t* was recalibrated by the median and interquartile range across all tested ligands of the same section, radius, sender and receiver class (≥ 20 ligands), giving *z_g_*.

#### Comparison of tile calls with bead enrichment

The tile CID entries were mapped to class pairs and collapsed into axes of ligand × sender class × receiver class. An axis was called if any of its entries was called in *M*_recv_, abundance-only if any entry was called in the abundance block and none in *M*_recv_. Each axis took the sign of the *M*_recv_ ρ of its strongest entry, and the bead statistic was signed accordingly, so that a positive value means agreement in direction. Called and abundance-only axes were each ranked against uncalled axes by AUROC at each radius. Significance was assessed by permuting the called labels among axes within each sender × receiver class pair (300 permutations). Summaries across sections used the sections with ≥ 3 called axes.

## Results

### CID splits bulk covariance by cell type and by source

CID takes the output of single-cell-guided deconvolution as its input, i.e. the cell type-resolved expression (Z) and abundance (w) of each sample, such that the count-scale bulk is a sum of abundance × per-cell expression terms (**Figure 1b**). In the first step, the logarithmic mean Divisia index (LMDI) (26–28) splits each sample’s centered log2 bulk value exactly into cell type contributions. This yields decomposition of the bulk covariance of genes *g* and h into a K × K matrix of cell type × cell type covariances (K = number of cell types in tissue), with within-cell type covariances on the diagonal and cross-cell type covariances off the diagonal (**Figure 1c**). In the second step, a two-factor LMDI splits each entry into three blocks (**Figure 1d**; equation (1); see **Methods**):

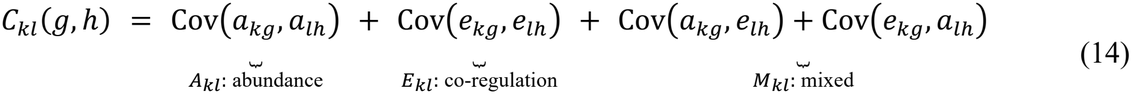

**Figure 1.**
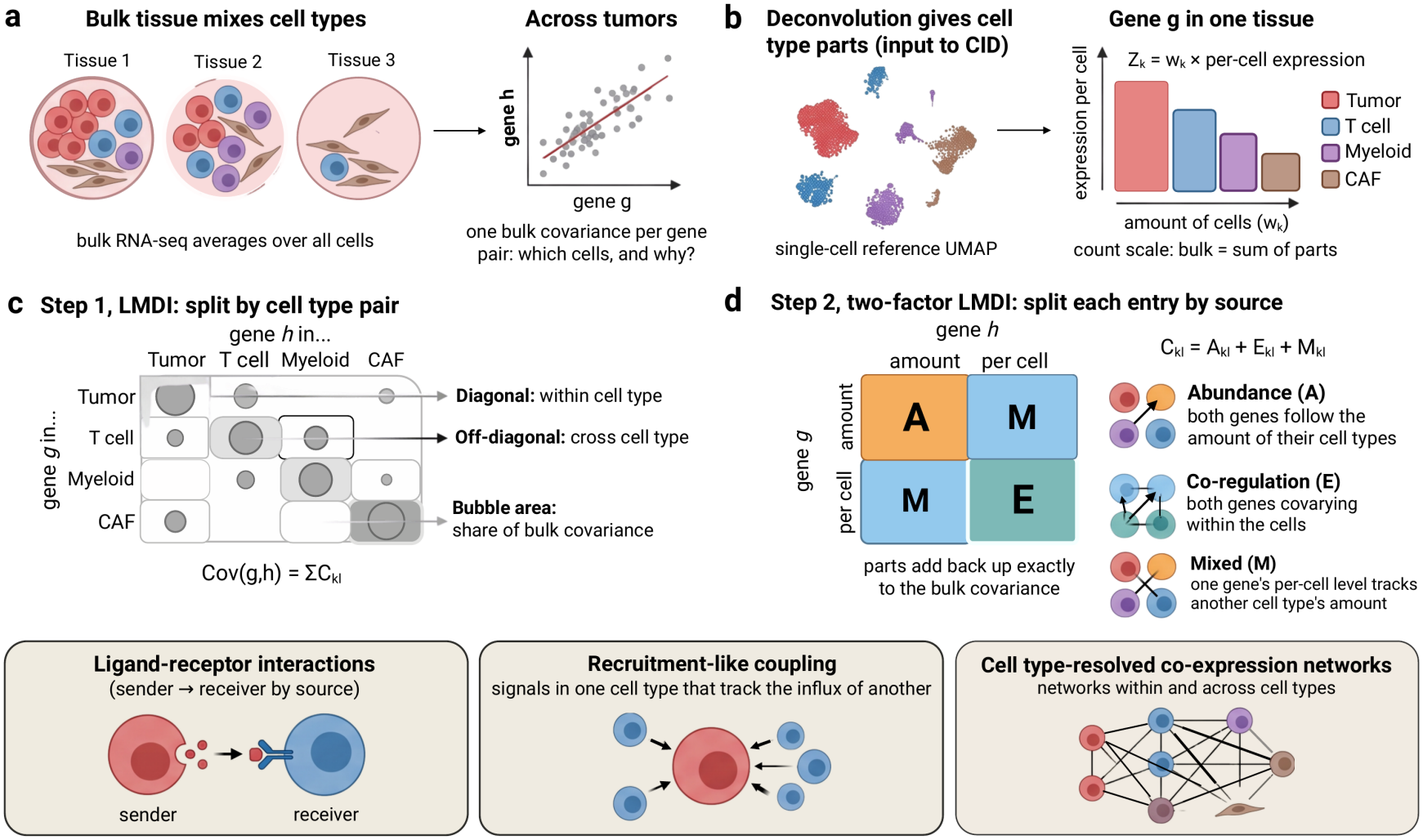
Cell type interaction decomposition (CID) framework. **(a) Cell mixture in bulk tissues**: Cell type contributions to bulk gene-gene covariance are shadowed. **(b) Single-cell-guided deconvolution** gives the cell type-specific expression of each gene in each sample (*Z_k_* = *w_k_* × per-cell expression, where *w_k_* is the amount of cells of type k), which add up to the bulk on the count scale. **(c) Step 1**. **Covariance split by cell type pairs**: Logarithmic mean divisia index (LMDI) splits the bulk covariance of two genes exactly into a cell type × cell type matrix (Cov(g, h) = Σ *C_kl_*), with within-cell type entries on the diagonal and cross-cell type entries off the diagonal; bubble area, share of the bulk covariance. **(d) Step 2. a two-factor LMDI splits:** each entry (*C_kl_* = *A_kl_* + *E_kl_* + *M_kl_*) gets split by source into abundance (A; both genes follow the amount of their cell types), co-regulation (E; both genes co-vary within the cells) and mixed (M; the per-cell expression of one gene tracks the amount of another cell type, i.e. recruitment-like) blocks, add up exactly to the bulk covariance. The bottom panel shows CID applications: ligand-receptor interactions, recruitment-like coupling and cell type-resolved co-expression networks.

The abundance block (A) captures two genes that vary through the amount of their cell types (e.g. two T-cell genes co-varying with infiltration). The co-regulation block (E) captures the per-cell expression of both genes varying together (e.g. genes co-regulated within myeloid cells). The mixed block (M) captures the per-cell expression of one gene varying with the abundance of another cell type (e.g. a tumor ligand rising with T-cell influx, i.e. recruitment-like). Each entry from A, E and M blocks is tested by a studentized covariance statistic (39) with Benjamini-Hochberg (BH) adjustment (40) across the K² entries of a gene pair, and its effect size (ρ) is on the scale of the bulk correlation. CID operates on the CPM scale, with each cell type profile closed at 10⁶ so that the library-size normalization factor stays in the abundance term.

### CID correctly assigns designated signals to their matched blocks

To test whether CID separates the sources of covariance, we simulated bulk RNA-seq from known cell type proportions using a Poisson count model (n = 120 samples, four cell types, 3,000 background genes; see **Methods**), which captures the technical sampling noise of RNA-seq read counts (57, 58). We planted three gene pairs: A1–A2, co-varying only through T-cell abundance; B1–B2, co-regulated within myeloid cells by a latent factor that is independent of abundance; and L–R, where a tumor ligand rises with T-cell influx. As an independent, abundance-free check, we also decomposed the Pearson residuals of a composition-only model (P) to assess gene co-regulation detection.

CID identified the planted pairs as significant pairs in the intended blocks (**Figure 2a**; **Supplementary Table 13**). A1–A2 was called only in the abundance block at Tcell × Tcell (ρ = 0.98). B1–B2 was called in the co-regulation block at Myeloid × Myeloid (ρ = 0.36) and confirmed by Pearson residuals (ρ = 0.96); it was also called in the abundance block, since both genes are myeloid-specific and follow myeloid content. L–R was called in the mixed block at Tumor → Tcell (ρ = 0.86) and, as designed, was not called by Pearson residuals, which remove all abundance-coupled covariances.

**Figure 2.**
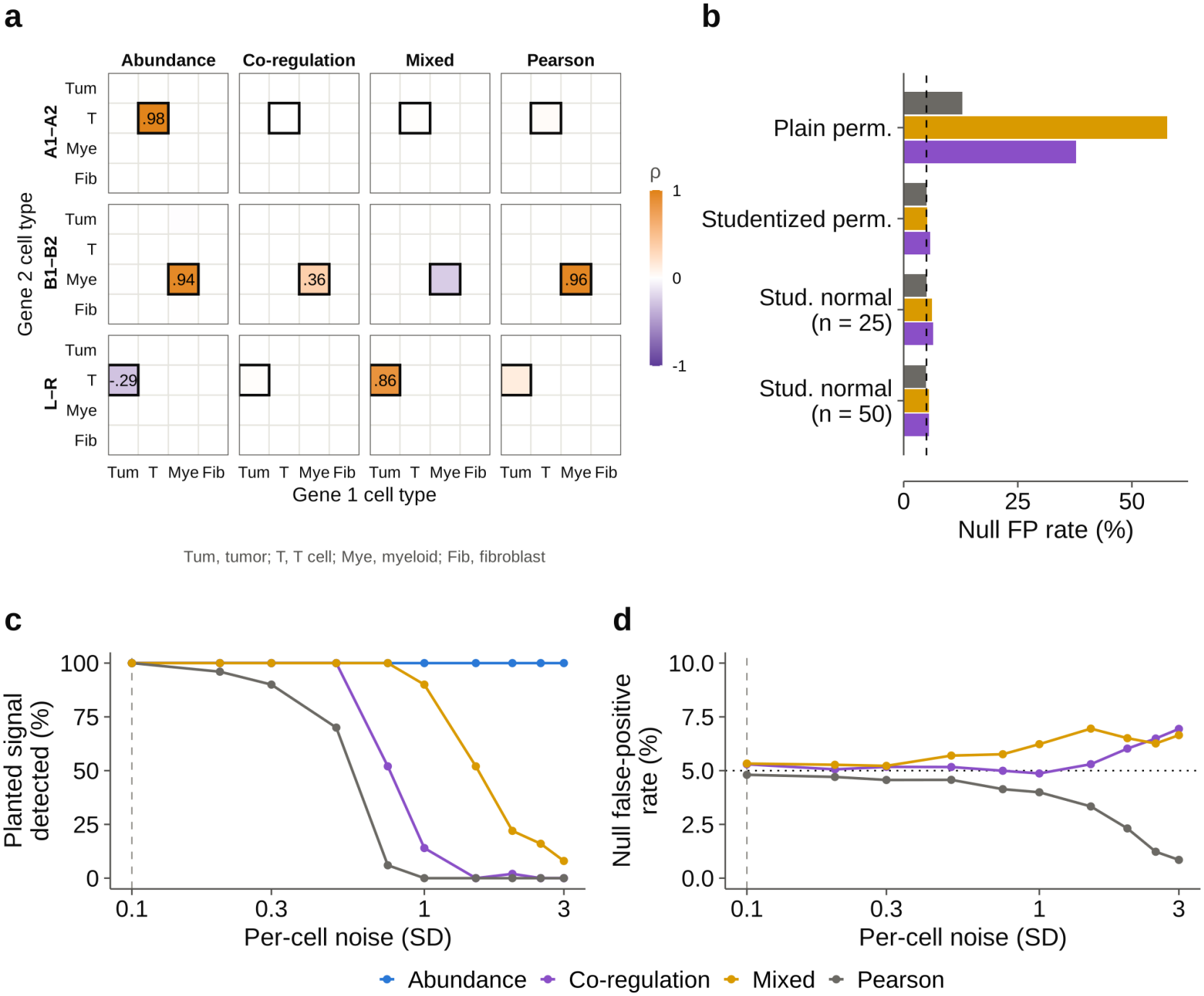
Validation of CID on simulated bulk RNA-seq. (a) CID blocks for three simulated gene pairs (n = 120); boxed cell = designed entry; values shown for BH-adjusted p < 0.05 and |ρ| ≥ 0.01. Tumor (Tum), T cell (T), myeloid (Mye) and fibroblast (Fib) were simulated. (b) **Null false-positive rates of the plain and studentized permutation tests** (n = 120, 150 pairs) and of the studentized normal approximation (n = 25 and 50, 250 pairs); dashed line = 5%. **(c, d) Detection of each planted signal in its designed block (c) and null false-positive rate (d)** as per-cell expression noise increases (50 datasets per level); dashed vertical line = default (SD 0.1).

Next, we measured the false-positive rate on random background gene pairs that share no factor (**Figure 2b**). A plain permutation test called 38% and 58% of null entries in the co-regulation and mixed blocks, respectively. Since under the null the contributions of two genes are uncorrelated but not independent, both were scaled by the same composition. The studentized covariance statistic (39) corrected this, and its normal-approximation p-values stayed close to the nominal level at sample sizes of 50 (4.9–5.6%) and 25 (5.0–6.4%). Further, increase in per-cell expression noise weakened the signals, but did not mismatch the ground-truth blocks (calls in the wrong block, 0–3%; **Figure 2c, d**), whereas the spread of the cell type profiles had almost no effect (**Supplementary Figure S2**; **Supplementary Section 1.1**).

### CID recovers within- and cross-cell type interactions in simulated tissues

We further evaluated CID in multicellular tissues with a known ground truth by simulating spatially resolved single-cell data with scMultiSim (**Supplementary Figure S3a**) (42). For each bulk sample, a tissue of 400 cells across four cell types (Tumor, Fibroblast (Fibro), T-cell, Myeloid) was generated and summed into a pseudobulk profile with Poisson noise, in 5 cohorts of 80 tissues (**Figure 3a, b**; **Supplementary Table 14**). All tissues shared a gene regulatory network (GRN) and two ligand-receptor (LR) pairs acting between neighboring cells (Tumor → T-cell and Fibroblast → Myeloid). We designated a master regulator, TF80, that co-regulates 15 targets within myeloid cells, a recruitment factor that raises a ligand per myeloid cell together with T-cell abundance, and a pair of abundance-only T-cell markers. We applied CID to the ground-truth cell type proportions and to InstaPrism deconvolution (4, 38) against a separately simulated single-cell reference, or to the bulk allocated by MuSiC cell fractions against the same reference (see **Methods**), and applied the same tests to the true per-cell profiles as an upper bound (i.e. oracle).

**Figure 3.**
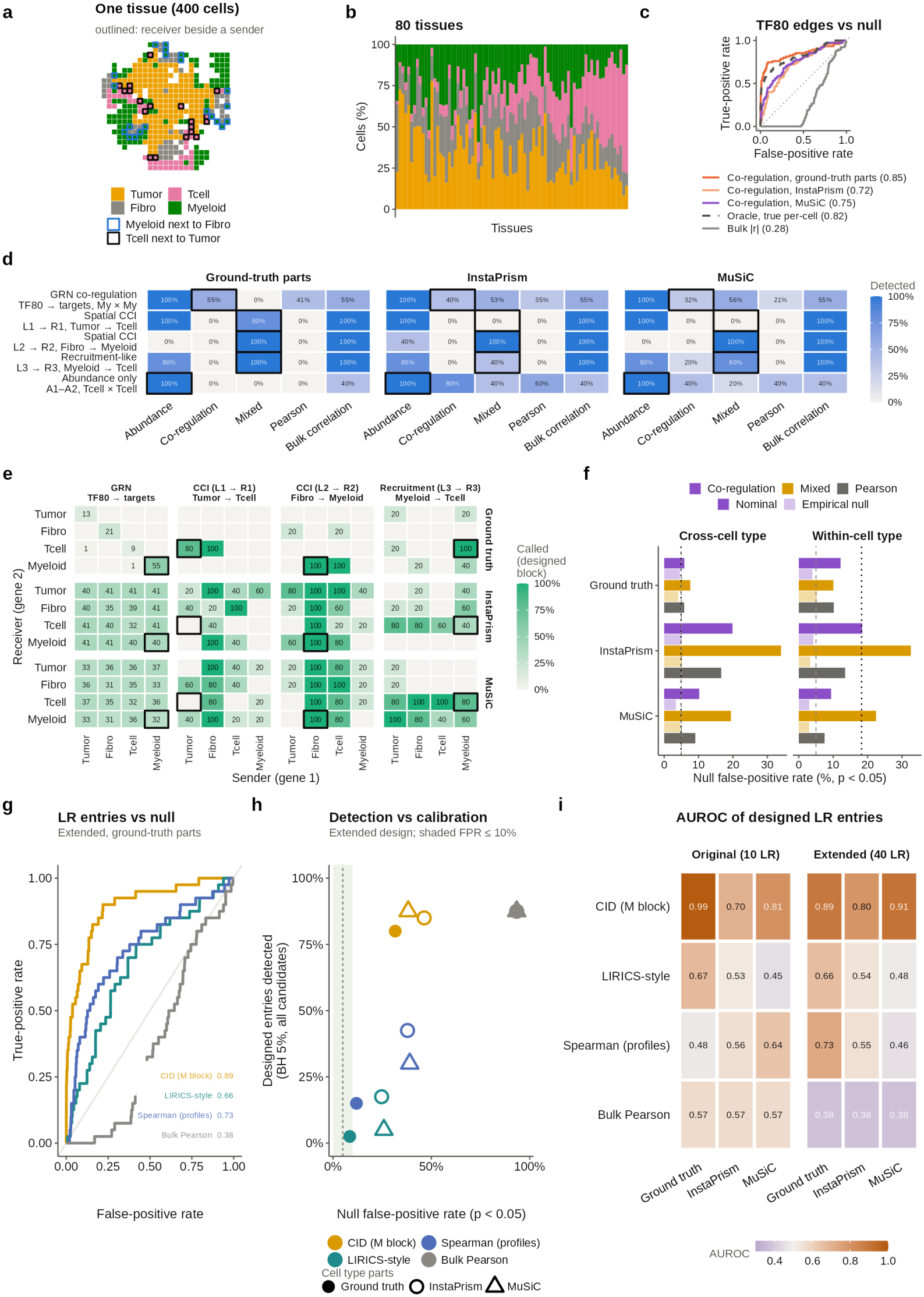
Validation of CID on scMultiSim simulated tissues with ground-truth cell types and ligand-receptor interactions. Comparisons on the ligand-receptor calls were made against other benchmark methods. 5 cohorts × 80 tissues per design. **(a) Example of a simulated tissue**: outlined cells are receivers with at least one sender among their four grid neighbors. **(b) Cell type composition of the 80 tissues** of cohort 1. **(c) ROC curves for the 15 TF80 → target edges against 200 null pairs at Myeloid × Myeloid, pooled over cohorts:** AUROC (mean over cohorts) are shown in parentheses. **(d) Detection at the designed entry by block** (BH-adjusted p < 0.05; GRN: 15 edges × 5 cohorts; other rows: 5 cohorts); boxed = designed block; ground-truth proportions, InstaPrism and the bulk allocated by MuSiC cell fractions (MuSiC). **(e) Proportions of cohorts or edges called in the designed block at each sender → receiver entry** (ground-truth proportions, InstaPrism and MuSiC in rows); boxed = designed entry. (f) **Null false-positive rates (p < 0.05) by cell type-specific expression**: Nominal (solid) and empirical-null (pale) p-values for the co-regulation and mixed blocks are shown; dashed line = 5%, dotted line = oracle. **(g) ROC curves of 40 designed LR entries against 16,000 null entries** with AUROC. **(h) Designed entries detected at BH-adjusted p < 0.05 over all candidates against the null false-positive rate** (p < 0.05) by the extended simulation design; filled = ground-truth proportions, open = InstaPrism, triangle = MuSiC; shaded = false-positive rate ≤ 10%, dashed line = 5%. **(i) AUROC of designated LR entries by design and cell type-specific expression.** In g–i, CID (mixed block) in orange, LIRICS-style median-activity call in teal, Spearman correlation of deconvolved profiles in blue and bulk Pearson correlation in grey.

With the ground-truth cell type proportions, each mechanism was recovered in its designed block (**Figure 3d**). The E block detected 55% of TF80 → target edges at Myeloid × Myeloid, matching the oracle (53%), and ranked them above 200 unconnected null pairs with an area under the ROC curve (AUROC) of 0.85, compared with 0.82 for the oracle and 0.28 for the bulk correlation (**Figure 3c**). Notably, the bulk correlation ranked true edges below null pairs, since shifts in cell type composition move every gene together. The M block detected the Tumor → T-cell interaction in 4 of 5 cohorts, and the Fibroblast → Myeloid interaction and the recruitment in all 5, and no planted signal was called in a block it was designed to avoid.

Nonetheless, CID also made calls outside the designed block and the designed entry. With ground-truth proportions, calls outside the designed block were confined to the abundance block (100%, 100% and 80% for GRN edges, the Tumor → Tcell interaction and the recruitment; **Figure 3d**), reflecting the co-abundance of cell type-specific planted genes rather than mismatch. In contrast, we observed the errors from inferred cell type abundances affected the mismatches of the planted signals. With the inferred cell type-specific expression from InstaPrism and MuSiC, these errors leaked the signals amongst the abundance-free blocks (e.g. the abundance-only pair in the E block in 80% and 40% of cohorts, and GRN edges in the M block in 53% and 56%, respectively). Within the designed block (**Figure 3e**), with ground-truth proportions, GRN edges were also called at the within-cell type entries of other cell types (9–21% vs 55% at Myeloid × Myeloid), close to the within-cell type null rate (10–12%; oracle 18%), whereas LR pairs were called at a second sender into the same receiver in all cohorts and at other entries in 20–40% (1–2 of 5), above the cross-cell type null rate (5.8–7.6%). With the inferred cell type-specific expression, the designed entry was no longer distinguished: GRN edges were called at all 16 entries at similar rates (31–41%), and the Tumor → Tcell signal of L1 → R1 moved to the Fibro sender (Fibro → Tumor and Fibro → Myeloid in all cohorts with both InstaPrism and MuSiC). Hence, an M call nominates the receiver and the type of mechanism, but its sender, and occasionally its receiver, warrants orthogonal confirmation such as spatial co-localization.

We then asked whether the studentized test called the null pairs at the nominal 5% rate. This depended on how abundance was scaled and on the accuracy of deconvolution (**Figure 3f**). With ground-truth proportions and CPM-closed abundance, null false-positive rates range 5.8–7.6% across cell types (oracle 4.9%) and 10–12% within cell types, where the oracle itself showed that unconnected genes co-vary (18%). Instead, rescaling the abundances to sum to one inflated these rates two- to five-fold (**Supplementary Figure S4c**; **Supplementary Section 1.2**). With InstaPrism, the rates rose to 13–34%, GRN edges leaked into the mixed block and the AUROC for GRN edges fell to 0.72, since deconvolution errors depend on composition and enter the per-cell contributions as abundance-coupled signal. Specifically, the per-cell expression contribution *e_ikg_* of each gene and cell type scales with ln(*x_ikg_* / *x*\**_kg_*) (Eq. (6)), and for the bulk allocated by cell fractions, the per-cell expression *x̂_ikg_* = *y_ig_ φ_kg_* / Σ*_l_ ŵ_il_ φ_lg_* (Eq. (9)) varies with the abundance of every cell type. This variation is then counted in the co-regulation block, Cov(*e_kg_*, *e_lh_*), and in the mixed block, Cov(*a_kg_*, *e_lh_*) + Cov(*e_kg_*, *a_lh_*) (Eq. (14)). With MuSiC to estimate the cell fractions almost exactly (r = 0.990–0.998), the rates were lower (7.5–22.5%), yet GRN edges still leaked into the mixed block (56%), the Tumor → T cell interaction was also lost and the AUROC for GRN edges was 0.75 (**Figure 3c, d, f**).

To correct this inflation, we estimated an empirical null from the tested gene pairs themselves (Eq. (8); see **Methods**). Since every gene pair tested at a sender → receiver entry inherits the same deconvolution error, the null statistics of that entry are shifted and over-dispersed together, whereas the few interacting pairs fall in the tails. Hence, for each entry and block, we took the median of the studentized statistics as the null center (μ₀) and their interquartile range, scaled to a standard deviation, as the null spread (σ₀, floored at 1), and re-standardized every statistic before BH adjustment. With the ground-truth proportions, the empirical null was close to the theoretical one (median σ₀ = 1.08 and 1.12 in the E and M blocks), whereas it was over-dispersed with InstaPrism (1.54 and 1.92) and MuSiC (1.32 and 1.50; **Supplementary Table 14f**). Recalibration restored the null false-positive rates to 3.0–5.3% in the E and M blocks for every input, from up to 34% with InstaPrism and 22% with MuSiC (**Figure 3f**; **Supplementary Table 14f**), and reduced the leakage between blocks: GRN edges were called in the M block in 13% and 33% of cases with InstaPrism and MuSiC (from 53% and 56%), and the abundance-only pair in the E block in 60% and 20% of cohorts (from 80% and 40%; **Supplementary Table 14g**). However, calibration cost power: the designed GRN edges were detected in 8% and 15% of cases with InstaPrism and MuSiC (from 40% and 32%; 23% from 55% with the ground-truth proportions), and the recruitment was no longer detected with either deconvolution (**Supplementary Table 14g**).

### CID outperforms a median-activity ligand-receptor call

The M block offers a natural reading of LR interactions underlying cell recruitment events: per-cell ligand expression in a sender that correlates to the abundance of a receiver. We compared it with LIRICS (5), which calls an interaction active in a sample when the ligand and the receptor exceed their median expression in the deconvolved profiles of the sender and the receiver. Since the LIRICS code was not accessible to us, we re-implemented its activity rule and tested the association of ligand-high senders with receptor-high receivers across samples (i.e. LIRICS-style; see **Methods**), with the Spearman correlation of the deconvolved profiles and the bulk Pearson correlation as baselines (**Supplementary Figure S3b**). To increase the number of ground-truth interactions, we simulated an extended design with eight LR pairs on eight directed cell type pairs, which yielded 40 designed sender → receiver entries over 5 cohorts, each ranked against 16 entries × 200 null gene pairs per cohort (**Supplementary Table 15**).

With ground-truth proportions, the M block ranked the designed entries above the null entries with an AUROC of 0.89, compared with 0.66 for the LIRICS-style call, 0.73 for the Spearman correlation and 0.38 for the bulk correlation (**Figure 3g, i**). At BH-adjusted p < 0.05 over all candidate entries, the M block detected 32 of 40 designed entries, whereas the LIRICS-style call detected 1 of 40 and the Spearman correlation 6 of 40 (**Figure 3h**; **Supplementary Figure S4a**). The bulk correlation detected 35 of 40 entries, but at the expense of flagging 93% of null entries without the distinction of sender/receiver. We note that the mixed block itself was liberal in this design (null false-positive rate 32%; **Figure 3h**), since a few dominant LR genes shifted the CPM-closed abundance (**Supplementary Figure S4b**; **Supplementary Section 1.2**). With InstaPrism-inferred cell type-specific expression, no method controlled false positives (25–46%), yet CID retained the best ranking (AUROC = 0.80, compared with 0.54 and 0.55; **Figure 3h, i**). With MuSiC deconvolution, false positives were similarly inflated (26–39%), and CID again ranked the designed entries highest (AUROC = 0.91; 35 of 40 detected), whereas the LIRICS-style call and the Spearman correlation fell to 0.48 and 0.46. Among the deconvolutions we tested, MuSiC paired best with CID: it estimated the cell fractions most accurately (r = 0.990– 0.998), lowered the null false-positive rates relative to InstaPrism (7.5–22.5%, compared with 13–34%) and ranked the designed LR entries highest (AUROC = 0.91, compared with 0.80). A benchmark of four deconvolution methods on real-gene pseudobulk supported this choice: MuSiC estimated the cell fractions most accurately (mean r = 0.99, compared with 0.96 for InstaPrism, 0.93 for CIBERSORT and 0.83 for xCell), whereas CID failed when an enrichment score (xCell) replaced the fractions (**Supplementary Figure S5**; **Supplementary Section 1.3**). Even with MuSiC, calls recalibrated against the empirical null were conservative, and no recruitment-like entry passed BH correction over all candidates at the sample sizes of clinical cohorts (**Supplementary Figure S6**; **Supplementary Section 1.4**).

### CID resolves cell types in co-expression networks of primary melanoma

Gene co-expression networks from bulk tumor data facilitate the search for *de novo* pathways and regulators (11, 15, 24), yet the lack of cell type resolution hinders understanding the tumor microenvironment (TME). To this end, we applied CID to the MEGENA co-expression networks of three primary melanoma cohorts to evaluate how CID can rescue the cell type signals buried in the bulk data correlations: TCGA SKCM (n = 103) (30), Kunz et al. (31) (n = 56) and Badal et al. (32) (n = 51) (see **Methods**) (11). Each cohort was deconvolved by InstaPrism against the Biermann et al. (29) reference into 7 major cell types, and every network edge was decomposed into its 7 × 7 entries. Most edges were dominated by a within-cell type entry (87.4–91.6%): tumor-tumor entries for 53.4–71.2% of edges, and within-cell type entries of non-tumor cells for a further 20.4–36.7%.

We reasoned that if CID recovers the tumor-intrinsic subnetwork, gene connectivity in it should better reflect essentiality to melanoma cells. We compared the bulk networks, tumor-specific networks built from the deconvolved tumor expressions, and CID tumor networks (see **Methods**; **Supplementary Section 2**). Node strength correlated with CRISPR gene effect (Chronos) (46) across 75 skin cancer cell lines of the Cancer Dependency Map (DepMap) (59) more strongly in the CID tumor networks (median ρ = −0.26 to −0.28 across cohorts) than in the bulk networks (−0.12 to −0.16) or the tumor-specific networks (−0.15 to −0.18; paired Wilcoxon p = 5.39E-14 for every comparison; **Figure 4a**). Notably, the abundance block alone performed as well as the total (median ρ = −0.27 to −0.28), indicating that the gain comes from resolving which edges are carried by tumor cells, and not from separating co-regulation from abundance. Further, the 5-step network neighborhoods of knocked-down genes in the CID tumor networks were enriched for more A375 shRNA signatures from LINCS (47) than those in the bulk and tumor-specific networks in all three cohorts (12.5%, 11.3% and 3.2% of down-regulated signatures in TCGA, Kunz and Badal, compared with 7.3%, 7.0% and 0.0% for bulk; FET FDR < 0.05; **Figure 4b**).

**Figure 4.**
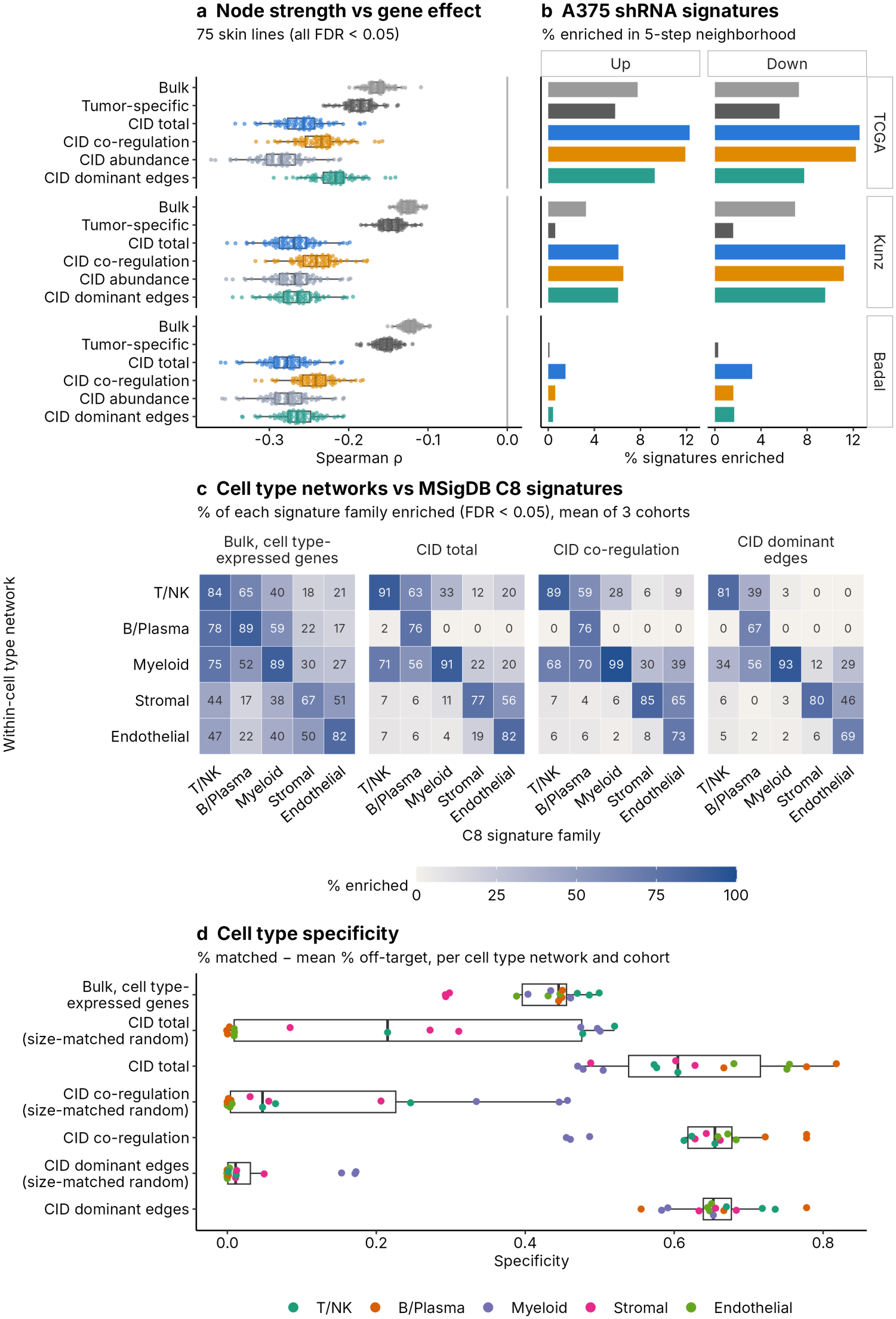
CID resolves cell types in co-expression networks of primary melanoma. (a) Spearman correlation between node strength and DepMap CRISPR gene effect (Chronos) per skin cancer cell line (n = 75) for the bulk network, the network built from tumor-specific expression and the CID tumor networks from the total, co-regulation and abundance blocks and from tumor-dominant edges; one panel per cohort. **(b) Percentage of A375 shRNA signatures (LINCS) enriched in the 5-step neighborhood of the knocked-down gene** (FET FDR < 0.05), for up- and down-regulated signature genes. **(c) Percentage of MSigDB C8 signatures of each cell type family enriched** (FET FDR < 0.05) in the genes of each within-cell type network, mean of the three cohorts, for the bulk network restricted to genes expressed in the cell type and for CID total, co-regulation and dominant-edge networks. **(d) Cell type enrichment specificity** (percentage enriched in the matched family minus the mean percentage in the other families) per cell type network and cohort, with size-matched random gene sets drawn from the expressed genes (20 draws) as controls.

Beyond tumors, we built a within-cell type network for each cell type from its significant entries, and tested its genes against MSigDB C8 cell type signatures grouped into five families (**Figure 4c, d**; **Supplementary Table 16**). CID networks were more specific to their cell types than bulk networks restricted to the genes expressed in each cell type (mean specificity 0.62–0.66 vs 0.42), with similar on-target enrichment (84% vs 82%) and half the off-target enrichment (21% vs 41%). For instance, the bulk network restricted to B/plasma-expressed genes was enriched for 78% of T/NK and 59% of myeloid signatures, whereas the CID B/plasma co-regulation network was enriched for neither and retained 76% of B/plasma signatures. Size-matched random gene sets reached a specificity of only 0.04–0.23. Overall, CID dissects bulk co-expression networks into cell type-resolved subnetworks that prioritize tumor dependencies and perturbation responses, and are specific to their cell types across the TME.

### Recruitment-like calls are supported by spatial co-localization

The M block provides the bridge between per-cell gene expression with cell type abundance, thus offers a readout of recruitment-like events at the tissue level to reflect changes in spatial organizations with gene expressions. To test, we turned to the Slide-seqV2 spatial transcriptomes of melanoma metastases from Biermann et al. (29). Each section was cut into 200 µm tiles, and each tile was treated as a pseudobulk sample, so that CID ran across the tiles of a section against a single-cell reference built from the snRNA-seq of the same study to locate cell types and their positions (see **Methods**). Twelve sections with 116–194 tiles each were analyzed (**Supplementary Table 12**; **Supplementary Section 3**). As ground truth independent of CID, we classified single beads by canonical marker genes and asked, for each ligand and sender → receiver class pair, whether receiver beads were enriched around ligand-expressing sender beads at radii of 25–200 µm (54–56). Called axes were then ranked against uncalled axes by AUROC.

Tile CID gave 143 cross-cell type calls in the receiver half of the M block (*M*_recv_; FDR < 0.05, |ρ| ≥ 0.01), concentrated in the brain metastases richest in non-tumor cells (**Figure 5b, c**). In the three sections with the most calls, called axes ranked above uncalled axes at the bead level (AUROC = 0.59–0.78; permutation p ≤ 0.027 at 100 µm; **Figure 5b, d, e**). Notably, axes called only in the abundance block did not (AUROC = 0.41–0.56), indicating that the bead-level enrichment is specific to the M block and is not explained by co-abundant cell types. Further, calls from one section replicated on the beads of a second section from the same patient (AUROC = 0.66–0.69, p ≤ 0.04). The supported axes included positive coupling of macrophage SPP1 with cancer-associated fibroblasts (CAFs) and endothelial cells (**Figure 5f, g**), and negative coupling of macrophage SPP1 with tumor cells through CD44 (**Supplementary Table 12**). Interestingly, the enrichment stayed consistent with distance up to 200 µm (**Figure 5d**), suggesting that *M*_recv_ captures regional co-localization at the resolution of the tiles it was called from, and not contact-range signaling. However, in tumor-dominated sections with little signals from other cell types, few axes were evaluable and the results were inconsistent (median AUROC = 0.54–0.64 across the 7 sections with ≥ 3 evaluable axes). In summary, the M block captures recruitment-like events supported by single-bead co-localization with diverse cell types, and effectively discriminates abundance-only calls.

**Figure 5.**
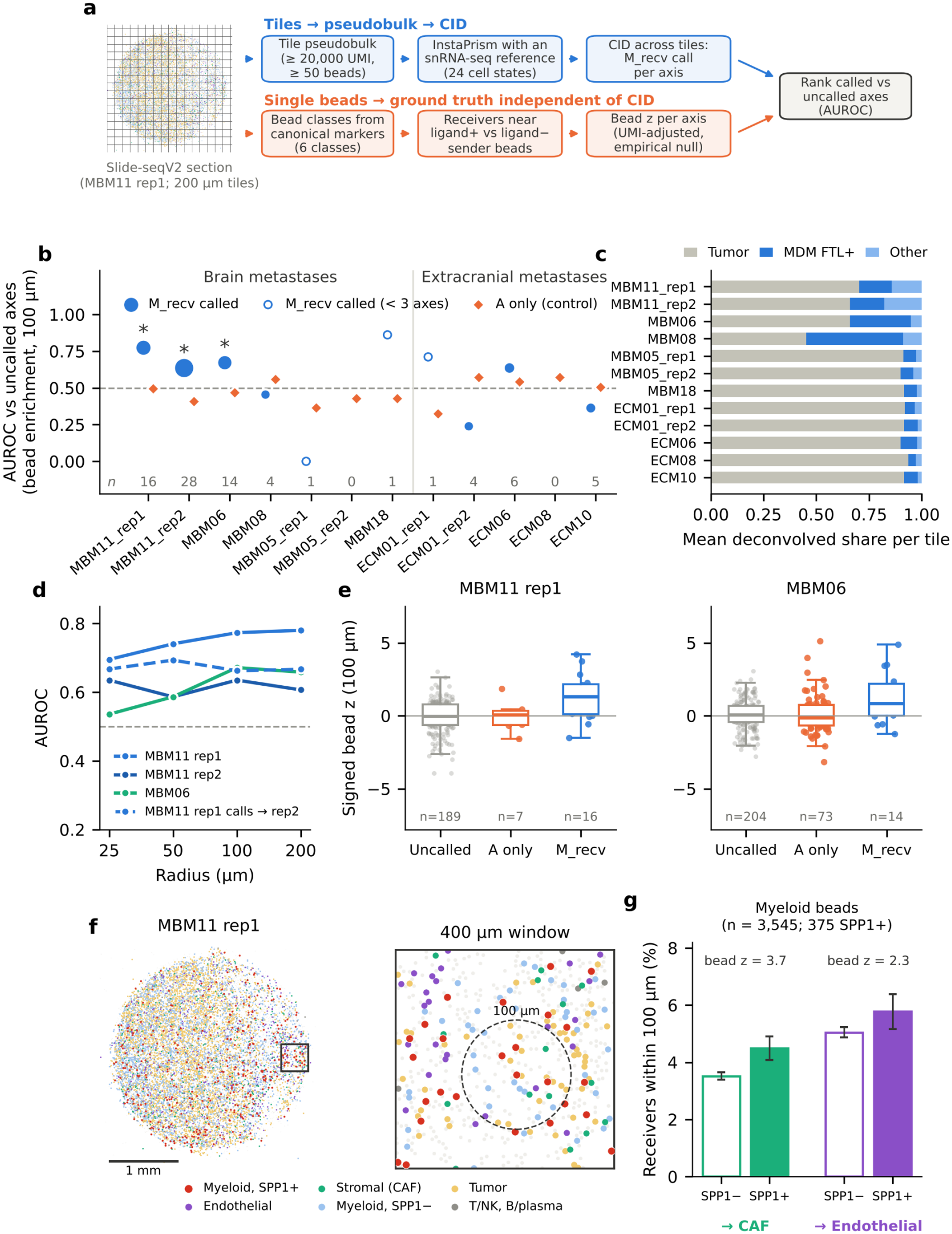
Spatial validation of the recruitment-like block in Slide-seqV2 melanoma metastases. **(a) Study workflow**: CID was run across 200 µm tiles (pseudobulk) within each of 12 sections of Biermann et al. (29), and cross-cell type *M*_recv_ calls (FDR < 0.05, |ρ| ≥ 0.01) were compared with ligand-dependent receiver enrichment around marker-defined sender beads, signed by the direction of the call. **(b) AUROC of called ligand × sender class × receiver class axes** against uncalled at 100 µm (blue; filled, ≥ 3 evaluable axes; open, < 3; size, number of axes) and of abundance-only calls (orange diamonds); n = evaluable called axes; * permutation p < 0.05; dashed line = 0.5. **(c) Mean deconvolved proportions of tumor cells, FTL+ MDM and other states per tile. (d) AUROC by radius for the three sections with the most calls**, and MBM11 rep1 calls evaluated on the beads of MBM11 rep2 (dashed). **(e) Signed bead z at 100 µm for uncalled, abundance-only and *M*_recv_-called axes in MBM11 rep1 and MBM06** (see **Supplementary Table 12**). (f) Beads of MBM11 rep1 coloured by marker-defined class, with myeloid beads split by SPP1 detection (left; scale bar, 1 mm), and a 400 µm window of the boxed region (right); the dashed circle marks the 100 µm radius around one SPP1+ myeloid bead. (g) Mean percentage of CAF and endothelial beads among the beads within 100 µm of SPP1− and SPP1+ myeloid beads in MBM11 rep1 (n = 3,545 myeloid beads, 375 SPP1+); error bars, 95% confidence interval; bead z, the bead-level enrichment statistic of the corresponding axis.

### Cell type co-abundance dominates ligand-receptor co-expression in ICB cohorts

Next, we applied CID to pre-treatment bulk RNA-seq of melanoma from four ICB cohorts: Liu et al. (33) (anti-PD-1), Riaz et al. (34) (nivolumab) and Gide et al. (35) (anti-PD-1 alone, and anti-PD-1 + anti-CTLA-4), with 133 non-responders (NR) and 109 responders (RE) in total (**Supplementary Table 17**; see **Methods**). In each cohort and response group, we deconvolved bulk expression against the same Biermann *et al.* melanoma reference (24 cell states) and tested 1,350 CellChatDB (50) interactions. Overall, the total of 764 ligand × receptor gene pairs were testable in all four cohorts (**Supplementary Table 18**). The co-regulation and mixed blocks were recalibrated against the empirical null. For the three cohorts distributed as TPM, we rebuilt expected counts as the inputs to CID (**Supplementary Figure S7**; **Supplementary Section 4.1**).

At FDR < 0.05 and |ρ| ≥ 0.01, abundance entries outnumbered co-regulation entries by 4- to 280-fold in every response group with abundance calls (**Figure 6a**) and were highly concordant between cohorts (median Spearman ρ = 0.80 in NR and 0.81 in RE over the six cohort pairs, with 96% sign agreement; **Figure 6b**), with 420 and 318 entries replicated in NR and RE (1.6 and 1.0 expected by chance; **Figure 6c**). In contrast, the few co-regulation and mixed calls of each cohort were not concordant and rarely replicated (**Supplementary Section 4.2**; **Supplementary Table 19**). We therefore combined the recalibrated statistics of the four cohorts by Stouffer’s method (51, 52), which gave 31 and 26 significant co-regulation entries in NR and RE, respectively (**Supplementary Figure S8**).

**Figure 6.**
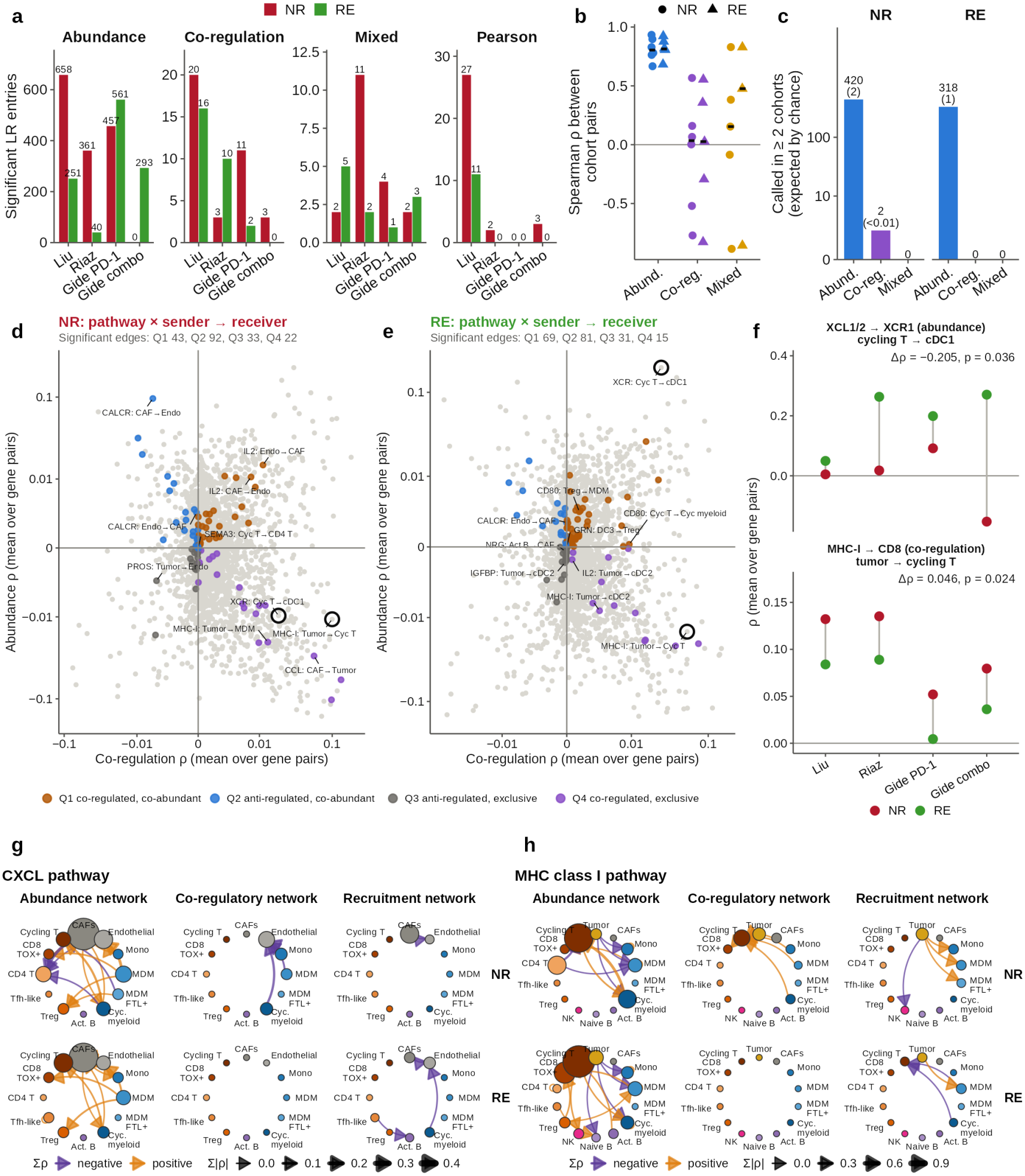
CID across four melanoma ICB cohorts. Results over the 764 ligand-receptor gene pairs testable in all cohorts. Red = non-responders (NR), green = responders (RE). **(a) Significant LR entries** per block (FDR < 0.05, |ρ| ≥ 0.01) per cohort and response group (NR: Liu 72, Riaz 32, Gide anti-PD-1 19, Gide combination 10; RE: 47, 18, 22, 22). **(b) Concordance between the six cohort pairs in A/E/M blocks**: Spearman correlation of entry effect sizes over entries called in either cohort; bar = median; cohort pairs with ≤ 5 such entries are omitted. **(c) Entries called in the same block and response groups** in ≥ 2 cohorts. The number expected by chance are shown in parentheses. **(d, e) Abundance × co-regulation quadrants of pathway × sender → receiver triplets** in NR (in d) and RE (in e): co-regulation (x-axis) and abundance (y-axis) ρ of cross-cell type entries combined over cohorts and gene pairs of each triplet. Coloured by quadrant when significant (q < 0.05 and |Z| ≥ 1.96 on both axes), with the number of significant triplets per quadrant above each panel; circled = XCL1/2 → XCR1 from cycling T cells into cDC1 and MHC-I from tumor cells into cycling T cells. **(f) The two triplets with a nominally significant NR − RE difference**: abundance ρ of XCL1/2 → XCR1 from cycling T cells into cDC1 (left) and co-regulation ρ of MHC-I → CD8 from tumor cells into cycling T cells (right) per cohort, averaged over gene pairs. **(g, h) Cell type networks of the CXCL (g) and MHC-I (h) pathways** in NR (top) and RE (bottom): abundance, co-regulatory and recruitment networks, from entries combined over cohorts at FDR < 0.05, |mean ρ| ≥ 0.01 and ≥ 5% expressing reference cells for every subunit gene pair of an interaction. Arrows point from sender (ligand) to receiver (receptor) cell type; width = summed |ρ| of the pathway’s called interactions; colour = sign of the summed ρ (orange positive, purple negative); loops = within-cell type edges; node size = total strength; only cell types with an edge are shown.

CID facilitated nominating interactions that differ between response groups. We read the abundance and co-regulation blocks of the combined cohorts together. Specifically, we averaged both blocks over the gene pairs of each pathway × sender → receiver triplet and placed each triplet in one of four quadrants by the signs of its co-regulation and abundance coupling (**Figure 6d, e**; **Supplementary Table 20**; **Supplementary Figure S9**; **Supplementary Section 4.3**). Of 13,398 cross-cell type triplets, 190 and 196 were significant on both blocks in NR and RE, respectively. Among these triplets, we tested the NR − RE difference by permuting the response labels within each cohort (5,000 permutations; see **Methods**). Among seven candidate triplets whose difference had the same direction in at least three cohorts, two were nominally significant, both with the same direction in all four cohorts (**Figure 6f**; **Supplementary Table 21**; **Supplementary Section 4.4**).

Firstly, the abundance coupling of XCL1/2 → XCR1 from cycling T cells into cDC1 was stronger in RE (mean ρ = 0.196 vs −0.010 in NR; Δρ = −0.205, p = 0.036), with no co-regulation in either group: tumors with more cycling T cells carried more cDC1 in responders. Secondly, MHC-I → CD8 co-regulation from tumor cells into cycling T cells was stronger in NR (mean ρ = 0.100 vs 0.053 over 12 gene pairs; p = 0.024), while its abundance coupling was negative in both groups and did not differ (p = 0.70). This co-regulation was shared by all sender cell types and tracked IFNG expression per cycling T cell (**Supplementary Figure S10**; **Supplementary Section 4.5**), indicating an interferon-γ-coupled MHC-I program that is present in both groups. Neither half of the mixed block showed response-specific recruitment into cycling T cells (**Supplementary Section 4.6**; **Supplementary Table 22**).

To inspect the broader scope of interactions of XCL1/2 → XCR1 and MHC-I → CD8 at signaling pathway level, we aggregated the combined calls within their respective pathways into abundance, co-regulatory and recruitment networks of cell types (**Supplementary Figure S11**; **Supplementary Table 23**; **Supplementary Section 4.7**), and compared the CXCL and MHC-I networks between response groups (**Figure 6g, h**). In the CXCL pathway (**Figure 6g**), several LR pairs were NR specific: CXCL12 → CXCR4 linked CAFs and endothelial cells negatively with CD4+ T cells (CAFs: Σρ = −0.14) and exhibited CXCL12-modulated T cell exclusion from FAP+ CAFs (60). Also, CXCL9 and CXCL10 from FTL+ macrophages associated negatively with cycling T cells in the abundance network. In RE, none of these edges was called, and the strongest RE specific edge was CXCL13 → CXCR3 within cycling T cells (Σρ = 0.14). This aligns with CXCL13 production by tumor-reactive PD-1-high CD8+ T cells, whose presence predicted response to PD-1 blockade (61). In neither group did the CXCR3 ligands form a recruitment edge into cycling T cells. In the MHC-I pathway (**Figure 6h**), co-regulatory edges were called in NR only and converged on cycling T cells, led by tumor HLA-B → CD8A and CD8B (Σρ = 0.14), reflecting the stronger MHC-I → CD8 co-regulation in NR (**Figure 6f**).

Overall, CID provides insights to cell type-resolved cell-cell communications underlying melanoma ICB.

## Discussion

Herein, we developed CID to resolve the gene-gene covariance of bulk RNA-seq by cell type. CID takes the output of single-cell-guided deconvolution and, by a two-step LMDI, splits the bulk covariance of a gene pair exactly into a cell type × cell type matrix, and each entry into abundance, co-regulation and mixed blocks. While existing approaches analyze each deconvolved cell type matrix separately (5), CID computes covariance contributions from every cell type pairs that sums to the overall bulk covariance, hence these contributions are comparable across cell types and blocks.

We observed that cell type abundance carries most of the bulk covariance. In the four ICB cohorts, abundance entries outnumbered co-regulation entries by 4- to 280-fold and were the only entries that replicated across cohorts. In primary melanoma networks, 87.4–91.6% of the edges were dominated by a within-cell type abundance driven covariances. This is in line with the spurious correlations induced by the compositions (25), and suggests that a large portion of the LR co-expression reported from bulk tumors reflects the co-abundance of cell types than signaling between them. CID’s framework to distinguish abundance from co-regulations provides a systematic approach to delineate the ligand-receptor interactions from the co-abundance signals.

Notably, cell type resolution improved the biological content of bulk co-expression networks. CID tumor networks captured cancer-essential genes better than the bulk networks and, interestingly, better than the networks built from deconvolved tumor-specific expression. Further, their neighborhoods recapitulated more knockdown signatures. The gain primarily came from identifying which edges are carried by tumor cells. These results show that cell type resolutions in the existing bulk co-expression networks (11, 24) can be re-capitulated without new data to nominate *de novo* pathways and regulators of specific cell types in the TME.

Decomposition into abundance and co-regulation components yielded the mixed (M) block reflecting cell influx/outflux associated with individual gene(s). In simulated tissues, M block recovered the ground-truth LR interactions more accurately than LIRICS-style inferences, and in Slide-seqV2 sections of melanoma brain metastases, M block-based LR calls were supported by the co-localization of receiver cells with ligand-expressing sender cells. The supported axes included macrophage SPP1 with CAFs, consistent with the reported interplay of SPP1+ macrophages with fibroblasts (62). We remark that the M block portrays regional co-localization at the scale of the tissue sampled, but not contact-dependent signaling at cellular level.

In pre-treatment melanoma, CID nominated two axes of cell-cell interactions showing robust associations with ICB response across all four cohorts: the co-abundance of cycling T cells with cDC1 through XCL1/2 → XCR1 in responders, and stronger interferon-coupled MHC-I → CD8 co-regulation in non-responders. Both agree with the known biology of cDC1 recruitment (63) and of prolonged interferon signaling (64), and with chronic stimulation driving CD8+ T cells toward TOX-dependent exhaustion (65, 66), a state enriched in non-responders to ICB (67).

While our study has led to several findings, it is worth discussing its limitations. Firstly, CID inherits the errors of deconvolution. With deconvolved inputs, 20–46% of null entries reached nominal p < 0.05 in the co-regulation and mixed blocks even with the true cell fractions, indicating that the samplewise cell type-specific expression is the limiting step. Recalibration against an empirical null (41) restored calibration at the cost of power: in simulation, ground-truth proportions discovered recruitment-like entries among all candidates from about 150 samples, whereas deconvolved inputs did not at 320 samples. Hence, in cohorts of current size, rankings and effect sizes are more informative than the number of significant entries, and better estimates of cell type-specific expression will directly extend what CID can discover. Secondly, the sender of a cross-cell type entry is not always resolved, since cell type proportions sum to one and the deconvolved profiles of a gene are correlated across cell types; the receiver and the type of mechanism are identified more reliably. Thirdly, the spatial support of the M block depended on the cell type diversity of a section and was not consistent across patients. Finally, the CPM-closed abundance is sensitive to a few dominant genes, which calls for a normalization that is robust to them.

In summary, CID dissects bulk gene-gene covariance into cell type-resolved abundance, co-regulation and recruitment-like components. Given the wealth of bulk RNA-seq cohorts with clinical annotation, CID paves the way for cell type-resolved network models of the TME at sample sizes that single-cell and spatial studies do not yet reach.

## Data availability

This study analyzed published data only. The melanoma single-nucleus RNA-seq reference and the Slide-seqV2 spatial transcriptomes of Biermann et al. are available from GEO under accessions GSE200218 and GSE185386. For the ICB cohorts, raw counts of the Riaz cohort are available from GEO under accession GSE91061. The raw count matrix of the Liu cohort was obtained from its GitHub repository (https://github.com/vanallenlab/schadendorf-pd1), with clinical annotation in the supplementary data of Liu et al. Expression and clinical annotation of the Riaz, Gide and Hugo cohorts were obtained from the open processed data of the Cancer Immunology Data Engine (CIDE; https://cide.ccr.cancer.gov; Zenodo record 15012969) (68); the original data are available from ENA under accession PRJEB23709 (Gide) and from GEO under accession GSE78220 (Hugo). The primary melanoma cohorts are available from the Genomic Data Commons (TCGA SKCM) and from GEO under accessions GSE112509 (Kunz) and GSE98394 (Badal). CRISPR gene effects were obtained from DepMap Public 25Q3 (https://depmap.org), shRNA signatures from LINCS (GEO GSE92742), cell type signatures from MSigDB C8 (v2025.1) and ligand-receptor interactions from CellChatDB. Source data for all figures are provided in the Supplementary Tables.

The simulated datasets, the deconvolved inputs and CID results of each cohort, and the scripts that reproduce the simulations, benchmarks and figures of this study are deposited at Zenodo (10.5281/zenodo.24697620). CID is implemented as an R package (version 0.2.0), available at Zenodo (10.5281/zenodo.24697363).

## Supplementary data

Supplementary Data are available online with this preprint.

## Author contributions

Conceptualization: W.M.S.; Methodology: W.M.S.; Data Curation: W.M.S.; Visualization: W.M.S.; Writing, Original Draft: W.M.S.; Writing, Review & Editing: W.M.S.; Investigation: W.M.S.; Supervision: W.M.S.; Funding acquisition: W.M.S.

## Acknowledgements

This work was supported in part through the computational and data resources and staff expertise provided by Scientific Computing and Data at the Icahn School of Medicine at Mount Sinai and supported by the Clinical and Translational Science Awards (CTSA) grant UL1TR004419 from the National Center for Advancing Translational Sciences. Research reported in this publication was also supported by the Office of Research Infrastructure of the National Institutes of Health under award number S10OD026880 and S10OD030463. Use of generative AI: The author used Claude (Anthropic; primarily the Claude Opus 5.5 and Claude Fable 5.2 models, accessed between 23 October and 30 November 2026) during this study. The concept of CID, its mathematical framework and the overall study design originated with the author. Claude was used, under the direction of the author, to refine and check the mathematical derivations, to write and debug code for the CID R package and the analysis scripts, to carry out the computational experiments (simulations, benchmarks and cohort analyses) and to prepare figures and supplementary tables from their results. Claude was also used to edit and reorganize the text of the manuscript and the supplementary documents. The author reviewed and verified all derivations, code, results and text, and takes full responsibility for the content of this article.

## Funding

This study was supported by the National Institutes of Health (NIH) under award number R35GM142918 and R01CA301050 (W.M.S.).

## Conflict of interest

None declared.

## Notes

https://github.com/songw01/CID

### Competing Interest Statement

The authors have declared no competing interest.

