## Supplemental Material for "Cell type Interaction Decomposition resolves bulk gene co-expression into cell type abundance and co-regulation"

**Table of contents**

1. Evaluation of CID’s statistical robustness on simulated data with known ground truth ... 2
   - 1.1 Sensitivity of CID to per-cell noise and profile distinctness ... 2
   - 1.2 CPM abundance closure and calibration of the mixed block in the scMultiSim designs ... 2
   - 1.3 Deconvolution methods and empirical-null recalibration of CID calls from deconvolved bulk ... 3
   - 1.4 Power of CID by sample size with ground-truth and deconvolved inputs ... 4
2. Evaluation of CID’s performance in detecting cell type-resolved gene interactions in primary melanoma transcriptome cohorts ... 5
3. Evaluation of CID’s capacity to detect recruitment-like events ... 7
4. Applications to ICB-treated metastatic melanoma cohorts ... 8
   - 4.1 Rebuilt counts reproduce deposited raw counts at the bulk level, with more liberal CID calls ... 8
   - 4.2 Concordance and replication of CID calls across the four ICB cohorts ... 9
   - 4.3 Pathway-level quadrants ... 9
   - 4.4 Leave-one-cohort-out analysis and an independent cohort for the response-associated differences ... 10
   - 4.5 MHC-I → CD8 co-regulation is interferon-coupled and present in both response groups 10
   - 4.6 The two halves of the mixed block show no response-specific recruitment ... 11
   - 4.7 Cell type networks per signaling pathway ... 11

Supplementary Tables ... 13

Supplementary Figures ... 18

References ... 29

**Supplementary Tables 2, 9 and 11–23** are provided as separate Excel workbooks, and their captions are listed under Supplementary Tables. The **Supplementary Methods** are provided as a separate document.

### 1. Evaluation of CID’s statistical robustness on simulated data with known ground truth

#### 1.1 Sensitivity of CID to per-cell noise and profile distinctness

We evaluated noise sensitivity towards the recovering cell type-resolved covariances through simulation. Specifically, we varied the per-cell expression noise and the spread of the base cell type profiles as the standard deviations (SD) ranging from 0.1 to 3, one at a time (10 levels, 50 datasets per level, $n = 120$). Per-cell noise determined what could be recovered (**Figure 2c**; **Supplementary Table 13c**). Co-regulation was detected in 100% of datasets until the noise SD reached 0.5, and dropped to 52% at 0.75 and 14% at 1. Pearson residuals lost power earlier (70% at 0.5). The mixed block held up best (90% at SD 1 and 52% at 1.5), since half of the recruitment signal is T-cell abundance. Abundance was detected at every level. Notably, weakened signals were missed but not mismatched: calls in the wrong block stayed at 0–3% at every level of both settings. Null false-positive rates stayed at 4.9–6.2% up to SD 1 and rose modestly at SD 2–3 (6.0–7.0%), while Pearson residuals became conservative (0.9% at SD 3; **Figure 2d**). On the other hand, profile spread had almost no effect: abundance, co-regulation and mixed signals were detected in 100% of datasets across the whole range (Pearson 92–100%), with null false-positive rates of 4.5–6.4% (**Supplementary Figure S2**). We remark that the cell type-specific expression used for CID was the ground truth in these simulations, to control for the noise from the cell type deconvolution step.

#### 1.2 CPM abundance closure and calibration of the mixed block in the scMultiSim designs

CID measures the abundance of each cell type as its share of bulk CPM (i.e. CPM closure; see **Methods**), rather than rescaling the cell type abundances to sum to one. To justify this choice, we compared the two closures on the original scMultiSim cohorts (**Supplementary Figure S4c**; **Supplementary Table 14d**). With ground-truth proportions, rescaling to sum to one raised the null false-positive rates two- to five-fold, from 5.8–7.6% to 21–26% across cell types and from 10–12% to 22–50% within cell types, compared to the CPM closure. With InstaPrism-inferred cell type-specific expression, the rates rose from 17–34% to 48–57% across and from 13–33% to 39–72% within cell types. Hence, we used CPM closure throughout.

The extended scMultiSim design exposed a calibration limit of CID, driven by outliers: the null false-positive rate of the M block rose from 8.2% in the original design to 32%. In this design, the 16 LR genes accounted for ~10% of the counts of each cell type, and their share varied from sample to sample. Under CPM closure, this variation pulled every other gene of a receiver up or down with the abundance of its senders, and null false positives concentrated at these sender → receiver entries (up to 72%; **Supplementary Figure S4b**). In contrast, the true per-cell profiles remained calibrated (oracle, 6% across cell types). Indeed, computing library sizes, TMM factors and the abundance closure without the 20 planted genes restored calibration (8.1%) and raised the AUROC to 0.96, with 18 of 40 entries detected over all candidates and 31 of 40 when the pair was known, while the LIRICS-style call remained at 0.59 (**Supplementary Figure S4a, d, e**; **Supplementary Table 15**). Since this correction requires knowing which genes were planted, we regard it as a sensitivity analysis. For real data, it motivates a normalization that excludes a few dominant, highly variable genes. Since such genes are not known in advance, CID handles this with cid_empirical_null(), which recalibrates the E and M statistics of each sender → receiver entry against the tested pairs themselves, and is the default in cid_lr_workflow() (null = "empirical"; see **Section 1.3** and **Methods**).

#### 1.3 Deconvolution methods and empirical-null recalibration of CID calls from deconvolved bulk

Since CID takes its inputs from a deconvolution, we asked how the choice of deconvolution method affects its performances. We built a benchmark from real cells by splitting a melanoma single-nucleus RNA-seq atlas by patient into a reference half and a cohort half. Each cohort was constructed through pooling 50,000 cells into each of 100 pseudobulk tumors (three cohorts; see **Methods**). On real LR genes, we simulated four co-regulated pairs, four recruitment pairs and one abundance-only pair, with 150 CellChatDB pairs as nulls. With the ground-truth cell type proportions, CID detected all 12 co-regulated and all 12 recruitment entries at null false-positive rates of 4.8% and 6.4% (**Supplementary Figure S5b–d**).

We then replaced the ground-truth proportions with inferred cell proportions from InstaPrism, MuSiC, CIBERSORT or xCell (see **Methods**). MuSiC estimated the proportions most accurately (mean $r = 0.99$ across cell types), followed by InstaPrism (0.96) and CIBERSORT (0.93), whereas xCell estimated them poorly (0.83; **Supplementary Figure S5a**). CID detected 11 of 12 co-regulated and 10–11 of 12 recruitment entries with InstaPrism or MuSiC, 8 and 7 with CIBERSORT, and one of each with xCell, in line with the accuracy of their inferred proportions (**Supplementary Figure S5b**). However, no deconvolution controlled false positives: 20–28% of null entries reached $p < 0.05$ in the co-regulation block and 40–46% in the mixed block (**Supplementary Figure S5c**). Notably, the true proportions did no better (20% and 42%), indicating that the error arises from estimating the cell type-specific expression of each sample, and not from the proportions. Nonetheless, planted entries still ranked well above nulls (AUROC = 0.87–0.98; **Supplementary Figure S5d**).

In the real-gene pseudobulk benchmark, the nominal p-values of CID results from deconvolved inputs were anti-conservative (**Supplementary Figure S5c**). Since every gene pair in a cell type inherits the same deconvolution error, the null statistics were shifted and over-dispersed: across the cell types, their median SD was 1.8–2.9 with deconvolved inputs, compared with 1.09 with the ground-truth proportions. We therefore recalibrated each entry and block against an empirical null estimated from the tested pairs themselves (see **Methods**) (1). This restored the null false-positive rates to 1.3–4.2% in the co-regulation block and 4.5–6.8% in the mixed block for every deconvolution, and left the ranking unchanged (**Supplementary Figure S5c, d**). With the ground-truth proportions, it kept all 24 planted entries at $p < 0.05$. In the extended scMultiSim cohorts, it also corrected the miscalibration from dominant LR genes without knowing their identity (null false-positive rate 4.3%, from 36%), detecting 21 of 40 native entries at BH $q < 0.05$, compared with 18 of 40 when the planted genes were excluded from normalization (**Supplementary Figure S5e**). However, calibration costs power. At the same 5% level, 50–58% of the co-regulated and 17–50% of the recruitment entries (i.e. planted LR pairs tested at their designed sender → receiver cell types; 4 pairs × 3 cohorts = 12 per block) were detected with InstaPrism, MuSiC or the true proportions, and none passed BH correction across all candidates in 100 samples (**Supplementary Figure S5f**).

#### 1.4 Power of CID by sample size with ground-truth and deconvolved inputs

To estimate how many samples CID needs, we subsampled 20 to 400 tissues from the pooled scMultiSim cohorts of the original design and scored the simulated co-regulation entries (E; 15 TF80 → target edges in myeloid cells) and mixed entries (M; two CCIs and one recruitment) with four inputs: the ground-truth cell type proportions, InstaPrism, and the bulk allocated by the MuSiC or the true cell proportions (see **Methods, Power analysis by sample size**; **Supplementary Figure S6**; **Supplementary Table 9**). With the ground-truth proportions, power was driven by sample size. Specifically, M entries were detected at their designed entries in 72%, 98% and 100% of cases at $n = 40$, 80 and 160 (empirical-null $p < 0.05$), and E entries in 31%, 52% and 66% (**Supplementary Figure S6a**). Discovery over all candidate entries needed more samples: M entries passed BH $q < 0.05$ in 22%, 77% and 100% of cases at $n = 80$, 160 and 320, whereas E entries did so in 3% at $n = 160$ and 30% at $n = 320$ (**Supplementary Figure S6b**). The nominal false-positive rate rose slowly with $n$ (E from 7% to 10% and M from 8% to 13% between $n = 40$ and 320), and the empirical null kept it at 4–6% (**Supplementary Figure S6c**).

With deconvolved inputs, power was limited by the cell type-specific expression estimates rather than by the cell proportions. MuSiC estimated the proportions almost exactly ($r$ = 0.993–0.998 per cell type; **Supplementary Table 9c**), and its allocated inputs performed as the true proportions did: 16–55% of E and 37–67% of M entries were detected between $n = 40$ and 320 (true fractions, 16–55% and 30–67%), with an AUROC of 0.75–0.84 for M. InstaPrism detected fewer, and its M detection plateaued at 33–40% from $n = 60$. However, no deconvolved input yielded an M discovery over all candidates at any sample size, and E discoveries reached only 13–15% at $n = 320$ with MuSiC or the true proportions (**Supplementary Figure S6b**). Notably, the nominal false-positive rate grew with $n$ for every deconvolved input (M at $n = 320$: 41% with MuSiC and the true proportions, 58% with InstaPrism; **Supplementary Figure S6c**), since the bias from the shared allocation error remains constant while the standard error shrinks. The empirical null held these rates at 4–6% throughout. The extended design showed the same pattern in the M block: per-entry detection with MuSiC was 76% at $n = 80$ and 90% at $n = 320$, but discovery over all candidates reached 21% and 38%, compared with 44% and 97% with the ground-truth proportions and the planted genes excluded from normalization (**Supplementary Table 9b**).

In summary, with ground-truth cell type proportions, about 150 samples suffice to discover recruitment-like M entries among all candidates, whereas co-regulation needs more than 300. With deconvolved bulk, CID ranks simulated entries above nulls and detects them when they are tested as prespecified hypotheses, but does not discover them among all candidates in moderately sized clinical cohorts (~ 50 samples). In such cases, CID calls from deconvolved bulk are best read as nominations for validation, and the empirical-null recalibration is required for such inputs. For cohorts with sufficient sample sizes (> 200 samples), CID provides feasible alternatives to detect cell cell interactions as co-regulations and recruitment-like events across different cell types.

#### 2. Evaluation of CID’s performance in detecting cell type-resolved gene interactions in primary melanoma transcriptome cohorts

MEGENA is a gene co-expression network method that resolves gene interactions into multiscale modules, and thereby facilitates the identification of key pathways and their regulators in tumor biology (2). In primary melanoma, MEGENA networks identified key regulators underlying prognosis (3). At the protein level, multiscale networks of seven cancer types identified aberrant protein interactions and oncogenic regulators (4), and network models of the prostate cancer immune microenvironment nominated ROMO1 as a marker of heterogeneity and prognosis (5).

To this end, we applied CID to the MEGENA co-expression networks of three primary melanoma cohorts: TCGA SKCM ($n = 103$), Kunz et al. ($n = 56$) and Badal et al. ($n = 51$) (see **Methods**) (3). Each cohort was deconvolved by InstaPrism against the Biermann et al. (6) reference and summarized into 7 major cell types. Every network edge with both genes resolved by deconvolution (40,512, 41,361 and 40,639 edges in Kunz, Badal and TCGA) was then decomposed into its $7 \times 7$ cell type × cell type entries, each with abundance, co-regulation and mixed blocks. When each edge was assigned to the entry carrying the largest share of its bulk correlation, most edges were dominated by a within-cell type entry (87.4%, 90.1% and 91.6%): tumor-tumor entries for 66.3%, 53.4% and 71.2% of edges, and within-cell type entries of non-tumor cells for a further 21.1%, 36.7% and 20.4%. Thus, bulk co-expression networks are composites of cell type-specific subnetworks that are effectively decomposed by CID.

**CID-derived tumor networks better capture tumor dependencies.** We reasoned that if CID recovers the tumor-intrinsic subnetwork, the connectivity of genes in this subnetwork should better reflect their essentiality to melanoma cells. To test this, we compared six MEGENA-derived networks per cohort: (i) the original bulk networks as the baseline; (ii) tumor-specific networks built from tumor-specific expression, as a positive control; (iii–v) CID tumor networks, which kept the bulk edges whose tumor-tumor entry was significant (BH-adjusted $p < 0.05$, effect $\geq 0.01$) in the total (iii), co-regulation (iv) or abundance (v) block; and (vi) CID tumor dominant-edge networks, which kept the bulk edges whose largest total entry was the tumor-tumor entry and carried at least half of a positive bulk correlation, with the same detection filter (see **Methods**).

CID tumor networks captured cancer-essential genes better than their bulk and tumor-specific counterparts. We correlated the node strength of each gene with its CRISPR gene effect (Chronos) (7) across 75 skin cancer cell lines of the Cancer Dependency Map (DepMap; DepMap Public 25Q3, https://depmap.org) (8). Higher connectivity was significantly associated with stronger dependency (i.e. more negative gene effect) in all networks and cell lines (Spearman FDR $< 0.05$), but the association was stronger in the CID tumor networks (median $\rho = -0.26$, $-0.27$ and $-0.28$ in TCGA, Kunz and Badal) than in the bulk networks ($-0.16$, $-0.13$

and −0.12) or the tumor-specific networks (−0.18, −0.15 and −0.15; paired Wilcoxon $p$ = 5.39E-14 for every comparison; **Figure 4a**).

Notably, the abundance block alone performed as well as the total (median $\rho$ = −0.27 to −0.28), indicating that the gain comes from resolving which edges are carried by tumor cells. Overall, CID offers cell type resolutions in bulk co-expression networks to prioritize tumor dependencies better than the bulk or the tumor-specific networks.

**Neighborhoods of perturbed genes in CID tumor networks recapitulate knockdown signatures.** We asked whether the cell type-resolved edges reflect cascades of gene interactions within the respective cells. Specifically, we tested whether the network neighborhood of a gene reflects the transcriptional consequences of perturbing that gene in melanoma cells. For every knocked-down gene with an shRNA signature in A375 cells from LINCS (fold change > 1.2, FDR < 0.05), we tested its 5-step network neighborhood for enrichment of the up- or down-regulated signature genes (FET). Neighborhoods in the CID tumor networks were enriched for more signatures than those in the bulk and tumor-specific networks in all three cohorts: 12.5%, 11.3% and 3.2% of down-regulated signatures in TCGA, Kunz and Badal, vs 7.3%, 7.0% and 0.0% for bulk and 5.6%, 1.6% and 0.3% for tumor-specific networks (FDR < 0.05; **Figure 4b**). Up-regulated signatures showed the same pattern (12.3%, 6.1% and 1.5% vs 7.8%, 3.3% and 0.0% for bulk). In summary, the tumor compartments in the CID decomposed co-expression network improves the recovery of perturbation responses observed in melanoma cells.

**CID cell type networks are specific to their cell types beyond tumors.** We then examined whether CID extends to the non-tumor compartments of the TME. For each cell type, we built a within-cell type network from significant entries (effect ≥ 0.05, both genes detected in ≥ 5% of reference cells of that type) and tested its genes against MSigDB C8 cell type signatures grouped into T/NK (32 signatures), B/plasma (18), myeloid (46), stromal (57) and endothelial (50) families. As a baseline, we used the bulk network restricted to genes expressed in each cell type, and we measured specificity as the fraction of signatures enriched in the matched family (FET FDR < 0.05) minus the mean proportions in the other families (**Figure 4c, d**; **Supplementary Table 16**). CID networks were more specific than the expression-filtered bulk networks (mean specificity 0.62, 0.63 and 0.66 for the total, co-regulation and dominant-edge networks vs 0.42), with similar on-target enrichment (84% vs 82% for co-regulation) and half the off-target enrichment (21% vs 41%). For instance, the bulk network restricted to B/plasma-expressed genes was enriched for 78% of T/NK and 59% of myeloid signatures, whereas the CID B/plasma co-regulation network was enriched for neither (0%) and retained 76% of B/plasma signatures. Similarly, off-target enrichment of T/NK and stromal signatures in the endothelial network dropped from 47% and 50% to 6% and 8%. Random gene sets of the same size drawn from the expressed genes reached a specificity of only 0.04–0.23, so the selectivity comes from the CID decomposition and not from the smaller size of the CID networks. The myeloid co-regulation network remained broad (68% of T/NK and 70% of B/plasma signatures), in line with the shared immune programs of myeloid and lymphoid cells.

### 3. Evaluation of CID’s capacity to detect recruitment-like events

To test whether the M block captures spatial components in bulk tissues, we designed a validation framework that simulates bulk RNA-seq from real spatial transcriptomes with ground-truth spatial contexts. Specifically, we turned to the Slide-seqV2 spatial transcriptomes of melanoma metastases from Biermann et al. (6): 16 sections from 11 patients, i.e. 11 sections of brain metastases (MBM) from 7 patients and 5 sections of extracranial metastases (ECM) from 4 patients. Each section was cut into 200 µm tiles, and each tile was treated as a pseudobulk sample ($\geq$ 20,000 UMI and $\geq$ 50 beads), so that CID is applied across the tiles of a section against a single-cell reference built only from the snRNA-seq of the same study (24 cell states, 108,456 nuclei; see **Methods**). Two sections, the third replicates of MBM05 and MBM11, had too few beads to tile (6,307 and 9,627 beads, respectively), and two sections were nearly pure tumor (MBM07 and MBM13). This left 12 sections with 116–194 tiles each and a median depth of 61,321–180,977 UMI per tile (**Supplementary Table 12a**).

As ground truth independent of CID, we classified single beads by canonical marker genes alone, requiring exactly one marker class per bead (tumor, myeloid, stromal, endothelial, T/NK or B/plasma; 53.0% of beads assigned; see **Methods**). For each ligand and sender → receiver class pair, we then asked whether receiver beads were enriched around ligand-expressing sender beads at radii of 25, 50, 100 and 200 µm, as a ligand-conditioned extension of cell-proximity (neighborhood) enrichment tests (9–11). The regression was adjusted for bead UMI and recalibrated against an empirical null across ligands (see **Methods**). The bead statistic was signed by the direction of the CID call, and called axes (ligand × sender class → receiver class combinations tested by CID) were ranked against uncalled axes by AUROC, with a permutation of call labels within each class pair.

Tile CID gave 143 cross-cell type $M_{recv}$ calls (FDR $< 0.05$, $|\rho| \geq 0.01$, $\geq$ 5% expressing reference cells). These calls were concentrated in the brain sections richest in non-tumor cells (41 in MBM06, 37 and 22 in the two MBM11 replicates, and 9 in MBM08), where monocyte-derived macrophages (MDM) made up 15–46% of a tile on average, whereas the ECM sections, ~90% tumor, gave 0–11 (**Figure 5c**; **Supplementary Table 12**). In the three sections with the most calls, called axes ranked above uncalled axes at the bead level (**Figure 5b, d, e**): AUROC = 0.70–0.78 in MBM11 rep1 (permutation $p = 0.003$ at every radius; 16 evaluable axes), 0.59–0.64 in MBM11 rep2 ($p \leq 0.01$ at 25, 100 and 200 µm; 28 axes) and 0.67 and 0.66 at 100 and 200 µm in MBM06 ($p = 0.027$ and 0.010; 14 axes). Notably, axes called only in the abundance block did not rank above uncalled axes (AUROC = 0.41–0.56 in the same sections), where uncalled axes are all remaining tested axes with no call in either block, not a random sample. This indicates that the bead-level enrichment is specific to the M block and is not explained by co-abundant cell types. Further, calls from MBM11 rep1 replicated on the beads of the second section from the same patient (AUROC = 0.66–0.69, $p \leq 0.04$), whereas the reverse direction did not (0.39–0.53).

The supported axes included positive coupling of macrophage SPP1 with CAFs and endothelial cells (bead $z$ = 3.7 and 2.3, respectively, at 100 µm). Here, bead $z$ is the UMI-adjusted regression t-statistic comparing the receiver fraction around ligand-positive and ligand-negative sender beads, recalibrated against the empirical null across ligands (see **Methods**) (1). Other positive axes included MDM HLA-F with cycling T cells through CD8A ($z = 3.4$) and tumor SEMA3B with MDM ($z = 2.1$). Negative coupling was observed for macrophage SPP1 with tumor cells through CD44 ($z = -4.2$), tumor SPP1 with endothelial cells ($z = -4.2$) and tumor ANXA1 with MDM through FPR1 ($z = -3.5$; **Supplementary Table 12b**). Interestingly, the enrichment did not decay with distance and was flat or rose up to 200 µm (**Figure 5d**), suggesting that $M_{recv}$ captures regional co-localization of receivers with ligand-high senders at the resolution of the tiles it was called from, not contact-range signaling. In the ECM sections and in MBM08, few axes were evaluable (4–6) and the results were inconsistent (AUROC = 0.16–0.65, none significant). Across the 7 sections with ≥ 3 evaluable axes, the median AUROC was 0.54–0.64 depending on the radius, and 4 of 7 sections exceeded 0.5 at 100 µm.

### 4. Applications to ICB-treated metastatic melanoma cohorts

#### 4.1 Rebuilt counts reproduce deposited raw counts at the bulk level, with more liberal CID calls

Since CIDE provides log2(TPM + 1) and not counts, we rebuilt expected counts for the Riaz and Gide cohorts by reverting the length normalization of TPM (see **Methods, Application to immune checkpoint blockade cohorts**). To check this reconstruction, we compared it with the raw counts deposited for the same 51 pre-treatment samples of the Riaz cohort (GEO GSE91061), over the 20,419 genes shared by both. After TMM normalization, the rebuilt counts closely matched the raw counts (**Supplementary Figure S7a**; **Supplementary Table 11**): the median per-gene correlation across samples was 0.98 for 15,406 expressed genes (mean CPM ≥ 1; 10th percentile 0.89) and 0.99 for LR genes, the per-sample correlation was 0.92–0.96, and gene-gene correlations were preserved ($r = 0.98$ over 300 LR genes). Accordingly, the deconvolved inputs also agreed: cell-state shares correlated at a median r of 0.91–0.93, and per-cell expression of LR genes at 0.97.

We then re-ran the deconvolution and CID on the raw counts (with the earlier settings, i.e. nominal p-values and the size factor in the abundance contribution), using the same non-responder (NR; $n = 32$) and responder (RE; $n = 18$) samples. CID effect sizes from rebuilt and raw counts correlated at $r$ = 0.64–0.74 per block (0.60–0.79 per block and group; **Supplementary Figure S7c**), and entries called in either run agreed in sign in 98–100% of cases. However, the rebuilt counts yielded more calls (**Supplementary Figure S7b**): 80 vs 18 co-regulation entries and 80 vs 61 mixed entries in NR, and 19 vs 10 and 25 vs 11, respectively, in RE, while retaining 16 of the 18 co-regulation calls from raw counts. Restricting the rebuilt counts to the raw-count gene universe gave the same result (68 co-regulation entries in NR, 17 of 18 raw-count calls retained), suggesting that the difference stems from the upstream quantification (i.e. the CIDE pipeline vs the deposited hg19 counts) and not from the back-transformation itself. Notably, the MHC-I → CD8 pattern held with raw counts and was, if anything, stronger (e.g. HLA-F → CD8B, $\rho = 0.34$ in NR vs 0.23 in RE; **Supplementary Figure S7d**). In summary, the count reconstruction is faithful at the bulk level and preserves the direction of CID effects, but makes the calls more liberal. We therefore interpret the CIDE cohorts by effect-size concordance and the cross-cohort combination, and not by per-cohort call counts.

#### 4.2 Concordance and replication of CID calls across the four ICB cohorts

Abundance dominated LR covariance across cohorts (**Figure 6a**; **Supplementary Table 17c**). At FDR $< 0.05$ and $|\rho| \geq 0.01$, abundance entries outnumbered co-regulation entries by 4- to 280-fold in every response group (e.g. 658 vs 20 in Liu NR, 361 vs 3 in Riaz NR and 561 vs 2 in Gide anti-PD-1 RE), and the 22 responders to combination therapy had 293 abundance entries and no co-regulation entry. The only exception was the 10 non-responders to combination therapy, with no abundance entry due to the limited power. The Pearson residual approach (P), which removes all abundance-coupled covariance, was rarely significant outside Liu (0–3 entries per group vs 27 and 11 in Liu). Further, the abundance block was highly concordant between cohorts (**Figure 6b**; **Supplementary Table 19b**): over the entries called in either cohort of a pair, the median Spearman $\rho$ across the six cohort pairs was 0.80 in NR (range 0.67–0.93) and 0.81 in RE (0.68–0.92), with 96% sign agreement. In contrast, the few co-regulation and mixed calls were not concordant between cohorts (median $\rho = 0.03$ and 0.15 in NR), as expected for calls near the significance threshold of each cohort.

Since each cohort yielded few calls in the abundance-free blocks, these calls rarely replicated (**Figure 6c**; **Supplementary Table 19c, d**). Only two co-regulation entries were called in two cohorts, both CXCL8 → ACKR1 into endothelial cells in NR, from monocytes and from cycling myeloid cells ($< 0.01$ expected by chance), and no mixed entry replicated. In contrast, 420 and 318 abundance entries replicated in NR and RE (1.6 and 1.0 expected). We therefore combined the recalibrated statistics of the four cohorts by Stouffer’s method (see **Methods**) (12, 13), which gave 31 and 26 significant co-regulation entries in NR and RE, respectively (FDR $< 0.05$, $|\text{mean } \rho| \geq 0.01$, same sign in $\geq 3$ cohorts; **Supplementary Figure S8**; **Supplementary Table 19e**).

#### 4.3 Pathway-level quadrants

At the pathway level, where each pathway is tested against a competitive null of random LR gene-pair sets (91 pathways, 443 gene pairs and 33,493 entries per response group; CD8B2 excluded), CCL signaling was co-regulated and co-abundant in both groups (Q1; competitive $Z = 13.3$ and 5.5 in NR, and 14.7 and 10.1 in RE, for co-regulation and abundance, respectively), whereas FGF and WNT were co-regulated but mutually exclusive (Q4; e.g. FGF, $Z = 11.9$ and $-10.7$ in NR, and 15.4 and $-7.2$ in RE; **Supplementary Figure S9a**; **Supplementary Table 20a**). CXCL and MHC-I reached Q1 in RE only (MHC-I, $Z = 2.6$ and 2.4). Between groups, the largest pathway-level difference was the loss of XCL1/2 → XCR1 co-abundance in NR ($\Delta\rho = -0.079$, $Z = -18.4$; 4 of 4 cohorts), in line with the triplet-level result (**Figure 6f**), followed by lower abundance coupling of CCL ($\Delta\rho = -0.0018$, $Z = -9.0$; 4 of 4 cohorts) and higher co-regulation and abundance coupling of WNT in NR ($Z = 8.6$ and 7.1; **Supplementary Table 20b**). At the triplet level, 138 of the 363 triplets significant in either group differed with the same sign on both blocks in at least three of four cohorts (**Supplementary Figure S9b**; **Supplementary Table 20d**). We note that these $Z$ values compare effect sizes against random gene-pair sets and do not test the response labels.

#### 4.4 Leave-one-cohort-out analysis and an independent cohort for the response-associated differences

To assess the robustness of the two nominally significant differences, we repeated the label permutation test after leaving out each cohort in turn (**Supplementary Table 21b**). For the abundance coupling of XCL1/2 → XCR1 from cycling T cells into cDC1, the difference was negative in every subset ($\Delta\rho = -0.259$, $-0.192$, $-0.238$ and $-0.133$ without Liu, Riaz, Gide anti-PD-1 and Gide combination, respectively), with $p = 0.040$, 0.13, 0.039 and 0.069. Hence, the signal relied most on the Riaz cohort, the only cohort in which the difference was significant on its own ($p = 0.013$; **Supplementary Table 21a**). For MHC-I → CD8 co-regulation from tumor cells into cycling T cells, the difference was stable ($\Delta\rho = 0.046$–$0.047$; $p = 0.050$, 0.050, 0.068 and 0.044).

We then tested both triplets in an independent pre-treatment cohort (13 NR and 14 RE; **Supplementary Table 21c**) (14). The XCL1/2 → XCR1 abundance coupling was again confined to RE ($\rho = 0.208$ vs 0.008 in NR; $\Delta\rho = -0.200$), and MHC-I → CD8 co-regulation was again higher in NR ($\rho = 0.117$ vs 0.014; $\Delta\rho = 0.103$), but neither difference was significant with 27 samples ($p = 0.41$ and 0.12, respectively). In summary, the direction and size of both differences were reproduced, whereas their significance was not, as expected from the power of CID on deconvolved bulk at these sample sizes (**Section 1.4**).

#### 4.5 MHC-I → CD8 co-regulation is interferon-coupled and present in both response groups

In the four-cohort combination, 11 of the 31 significant co-regulation entries of NR were MHC-I (HLA-B) → CD8A/CD8B into cycling T cells or TOX+ CD8+ T cells, from tumor cells (HLA-B → CD8A, $Z = 3.3$; HLA-B → CD8B, $Z = 3.1$), CAFs, cycling myeloid cells, monocytes, MDM and cycling T cells, and none was significant in RE ($Z = 0.8$–$2.0$ from tumor cells into cycling T cells; **Supplementary Figure S10a, c**). Since a call in one group only is not a test of the difference, we examined this signal by four checks (see **Methods, Direct test of response differences**). Firstly, the per-cell MHC-I expression of tumor cells varied more across NR than RE tumors (absolute deviation in RE = 0.65 and 0.67 of that in NR for HLA-B and HLA-F; Brown-Forsythe $p$ = 8.3E-4 and 3.5E-3), whereas CD8A and CD8B per cycling T cell did not ($p = 0.58$ and 0.87). Accordingly, the scale-free correlation between HLA-B per tumor cell and CD8A per cycling T cell differed less than $\rho$ ($r = 0.43$, 0.56, 0.41 and 0.61 in NR vs 0.42, 0.44, $-0.15$ and 0.36 in RE for Liu, Riaz, Gide anti-PD-1 and Gide combination, respectively). Secondly, the permutation of response labels supported a modest difference from tumor cells into cycling T cells (mean $\Delta\rho = 0.049$ over HLA-A/B/C/E/F × CD8A/CD8B, $p = 0.034$; NR > RE in all four cohorts for 9 of 10 gene pairs), where these pairs ranked in the top 1–4% of the 764 LR gene pairs by NR − RE, but not into TOX+ CD8+ T cells ($p = 0.27$) or from the other five senders ($p = 0.29$). Thirdly, IFNG per cycling T cell tracked HLA-B per tumor cell equally in both groups ($r = 0.49$, 0.58, 0.28 and 0.61 in NR vs 0.64, 0.42, 0.53 and 0.34 in RE; Stouffer $Z = 5.5$ and 5.4). Further, adjusting for a bulk interferon score of 12 interferon-stimulated genes reduced the HLA-B × CD8A coupling from $Z = 4.1$ to 1.6 in NR and from 1.6 to $-0.7$ in RE (Riaz and both Gide cohorts), although the score no longer absorbed the coupling once cell type composition was removed from it ($Z = 3.9$ in NR). Finally, the sender was not resolved: the per-cell HLA-B expression of the six senders was correlated across samples (median $r = 0.70$–$0.87$ per cohort and group), and tumor cells added nothing once the other senders were accounted for (partial $Z = -1.1$ in NR and $-1.2$ in RE), whereas the reverse held ($Z = 3.0$ and $2.4$). Summed over all cell types, per-cell HLA-B was coupled with CD8A per cycling T cell in both groups ($Z = 6.1$ in NR and $3.5$ in RE). The Z values of these checks are nominal and not recalibrated against the empirical null. On the other hand, PD-1 ligand co-regulation into cycling T cells was not associated with response: CD274 → PDCD1 from cycling myeloid cells and PDCD1LG2 → PDCD1 from CAFs were not significant in any cohort or in the combined analysis (**Supplementary Figure S10a**). In summary, MHC-I → CD8 co-regulation reflects an interferon-γ-coupled MHC-I program that is present in both response groups and shared by all respective sender cell types. It is modestly stronger in NR, in part because NR tumors are more heterogeneous in MHC-I expression per tumor cell.

#### 4.6 The two halves of the mixed block show no response-specific recruitment

Since the mixed block pools both directions, we split it into its two halves (see **Methods, Mixed-block halves**). The sender half ($M_{send}$) couples sender abundance with per-cell receptor expression in the receiver, and the receiver half ($M_{recv}$) couples per-cell ligand expression in the sender with receiver abundance, i.e. a recruitment-like signal. For each half, we combined the recalibrated statistics of the four cohorts by Stouffer’s method over a focused set of T cell recruitment and cross-priming axes (**Supplementary Figure S10b**; **Supplementary Table 22a, b**). For tumor MHC-I → CD8, $M_{send}$ was negative in both groups ($Z = -0.7$ to $-1.7$), whereas $M_{recv}$ was positive: per-cell MHC-I in tumor cells rose with the abundance of TOX+ CD8+ T cells ($Z = 2.5$, $2.0$ and $1.6$ for HLA-F, HLA-B and HLA-C → CD8A in NR, and 1.1–2.1 in RE; HLA-F, $FDR = 0.08$ in NR) and of cycling T cells (Z = 0.5–1.9), consistent with interferon-driven MHC-I in T cell-inflamed tumors of both groups. For CXCL9, CXCL10 and CXCL11 → CXCR3 from myeloid cells into cycling T cells, $M_{recv}$ was positive in RE (Z = 1.0–1.8 from cycling myeloid cells and 1.4–1.5 from monocytes) but not in NR ($-1.8$ to $-0.2$). However, none was significant ($FDR \geq 0.39$), indicating that per-cell ligand expression of these myeloid cells tracked cycling T cell abundance in general in responders, without a specific signal for CXCR3 ligands. Consistently, when the samplewise contributions were standardized within each cohort and pooled, chemokine expression per cycling myeloid cell rose with cycling T cell abundance in RE (Spearman $\rho = 0.36$, $0.34$ and $0.25$ for CXCL9, CXCL10 and CXCL11; $n = 109$) but not in NR ($-0.06$ to $0.05$; $n = 133$; **Supplementary Table 22c, d**), an exploratory association that is not calibrated against the empirical null. In summary, the two halves pointed in the expected directions, but none of these couplings exceeded that of the other LR pairs between the same cell states.

#### 4.7 Cell type networks per signaling pathway

To summarize CID at signaling pathway level, we aggregated the LR calls of the four-cohort combination ($FDR < 0.05$, $|\text{mean } \rho| \geq 0.01$) into three directed sender → receiver networks per CellChatDB pathway: an abundance network, a co-regulatory network, and a recruitment network built from the receiver half of the mixed block (see **Methods, Cell type networks**). Abundance networks were the largest, covering 71 and 72 pathways with 520 and 442 edges in NR and RE, compared with 8 and 4 pathways (21 and 7 edges) for co-regulation and 14 and 16 pathways (29 and 44 edges) for recruitment (**Supplementary Figure S11**; **Supplementary**

**Table 23**). The CXCL networks were dominated by abundance, led by CXCL12 → ACKR3 within CAFs ($\Sigma\rho = 0.46$ and 0.45 in NR and RE), and CXCR3 ligands formed no recruitment edge into cycling T cells in either group (**Figure 6g**). In the MHC-I pathway, co-regulatory edges were called in NR only and converged on cycling T cells from tumor cells ($\Sigma\rho = 0.14$, HLA-B → CD8A and CD8B), cycling T cells, CAFs, cycling myeloid cells, monocytes and MDM (**Figure 6h**). As shown in **Section 4.5**, this reflects a stronger coupling in NR that crosses the calling threshold, and not its absence in RE. The recruitment network pointed from tumor cells into MDM, monocytes and FTL+ MDM through HLA-F → LILRB1 in NR ($\Sigma\rho = 0.05$, 0.05 and 0.03), and into MDM in RE (0.05). The edges specific to one response group, and their consistency across cohorts, are described in the main text (**Figure 6g, h**). These networks are provided in the CID package (cid_networks(), plot_cid_networks()).

### Supplementary Tables

**Supplementary Tables 2, 9 and 11–23** are provided as Excel workbooks, one per table. Each workbook opens with a README sheet giving the caption, the list of data sheets and a definition of every column; values are unrounded. Sheets are named by the table number and a letter: sheet S9a is the first data sheet of Supplementary Table 9, and “Supplementary Table 9a” in the text refers to the same sheet.

**Supplementary Table 1 | Notation used in the Methods.**

| Symbol | Meaning |
| --- | --- |
| $i = 1, …, n$ | Samples |
| $g, h$ | genes; in LR analysis, $g$ is the ligand and $h$ the receptor |
| $k, l = 1, …, K$ | cell types (or cell states) |
| $c_{ig}$ | raw read count |
| $\ell_i, N_i$ | library size, and effective library size after TMM normalization |
| $y_{ig}$ | bulk expression in counts per million (CPM) |
| $b_{ig}$ | log2 bulk expression with a library size-scaled prior count |
| $T_{ig} = 2^{b_{ig}}$ | bulk expression on the linear scale, prior included |
| $Z_{ikg} \geq 0$ | expression of gene $g$ attributed to cell type $k$ in sample $i$ (CPM), with $\Sigma_k Z_{ikg} = y_{ig}$ |
| $\eta_{ig} = T_{ig} - \Sigma_k Z_{ikg}$ | the prior count and any deconvolution mismatch, treated as component $K + 1$ |
| $w_{ik}$ | mRNA fraction of cell type $k$ in sample $i$, with $\Sigma_k w_{ik} = 1$ |
| $x_{ikg} = Z_{ikg} / w_{ik}$ | per-cell expression of gene $g$ in cell type $k$ (CPM within cell type $k$) |

**Supplementary Table 2 | Share-scaled vs CPM-closed abundance in the Liu cohort.** Significant entries per block and response group with the earlier share-scaled abundance (mRNA fractions that sum to one over the cell types of a sample) and the CPM-closed abundance used throughout, their overlap and the correlation of effect sizes between the two runs.

**Supplementary Table 3 | The three blocks of a CID entry.**

| Block | Source of covariance | Example |
| --- | --- | --- |
| **A, abundance** | both genes vary through the amount of their cell types | two T-cell genes co-varying with infiltration |
| **E, co-regulation** | per-cell expression of both genes varies together (i.e. the abundance-marginalized CID) | genes co-regulated within myeloid cells |
| **M, mixed** | per-cell expression of one gene varies with the abundance of another cell type | a tumor ligand rising with T-cell influx (recruitment-like) |

**Supplementary Table 4 | Fixed expression levels of the planted genes in the generative simulation.** $S_{kg}$, base expression level of gene $g$ per cell of cell type $k$ (the cell type profile; see **Supplementary Methods, Simulation framework**). Tu, tumor cells; Tc, T cells; My, myeloid cells.

| Gene | Level $S_{kg}$ in its own cell type | Level $S_{kg}$ in the other cell types |
| --- | --- | --- |
| **A1, A2** | Tc: 3,000 and 2,500 | 2 |
| **R** | Tc: 2,000 | 2 |

| Gene | Level $S_{kg}$ in its own cell type | Level $S_{kg}$ in the other cell types |
|---|---|---|
| **B1, B2** | My: 1,500 and 1,200 | 20 |
| **L** | Tu: 800 | 2 |

#### Supplementary Table 5 | Expected CID blocks for the planted gene pairs.

| Pair | Source of covariance | Target entry | Expected blocks |
|---|---|---|---|
| A1–A2 | Tc abundance only | Tc × Tc | A; none in E, M or P |
| B1–B2 | $f_i$ acting on per-cell expression in My | My × My | E and P; also A, since both genes are My-specific |
| L–R | $r_i$, coupling per-cell L expression in Tu with Tc abundance | Tu → Tc | M; none in E or P |
| background pairs | none | any | none in E, M or P; A can be significant through shared composition |

#### Supplementary Table 6 | Recovery of the planted gene pairs at default settings (n = 120; correlation scale; BH-adjusted p from 1,000 permutations).

| Pair | Recovered |
|---|---|
| A1–A2 | A (Tc × Tc) = 0.98, FDR = 0.002; E = 0.00, FDR = 0.94; P not significant |
| B1–B2 | E (My × My) = 0.37, FDR = 0.016; A = 0.94, FDR = 0.002; P significant, FDR = 0.016 |
| L–R | M (Tu → Tc) = 0.86, FDR = 0.008; E and P not significant |
| background pair | E and P not significant; A significant (shared composition) |

#### Supplementary Table 7 | Detection of the planted signals by per-cell expression noise (50 datasets per level, n = 120).

| $\sigma_x$ | A (A1–A2) | E (B1–B2) | P (B1–B2) | M (L–R) |
|---|---|---|---|---|
| 0.1 | 100% | 100% | 100% | 100% |
| 0.5 | 100% | 100% | 70% | 100% |
| 0.75 | 100% | 52% | 6% | 100% |
| 1 | 100% | 14% | 0% | 90% |
| 1.5 | 100% | 0% | 0% | 52% |
| 3 | 100% | 0% | 0% | 8% |

#### Supplementary Table 8 | Null false-positive rates of the studentized normal approximation by sample size (250 random background gene pairs per sample size).

| n | α | E (co-regulation) | M (mixed) | P (Pearson) |
|---|---|---|---|---|
| 25 | 0.05 | 0.064 | 0.062 | 0.050 |
| 25 | 0.01 | 0.012 | 0.011 | 0.009 |
| 50 | 0.05 | 0.055 | 0.056 | 0.049 |
| 50 | 0.01 | 0.011 | 0.008 | 0.006 |

**Supplementary Table 9 | Power of CID by sample size.** Detection at the designed entry, discovery over all candidates, null false-positive rates (nominal and empirical null) and AUROC by input and sample size, as means over replicates, for the original (sheet S9a; **Supplementary Figure S6**) and extended scMultiSim designs (sheet S9b); and the accuracy of MuSiC cell fractions against the true fractions (sheet S9c).

**Supplementary Table 10 | Response groups of the four ICB cohorts.**

| Cohort | Therapy | Response definition | NR | RE |
|---|---|---|---|---|
| Liu et al. (15) | anti-PD-1 | RECIST (CR/PR vs SD/PD) | 72 | 47 |
| Riaz et al. (16) | nivolumab | PFS ≥ 6 months | 32 | 18 |
| Gide et al. (17) | anti-PD-1 | PFS ≥ 6 months | 19 | 22 |
| Gide et al. (17) | anti-PD-1 + anti-CTLA-4 | PFS ≥ 6 months | 10 | 22 |

**Supplementary Table 11 | Rebuilt vs deposited raw counts in the Riaz cohort.** Per-gene agreement of TMM log2 CPM between rebuilt and raw counts for 15,406 expressed genes (sheet S11a), agreement of CID calls per block (sheet S11b), and effect sizes for every entry called in either run (sheet S11c; **Supplementary Figure S7**).

**Supplementary Table 12 | Spatial validation of the recruitment-like block.** Tiles, median tile depth, mean deconvolved tumor and MDM shares, cell states tested, cross-cell type $M_{recv}$ calls and evaluable called and uncalled axes for each of the 12 Slide-seqV2 sections (sheet S12a; **Figure 5c**); $M_{recv}$ calls of every section with $\rho$, adjusted $p$ and the signed bead-level $z$ of the sender → receiver class at 25, 50, 100 and 200 µm (sheet S12b; **Figure 5b, e**); and AUROC of called and abundance-only axes against uncalled axes per section, radius and cross-replicate set, with permutation $p$ (sheet S12c; **Figure 5b, d**).

**Supplementary Table 13 | CID on simulated bulk RNA-seq.** Effect sizes and calls for the three planted gene pairs ($n = 120$ samples), null false-positive rates of the plain and studentized tests, and the noise sweep over per-cell expression noise and profile spread (10 levels, 50 datasets per level). Sheet S13a, planted pairs (**Figure 2a**); sheet S13b, null calibration (**Figure 2b**); sheet S13c, noise sweep (**Figure 2c, d**).

**Supplementary Table 14 | Validation of CID on scMultiSim tissues.** Composition of the 80 simulated tissues of cohort 1, detection and localization of the designed signals by block (ground-truth proportions, InstaPrism and MuSiC; 5 cohorts × 80 tissues), null false-positive rates by deconvolution and abundance scaling, AUROC of TF80 → target edges against null pairs, and the empirical-null recalibration of the co-regulation and mixed blocks (null parameters, null false-positive rates and calls at the designed entries, nominal and recalibrated). Sheets S14a–S14g (**Figure 3**; **Supplementary Figure S4c**).

**Supplementary Table 15 | Comparative evaluation of ligand-receptor calls on scMultiSim tissues.** CID (mixed block) compared with a LIRICS-style median-activity call, the Spearman correlation of deconvolved profiles and the bulk Pearson correlation on the same cell type-specific expression (original and extended designs, 5 cohorts × 80 tissues each): AUROC, detection and null false-positive rates per design, cell type-specific expression and normalization; detection per planted pair; mixed-block null false-positive rates by entry; and p-values of every method at each designed entry. Sheets S15a–S15d (**Figure 3g–i**; **Supplementary Figure S4**).

**Supplementary Table 16 | CID networks of primary melanoma.** Network sizes per cohort and network (sheet S16a); DepMap associations per network, summarized (sheet S16b) and per cell line (sheet S16c); LINCS A375 shRNA neighborhood enrichment per network and signature direction (sheet S16d); MSigDB C8 enrichment of within-cell type networks per signature family (sheet S16e); and size-matched random gene set controls (sheet S16f) (**Figure 4**).

**Supplementary Table 17 | Melanoma ICB cohorts, samples and response groups.** The four pre-treatment melanoma ICB cohorts, with treatment, expression input and response definition (sheet S17a); the 242 samples and their response group (sheet S17b); and significant LR entries per block, cohort and response group over the 764 common gene pairs, with the co-regulation and mixed blocks recalibrated against the empirical null (sheet S17c; **Figure 6a**).

**Supplementary Table 18 | Ligand-receptor interactions tested.** The 1,350 CellChatDB interactions tested in every cohort, with the number of ligand × receptor-subunit gene pairs per interaction and the number testable in all four cohorts (sheet S18a); and the 764 common gene pairs used for cross-cohort comparison (sheet S18b).

**Supplementary Table 19 | Cross-cohort CID results.** Effect sizes ($\rho$) and calls per block in each cohort and response group for the 1,160 common entries called in at least one block, cohort and group (sheet S19a); concordance between cohort pairs (sheet S19b; **Figure 6b**); replication against chance (sheet S19c; **Figure 6c**); entries called in $\geq 2$ cohorts (sheet S19d); and entries significant in the Stouffer combination of the recalibrated statistics over the four cohorts in the co-regulation block, the mixed block or either of its halves (FDR $< 0.05$, $|\text{mean } \rho| \geq 0.01$, same sign in $\geq 3$ cohorts; sheet S19e; **Supplementary Figures S8 and S10c**).

**Supplementary Table 20 | Abundance × co-regulation quadrants of LR signaling in the ICB cohorts.** Co-regulation and abundance effects of the four cohorts combined by Stouffer’s method, per pathway and per pathway × sender → receiver (cross-cell type entries, both genes in $\geq 5\%$ of reference cells, CD8B2 excluded): effects, $Z$, $q$ and quadrant per response group; NR − RE differences with per-cohort sign agreement; significant edges per quadrant; and edge-level differences. Sheets S20a–S20d (**Figure 6d, e** and **Supplementary Figure S9**).

**Supplementary Table 21 | Label permutation test of response differences.** NR − RE differences of the co-regulation and abundance blocks for the seven candidate pathway × sender → receiver triplets in the four ICB cohorts, with per-cohort values, Stouffer $Z$, permutation $p$ (5,000 permutations of response labels within each cohort) and BH $q$ over the 14 tests (sheet S21a; **Figure 6f**); the same test after leaving out each cohort in turn (sheet S21b); and in the independent cohort of Hugo et al. (14) (sheet S21c).

**Supplementary Table 22 | Recruitment-like coupling.** Sender and receiver halves of the mixed block for MHC-I → CD8, CXCR3 chemokine, XCL1/2 → XCR1 and IFNG → IFNGR axes, per cohort (sheet S22a) and combined by Stouffer’s method (sheet S22b; **Supplementary Figure S10b**); per-sample LMDI contributions and exploratory Spearman correlations for CXCL9/10/11 → CXCR3 into cycling T cells, pooled and per cohort (sheets S22c, d).

**Supplementary Table 23 | Cell type networks per signaling pathway.** Abundance, co-regulatory and recruitment networks built from the four ICB cohorts combined by Stouffer’s method (co-regulation and recruitment on the recalibrated statistics): edges, interaction calls and strength per pathway, network and response group (sheet S23a; **Supplementary Figure S11**), and the sender → receiver edges of the CXCL and MHC-I networks (sheet S23b; **Figure 6g, h**).

**Supplementary Table 24 | Runtime and memory of CID.** TCGA primary melanoma inputs, single thread (2.1 GHz Intel Xeon). Per-gene contributions: LMDI decomposition into abundance, co-regulation and size factor contributions for $G$ genes. Pair entries: all $K \times K$ entries of the $A$, $E$ and $M$ blocks with studentized statistics for $P$ random gene pairs. Memory is the in-memory size of the per-gene contributions and of the pair entry table (see **Methods, Computational complexity**).

| Varied | Samples (n) | Genes (G) | Cell types (K) | Gene pairs (P) | Per-gene contributions (s) | Pair entries (s) | Contributions memory (MB) | Entry table memory (MB) |
|---|---|---|---|---|---|---|---|---|
| Gene pairs | 103 | 2,000 | 7 | 2,499 | 1.8 | 2.2 | 35 | 17 |
| Gene pairs | 103 | 2,000 | 7 | 4,998 | 2.0 | 3.1 | 35 | 33 |
| Gene pairs | 103 | 2,000 | 7 | 9,997 | 1.8 | 7.7 | 35 | 66 |
| Gene pairs | 103 | 2,000 | 7 | 19,990 | 1.7 | 15.7 | 35 | 131 |
| Gene pairs | 103 | 2,000 | 7 | 39,980 | 1.7 | 32.7 | 35 | 262 |
| Samples | 25 | 2,000 | 7 | 9,998 | 1.3 | 1.9 | 9 | 66 |
| Samples | 50 | 2,000 | 7 | 9,997 | 1.5 | 3.2 | 17 | 66 |
| Samples | 103 | 2,000 | 7 | 9,994 | 1.9 | 6.3 | 35 | 66 |
| Genes | 103 | 1,000 | 7 | 2,498 | 0.8 | 1.7 | 18 | 16 |
| Genes | 103 | 4,000 | 7 | 2,499 | 3.5 | 1.9 | 70 | 17 |
| Genes | 103 | 8,000 | 7 | 2,500 | 7.0 | 1.8 | 140 | 17 |
| Cell types | 103 | 2,000 | 24 | 2,499 | 4.4 | 17.7 | 115 | 192 |

### Supplementary Figures

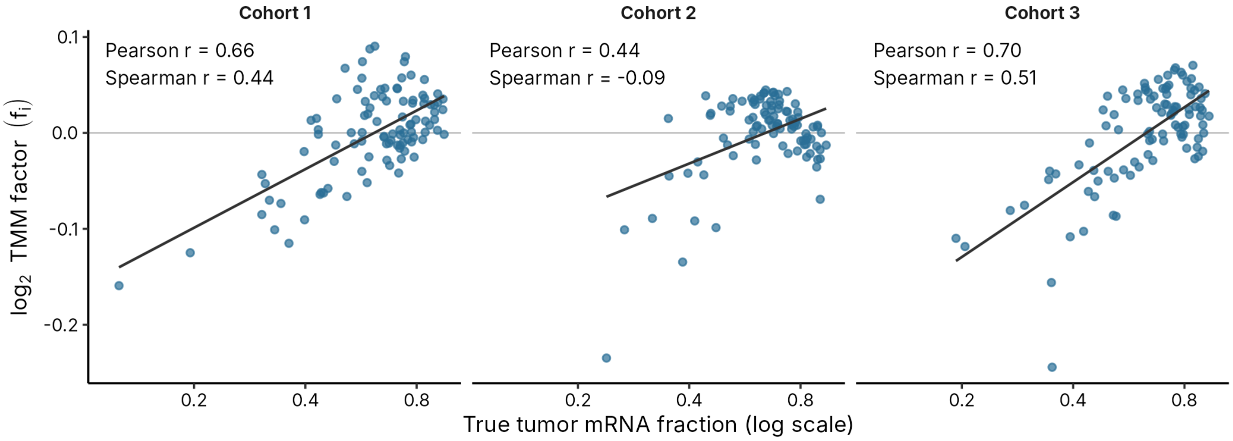

**Supplementary Figure S1 | TMM normalization factors and tumor fraction in the real-gene pseudobulk benchmark.** log2 TMM factor of each sample against its true tumor mRNA fraction (log scale) in the three pseudobulk cohorts of the deconvolution benchmark (n = 100 samples each). Lines are least-squares fits. Pearson r is computed between the log TMM factor and the log tumor mRNA fraction, and Spearman r between their ranks. The correlation is carried mainly by the samples of low tumor fraction.

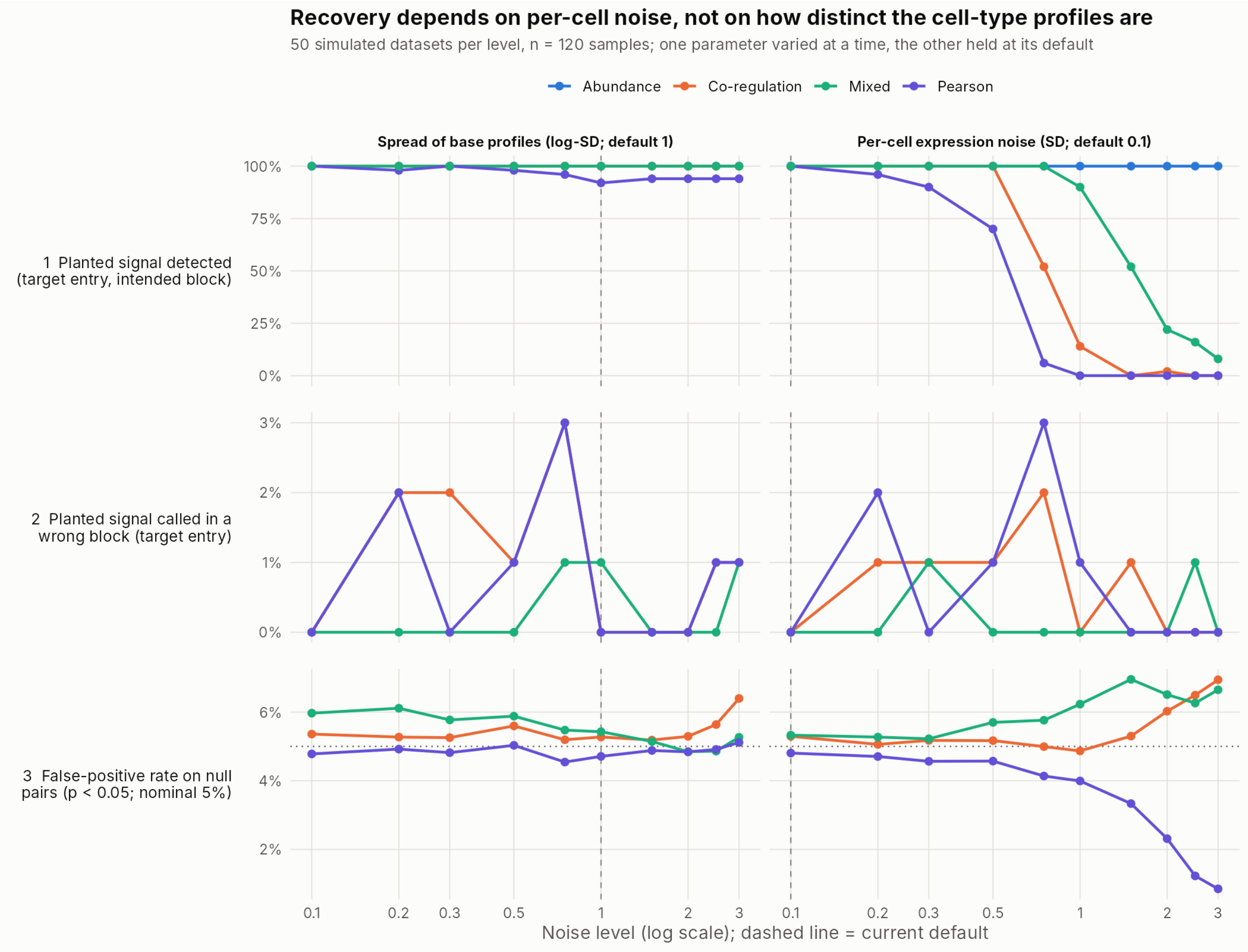

**Supplementary Figure S2 | Sensitivity of CID to profile distinctness and per-cell noise.** Generative simulation ($n = 120$ samples; 50 datasets per level), with the spread of the base cell type profiles (left) or the per-cell expression noise (right) varied from 0.1 to 3 while the other was held at its default (dashed vertical line). Top, planted signals detected at their designed entry and block. Middle, planted signals called in a block other than the designed one. Bottom, null false-positive rate ($p < 0.05$; dotted line = 5%). Source data in **Supplementary Table 13c**.

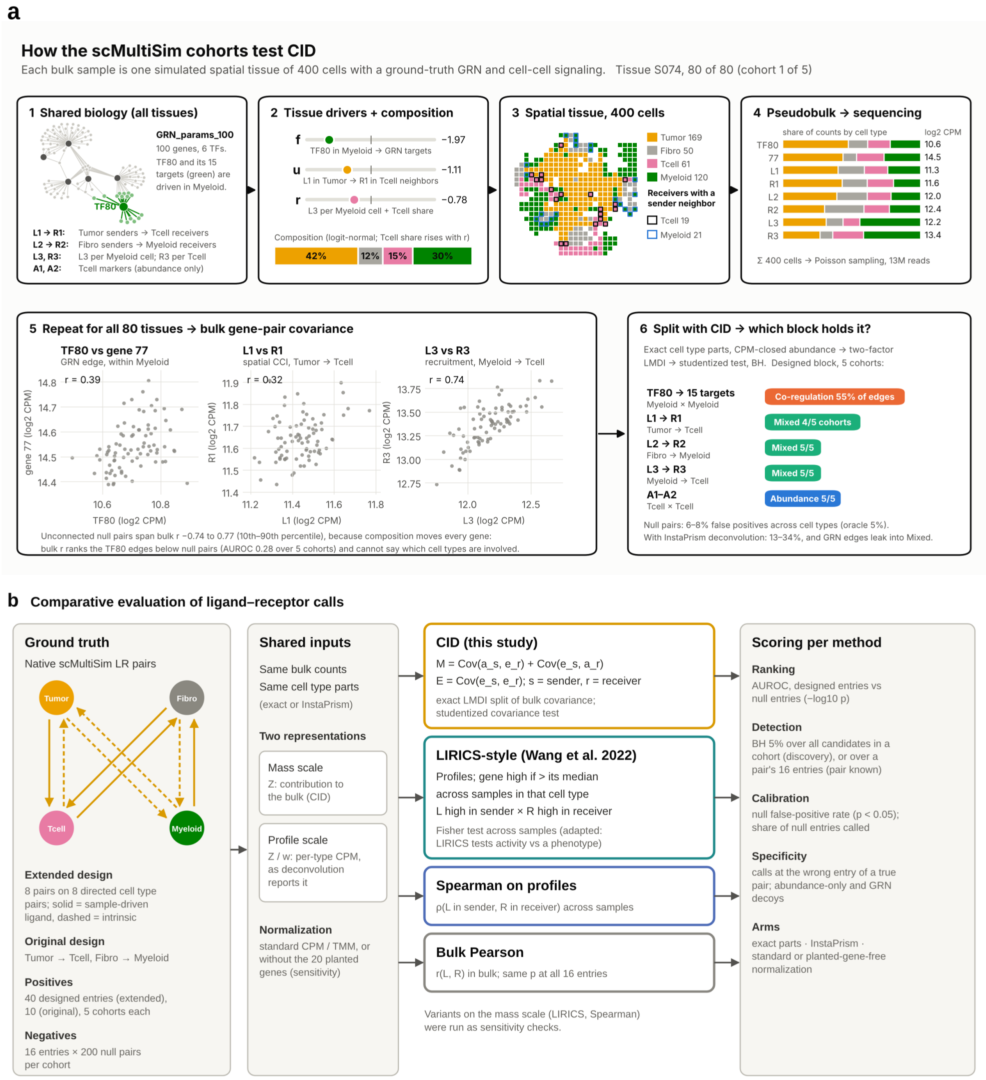

**Supplementary Figure S3 | Workflow of the scMultiSim validation and the comparative evaluation of LR calls.** (a) The scMultiSim validation. Every tissue shares one GRN and two LR pairs (1). Each tissue draws its own drivers and composition (2), from which scMultiSim simulates 400 cells on a spatial grid, where receivers respond to sender neighbors (3). Cells are summed by type and sequenced (4). Across 80 tissues, the planted gene pairs co-vary in bulk (5), and CID assigns each mechanism to its designed block (6); panels 1–5 show cohort 1. (b) The comparative evaluation. The extended design carries eight native LR pairs on eight directed cell type pairs (solid = sample-driven ligand, dashed = intrinsic). CID, a LIRICS-style median-activity call, the Spearman correlation of deconvolved profiles and the bulk Pearson correlation are applied to the same bulk counts and cell type-specific expression, and each is scored at the designed sender → receiver entries against 16 entries × 200 null gene pairs per cohort.

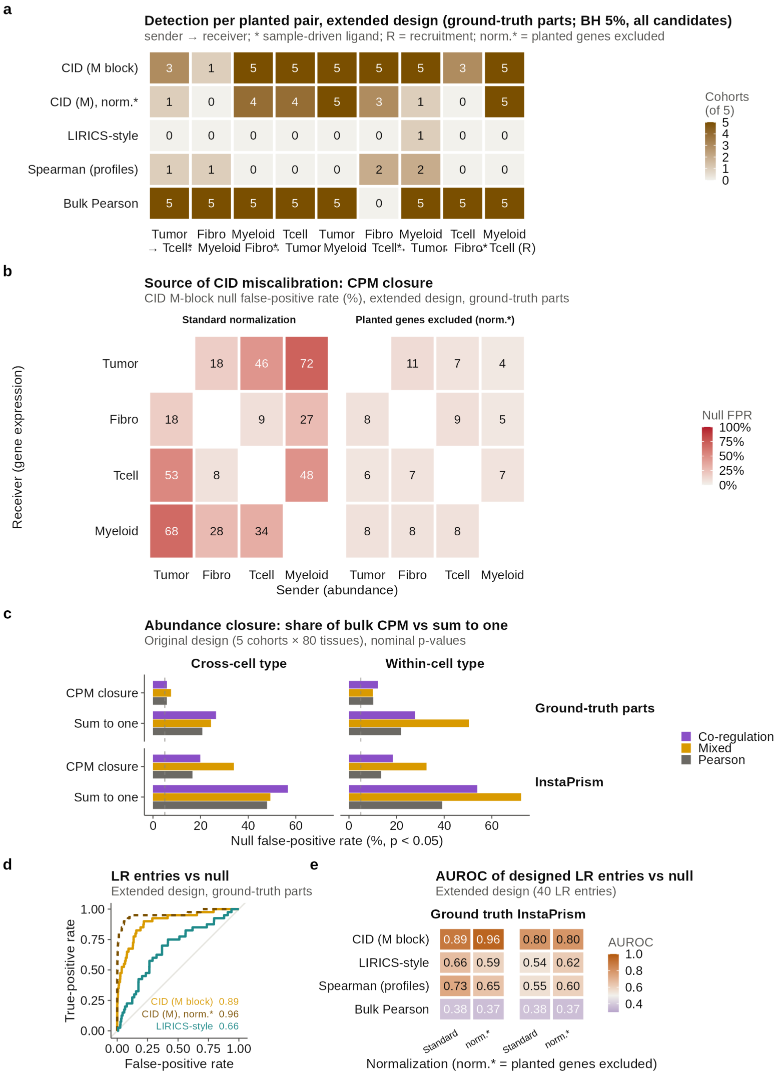

**Supplementary Figure S4 | Detection per planted LR pair and the source of CID miscalibration in the extended scMultiSim design, and the choice of abundance closure.** (a) Cohorts (of 5) in which each planted pair was detected at its designed entry (ground-truth proportions, BH-adjusted $p < 0.05$ over all candidates); sender → receiver, * sample-driven ligand, R = recruitment; norm.* = library size, TMM and abundance closure computed without the planted genes. (b) CID mixed-block null false-positive rate (%) by sender (abundance) × receiver (gene expression), with standard normalization and with the planted genes excluded (ground-truth proportions). (c) Null false-positive rates ($p < 0.05$) of the co-regulation, mixed and Pearson blocks with abundance closed on each cell type's share of bulk CPM (CPM closure) or rescaled to sum to one, for ground-truth proportions and InstaPrism (original design, 5 cohorts × 80 tissues, nominal p-values); dashed line = 5%. (d) ROC curves of 40 designed LR entries against 16,000 null entries (extended design, ground-truth proportions) for the CID mixed block with standard normalization (solid) and with the planted genes excluded (norm.*, dashed), and for the LIRICS-style call, with AUROC. (e) AUROC of designed LR entries by normalization for each method (extended design; ground-truth proportions and InstaPrism). Source data in **Supplementary Tables 14 and 15**.

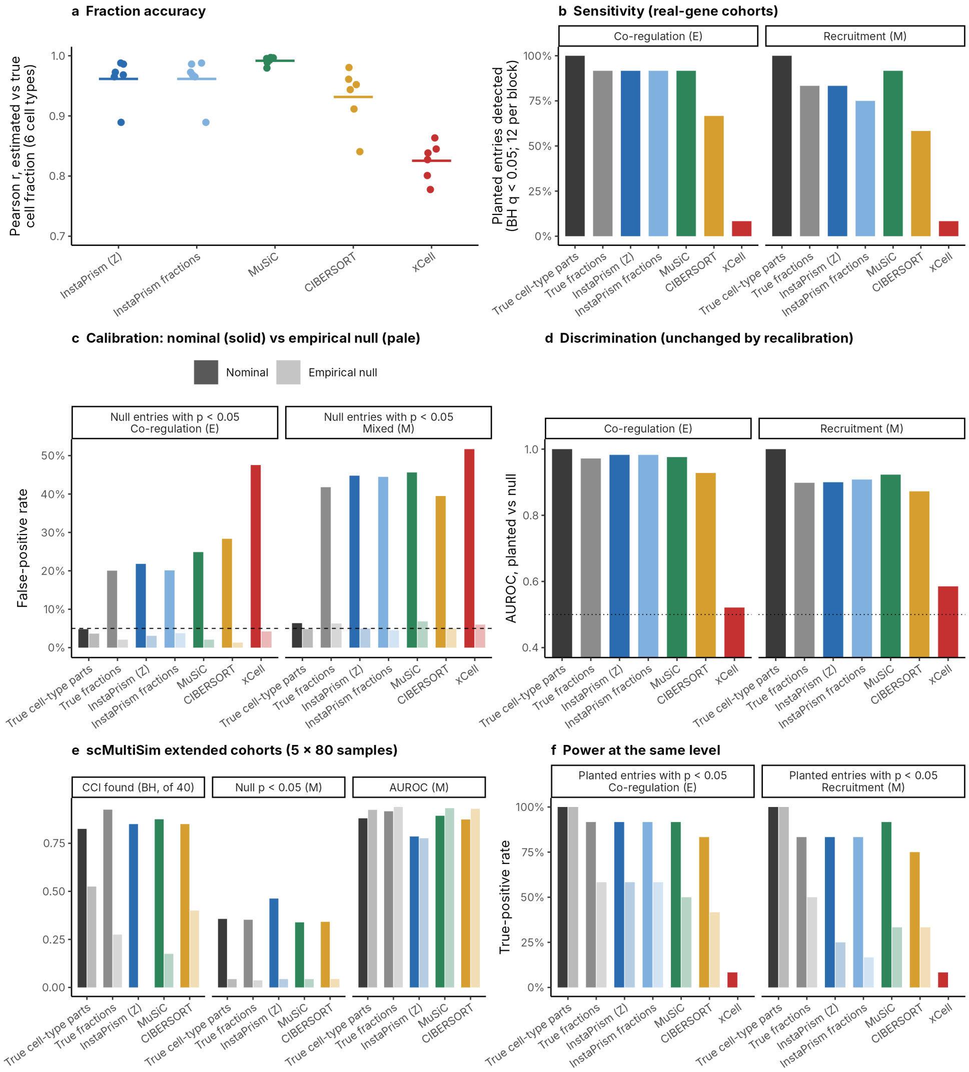

**Supplementary Figure S5 | Deconvolution methods and empirical-null recalibration.** Real-gene pseudobulk cohorts built from Biermann et al. (6) melanoma cells (three cohorts of 100 samples; a–d, f) and the extended scMultiSim cohorts (five of 80 samples; e). (a) Pearson $r$ between estimated and true cell fractions for each of six cell types (dots; bar = mean). (b) Planted co-regulation (E) and recruitment (M) entries detected at BH $q < 0.05$ (12 per block). (c) Null entries with $p < 0.05$ with nominal (solid) and empirical-null (pale) p-values; dashed line = 5%. (d) AUROC of planted against null entries. (e) scMultiSim native LR entries detected at BH $q < 0.05$ (of 40), null false-positive rate and AUROC of the mixed block, nominal (solid) and empirical null (pale). (f) Planted entries with $p < 0.05$, nominal (solid) and empirical null (pale). True cell type proportions, CID on the simulated per-cell type counts; true fractions, the simulated fractions with reference profiles; InstaPrism (Z), InstaPrism's samplewise cell type-specific expression; other arms, the method's fractions with reference profiles. CIBERSORT was re-implemented (see **Methods**); xCell enrichment scores were rescaled to sum to one.

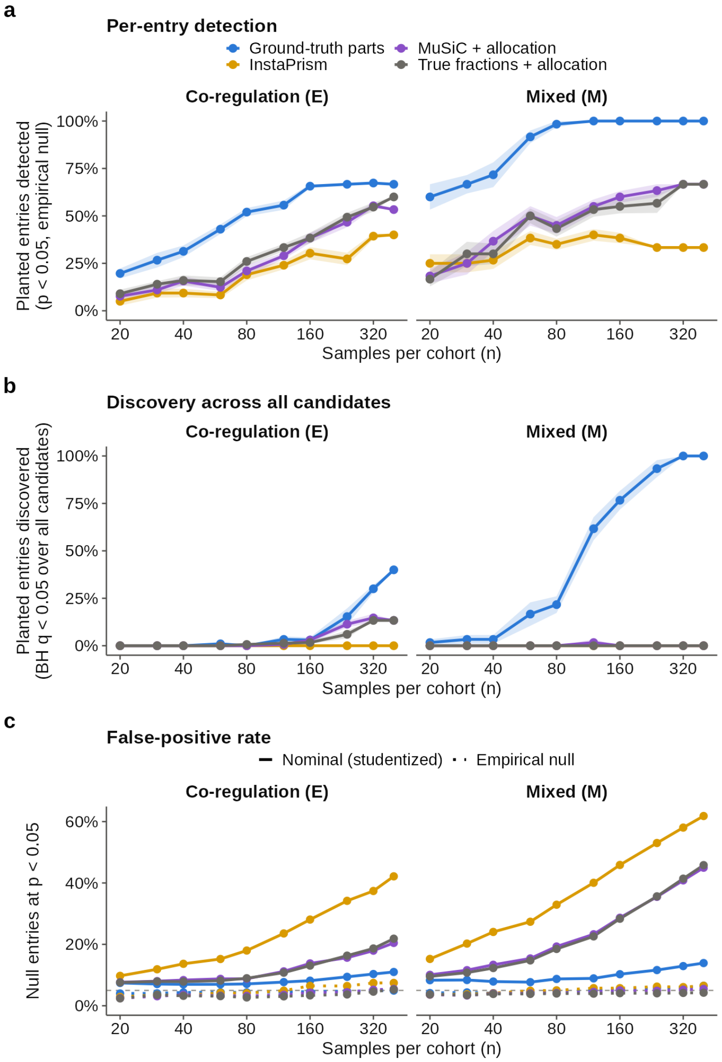

**Supplementary Figure S6 | Power of CID by sample size.** Subsamples of n tissues from the pooled scMultiSim cohorts of the original design (5 cohorts × 80 tissues; 20 replicates for $n = 20–160$, 10 for $n = 240$ and 320, one at $n = 400$), scored with the ground-truth cell type proportions, InstaPrism (Z), and the bulk allocated by the MuSiC or the true cell fractions with the reference profiles. Left, co-regulation (E; 15 TF80 → target edges at Myeloid × Myeloid); right, mixed block (M; two CCIs and one recruitment at their designed sender → receiver entries). (a) Planted entries with empirical-null $p < 0.05$ at their designed entry. (b) Planted entries discovered at BH $q < 0.05$ over all candidate entries of the block. (c) Null entries (200 pairs) with $p < 0.05$, nominal (solid) and empirical null (dotted); dashed line = 5%. Lines, mean over replicates; bands, ± SE. Source data in **Supplementary Table 9**.

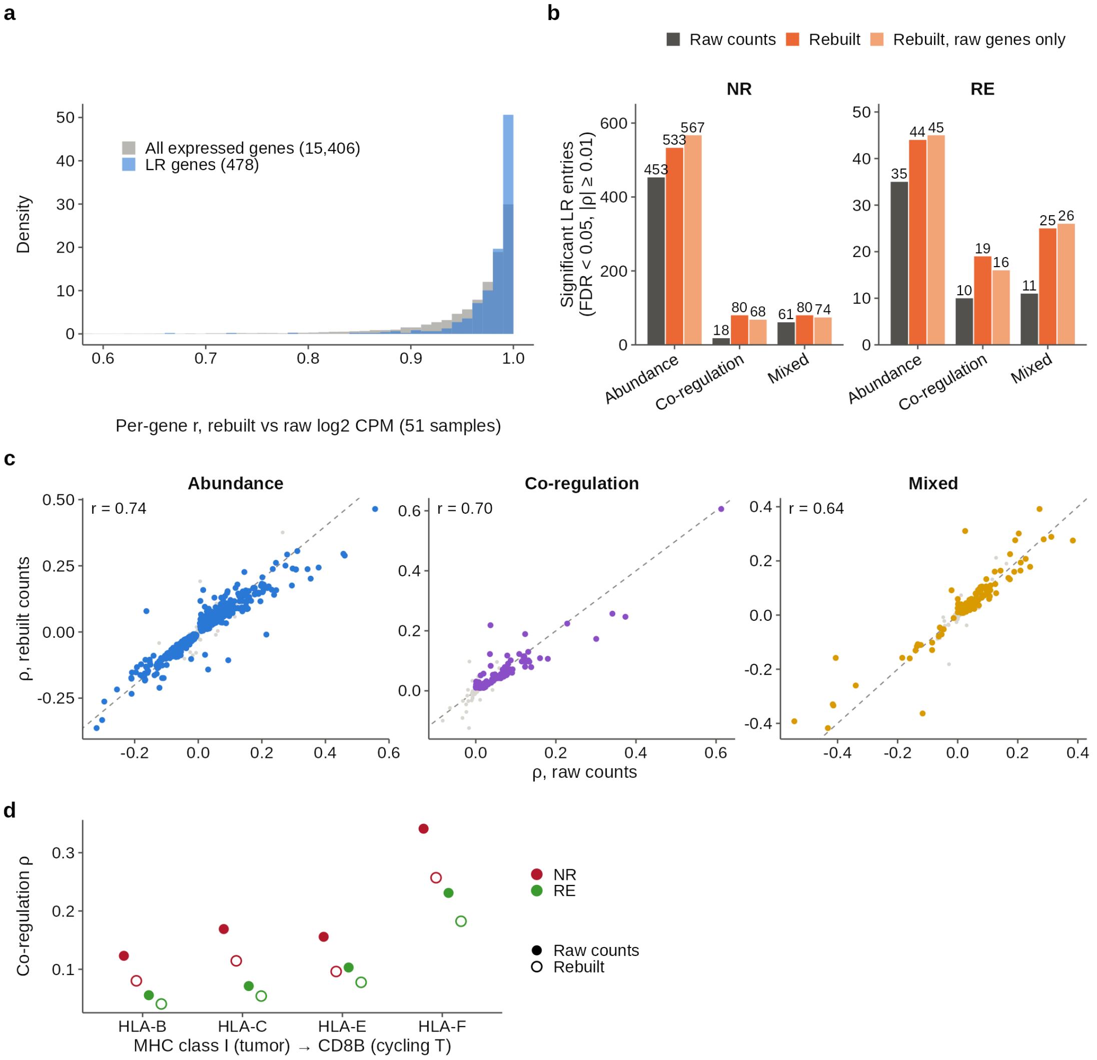

**Supplementary Figure S7 | Rebuilt vs deposited raw counts in the Riaz cohort (51 pre-treatment samples, GSE91061).** (a) Per-gene correlation of TMM-normalized log2 CPM across samples, for all expressed genes and LR genes. (b) Significant LR entries per block (FDR $< 0.05$, $|\rho| \geq 0.01$) from raw counts, rebuilt counts, and rebuilt counts restricted to the raw-count gene universe. (c) CID effect sizes ($\rho$) from raw vs rebuilt counts, NR and RE pooled; colored = called in either run. (d) Co-regulation of MHC-I (tumor cells) with CD8B (cycling T cells) from raw and rebuilt counts.

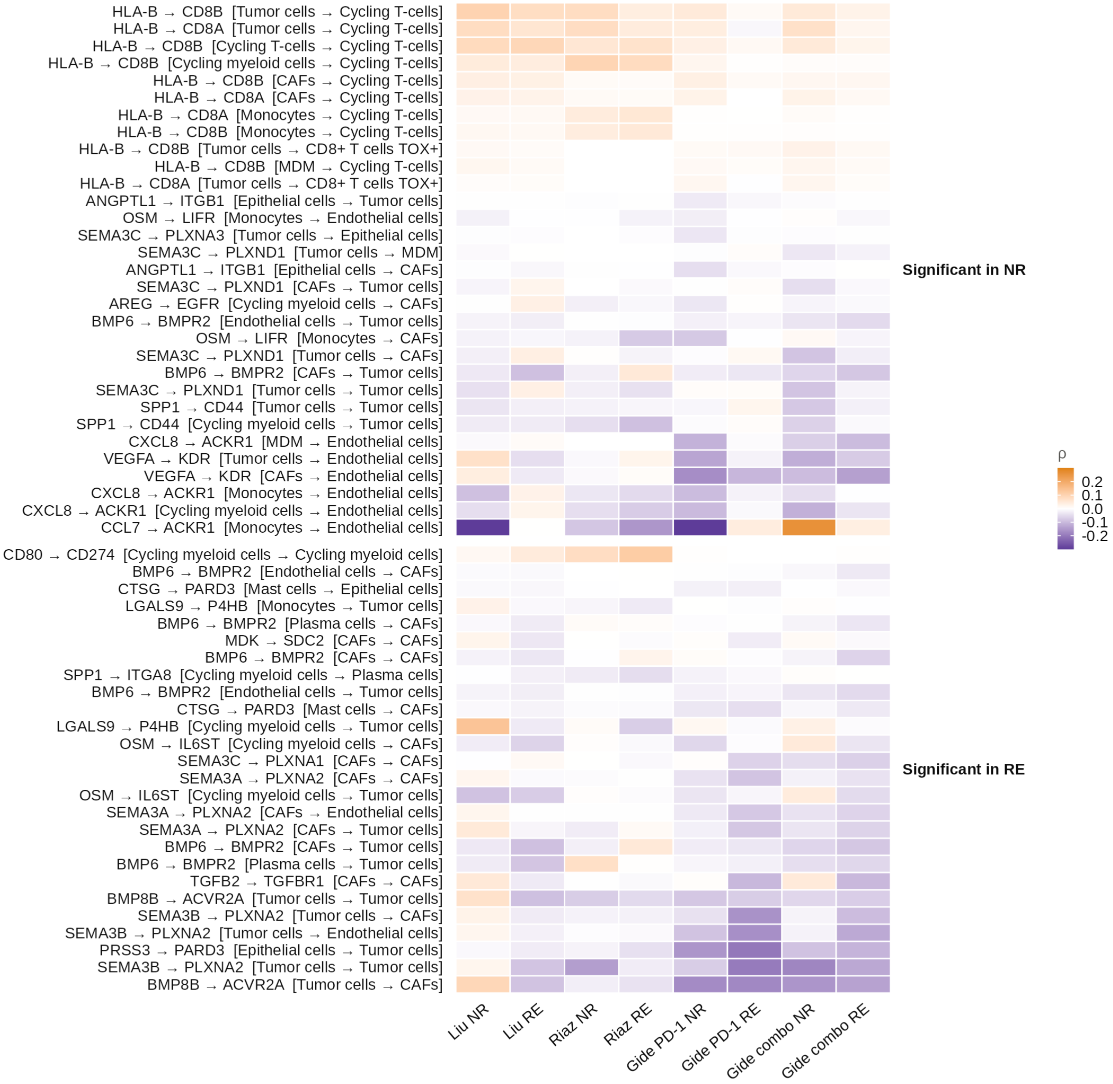

**Supplementary Figure S8 | Co-regulation entries significant in the four-cohort combination.** $\rho$ per cohort and response group (columns) for the 31 entries significant in NR and the 26 significant in RE (Stouffer combination of the recalibrated statistics; FDR $< 0.05$, $|\text{mean } \rho| \geq 0.01$, same sign in $\geq 3$ cohorts); rows grouped by the response group in which the entry was significant and ordered by mean $\rho$ in that group. Source data in **Supplementary Table 19e**.

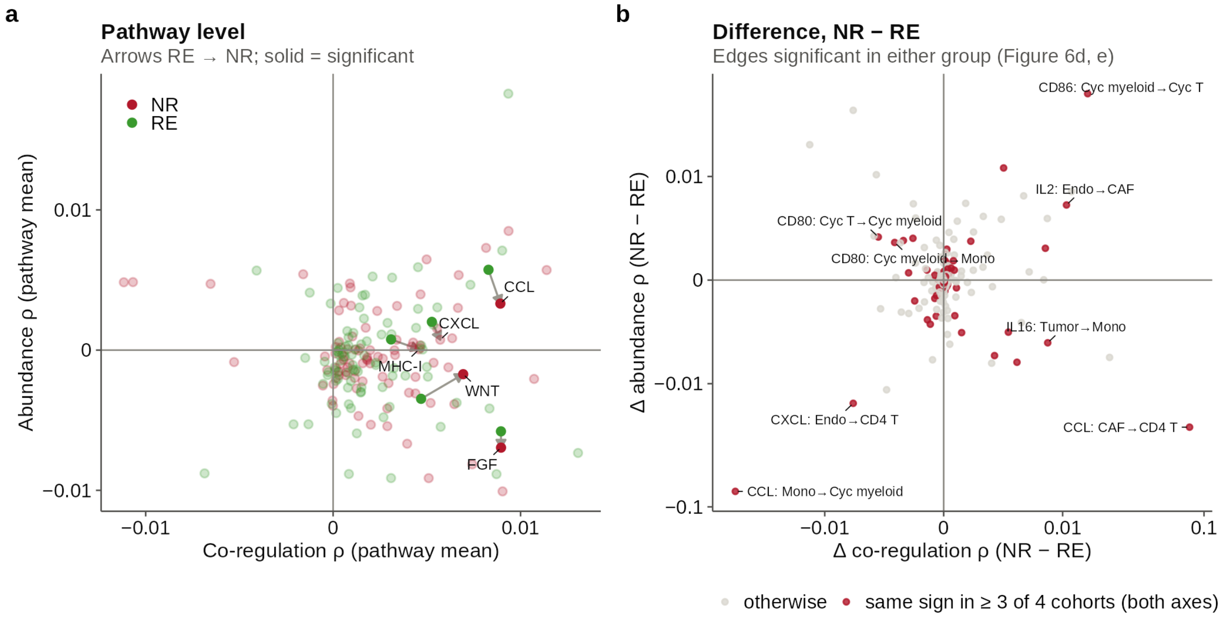

**Supplementary Figure S9 | Pathway-level quadrants and NR − RE differences in the four ICB cohorts.** Co-regulation (x) and abundance (y) $\rho$ of cross-cell type entries combined over cohorts by Stouffer's method; axes on an inverse hyperbolic sine scale. (a) Pathways in NR (red) and RE (green); arrows join RE to NR for significant pathways and MHC-I; solid = $q < 0.05$ and $|Z| \geq 1.96$ on both axes against a competitive null of 10,000 random LR gene-pair sets. (b) Differences NR − RE for the pathway × sender → receiver triplets significant in either group (**Figure 6d, e**); red = same sign in ≥ 3 of 4 cohorts on both axes. Source data in **Supplementary Table 20**.

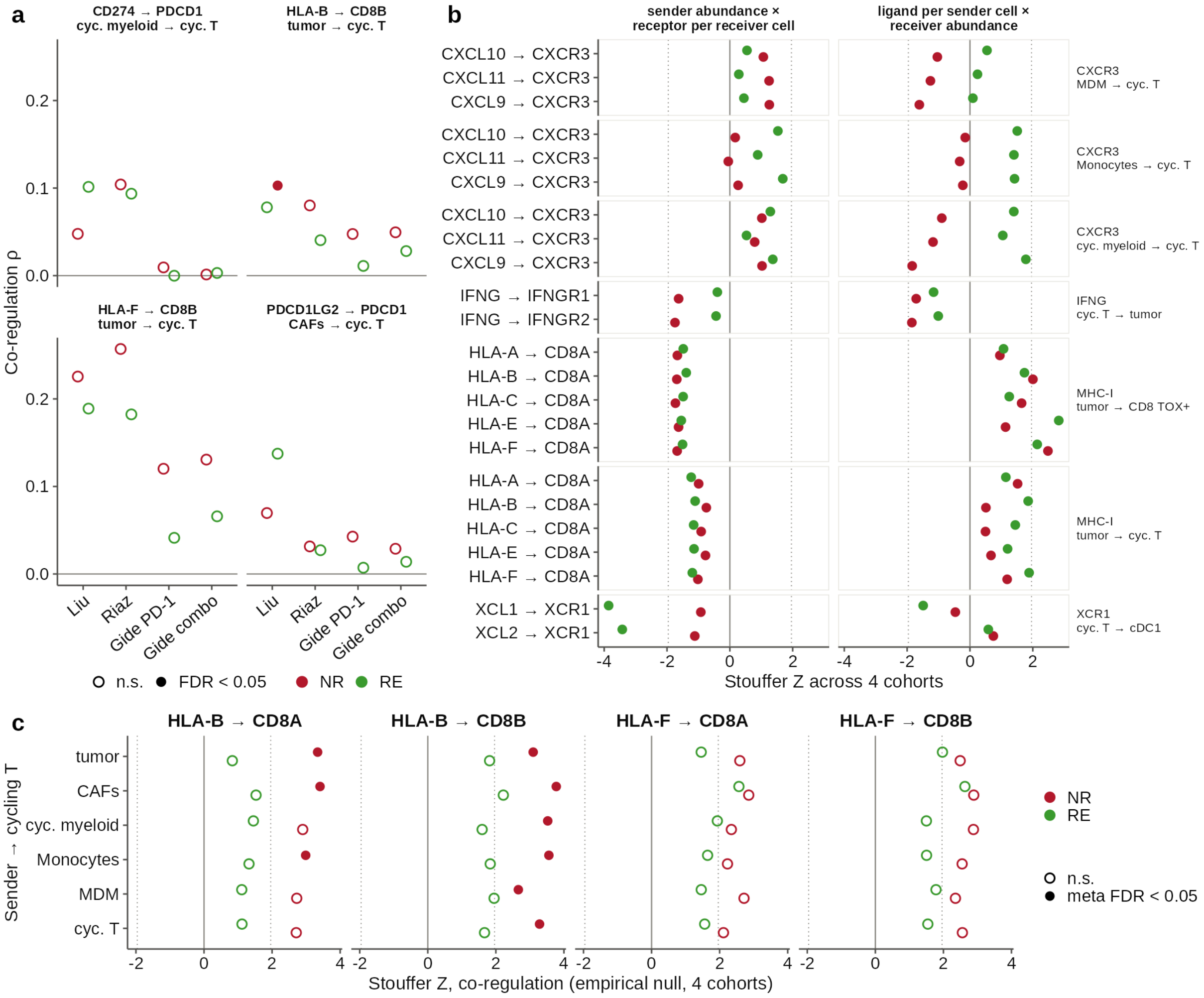

**Supplementary Figure S10 | MHC-I and PD-1 ligand co-regulation, and the two halves of the mixed block, in the four ICB cohorts.** Red = NR, green = RE. (a) Co-regulation $\rho$ per cohort of HLA-B and HLA-F (tumor cells) with CD8B, and of PD-L1 (cycling myeloid cells) and PD-L2 (CAFs) with PDCD1, in cycling T cells; filled = FDR $< 0.05$ in that cohort. (b) Stouffer Z of the recalibrated statistics over the four cohorts for the two halves of the mixed block: sender abundance × per-cell receptor expression in the receiver (left) and per-cell ligand expression in the sender × receiver abundance (right); rows grouped by signaling axis and sender → receiver cell states; dotted lines = $\pm 1.96$. (c) Co-regulation of HLA-B and HLA-F with CD8A and CD8B from six sender cell states into cycling T cells: Stouffer Z of the recalibrated statistics over the four cohorts; filled = significant in the four-cohort combination (FDR $< 0.05$, $|\text{mean } \rho| \geq 0.01$, same sign in $\geq 3$ cohorts). Source data in **Supplementary Tables 19 and 22**.

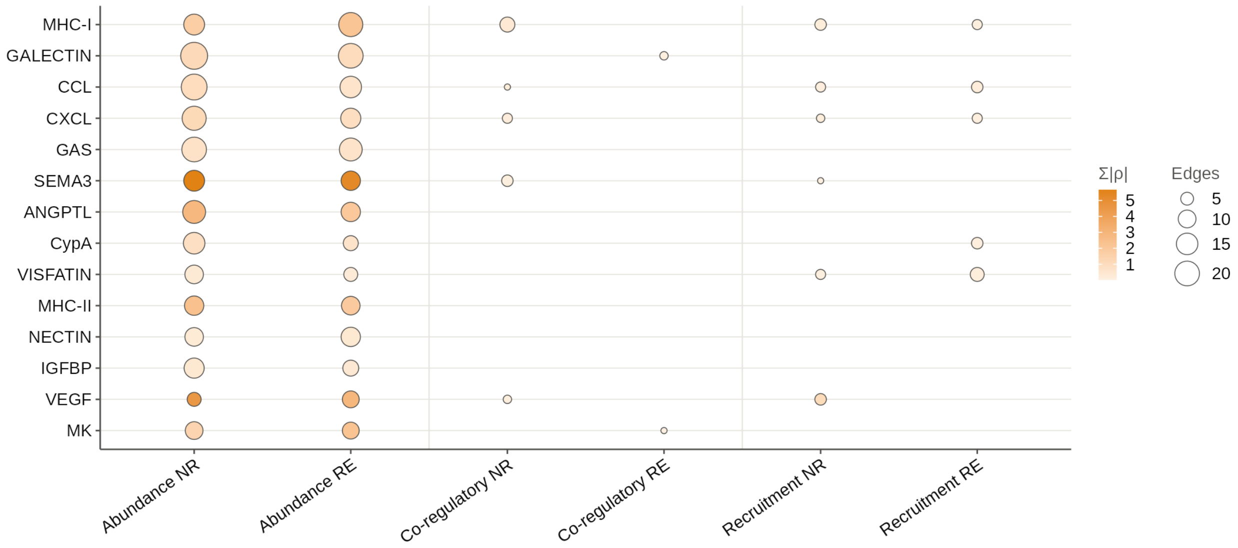

**Supplementary Figure S11 | Cell type networks per signaling pathway, four melanoma ICB cohorts combined.** CID entries were combined over cohorts by Stouffer's method (co-regulation and recruitment on the statistics recalibrated against the empirical null) and called at FDR $< 0.05$, $|\text{mean } \rho| \geq 0.01$ and $\geq 5\%$ expressing reference cells, for every subunit gene pair of an interaction. Shown are the 14 pathways with the most edges: number of sender → receiver edges (size) and their summed $|\rho|$ (fill) in the abundance, co-regulatory and recruitment networks of NR and RE. The networks of the CXCL and MHC-I pathways are shown in **Figure 6g, h**. Source data in **Supplementary Table 23**.
