## Supplemental Method for "Cell type Interaction Decomposition resolves bulk gene co-expression into cell type abundance and co-regulation"

### Supplementary Methods

#### Table of contents



1. Overview and notation ... 2

2. Decomposing log2 bulk covariance by cell type (LMDI) ... 3

3. Separating abundance from per-cell co-regulation (two-factor LMDI) ... 6

   3.1 Normalization and cell type-resolved expression ... 8

4. Composition-marginalized covariance by Pearson residuals ... 11

5. Statistical inference ... 13

6. Simulation framework ... 15

7. Comparison of different deconvolution methods on real-gene pseudobulk ... 20

8. Power analysis by sample size ... 23

9. Application to primary melanoma co-expression networks ... 24

10. Application to immune checkpoint blockade cohorts ... 27

11. Spatial validation of the recruitment-like block ... 34

12. Computational complexity ... 38

Supplementary references ... 39

### 1. Overview and notation

Many clinically annotated cohorts, including immune checkpoint blockade (ICB) treated, profile tumors or tissues by bulk RNA-seq with sufficiently large samples sizes ($n > 50$) while cellular or spatial resolved sequencing are performed at lower sample sizes ($n \sim 20$) due to economic or logistic constraints. In such data, the covariance of two genes mixes signals from every cell type of the tumor microenvironment (TME). These limits manifest in inferring ligand-receptor interaction: it becomes unclear whether the ligand and receptor are co-vary because they are co-regulated in the interacting cell types or because the abundance of those cell types varies across tumors. To this end, we developed Cell type Interaction Decomposition (CID), which dissects the covariance of two genes in log2 bulk RNA-seq into cell type × cell type terms, using cell type-resolved expression from single-cell-guided deconvolution.

CID proceeds in three steps. In the first step, we deconvolve bulk expression into cell type-resolved expression and mRNA fractions (see **Normalization and cell type-resolved expression**). In the second step, we split each sample’s centered log2 bulk value exactly into cell type contributions by the logarithmic mean Divisia index (LMDI), such that the bulk covariance of genes $g$ and $h$ decomposes into a $K \times K$ matrix of cell type × cell type covariances (i.e. the CID matrix). Diagonal entries ($k = l$) are within-cell type covariances, and off-diagonal entries ($k \neq l$) are cross-cell type covariances. Finally, we split each entry into abundance (A), per-cell co-regulation (E) and mixed (M) blocks by a two-factor LMDI, with Pearson residuals of a composition-mean model (P) as an independent, abundance-free check. Each entry is tested by a studentized covariance statistic, and we validated the framework on simulated data with known sources of covariance (see **Simulation framework**).

**Notation used in the method descriptions** (corresponds to **Supplementary Table 1**).

| Symbol | Meaning |
| --- | --- |
| $i = 1, \ldots, n$ | samples |

| Symbol | Meaning |
| --- | --- |
| g, h | genes; in LR analysis, g is the ligand and h the receptor |
| k, l = 1, …, K | cell types (or cell states) |
| $c_{ig}$ | raw read count |
| $\ell_i$, $N_i$ | library size, and effective library size after TMM normalization |
| $y_{ig}$ | bulk expression in counts per million (CPM) |
| $b_{ig}$ | log2 bulk expression with a library size-scaled prior count |
| $T_{ig} = 2^{b_{ig}}$ | bulk expression on the linear scale, prior included |
| $Z_{ikg} \geq 0$ | expression of gene g attributed to cell type k in sample i (CPM), with $\Sigma_k Z_{ikg} = y_{ig}$ |
| $\eta_{ig} = T_{ig} - \Sigma_k Z_{ikg}$ | the prior count and any deconvolution mismatch, treated as component K + 1 |
| $w_{ik}$ | mRNA fraction of cell type k in sample i, with $\Sigma_k w_{ik} = 1$ |
| $x_{ikg} = Z_{ikg} / w_{ik}$ | per-cell expression of gene g in cell type k (CPM within cell type k) |

The linear-scale bulk is therefore a sum of abundance × per-cell expression terms plus $\eta$:

$$T_{ig} = \sum_{k=1}^{K} Z_{ikg} + \eta_{ig} = \sum_{k=1}^{K} w_{ik} \, x_{ikg} + \eta_{ig} \qquad \text{(S1)}$$

#### 2. Decomposing log2 bulk covariance by cell type (LMDI)

We split each sample’s centered log2 bulk value exactly into cell type contributions by the logarithmic mean Divisia index (LMDI)[26–28], an index decomposition method that leaves no residual and does not rescale contributions to force them to add up. The logarithmic mean of two positive numbers is defined by

$$L(a, c) = \frac{a - c}{\ln a - \ln c} \quad (a \neq c), \qquad L(a, a) = a, \qquad \text{(S2)}$$

such that $a - c = L(a, c) \cdot (\ln a - \ln c)$ holds exactly.

**Reference levels:** For gene g, let $G_g = 2^{\bar{b}_g}$ be the geometric mean of $T_{ig}$ across samples (i.e. $\bar{b}_g = \log 2\ G_g$), and treat $\eta$ as component K + 1. The reference level of each component is its average share of the bulk, scaled to $G_g$:

$$\pi_{kg} = \frac{1}{n}\sum_{i=1}^{n}\frac{Z_{ikg}}{T_{ig}}, \qquad Z^{*}_{kg} = G_g\,\pi_{kg}, \qquad \sum_{k=1}^{K+1} Z^{*}_{kg} = G_g \qquad \text{(S3)}$$

**Contributions:** Since both the components and their references sum to the bulk ($T_{ig}$ and $G_g$, respectively), the centered log2 bulk value splits exactly:

$$b_{ig} - \bar{b}_g \;=\; \log_2\frac{T_{ig}}{G_g} \;=\; \frac{T_{ig} - G_g}{L(T_{ig}, G_g)\ln 2} \;=\; \sum_{k=1}^{K+1} c_{ikg}, \qquad c_{ikg} = \frac{Z_{ikg} - Z^{*}_{kg}}{L(T_{ig}, G_g)\ln 2} \qquad \text{(S4)}$$

Notably, cell type k is credited with its departure from its own usual level ($Z_{ikg} - Z^{*}_{kg}$), and not with its share of the gene. Hence, a cell type that expresses gene g at a high but stable level contributes little, however large its share.

**Cell type × cell type covariance:** For an ordered gene pair (g, h), e.g. ligand g and receptor h, the CID matrix is defined by

$$C_{kl}(g, h) = \frac{1}{n-1}\sum_{i=1}^{n}\left(c_{ikg} - \bar{c}_{kg}\right)\left(c_{ilh} - \bar{c}_{lh}\right), \qquad k, l = 1, \ldots, K \qquad \text{(S5)}$$

i.e. the covariance between the contribution of gene g in cell type k (the sender) and that of gene h in cell type l (the receiver). The same definition applies when k or l equals $K + 1$, the $\eta$ component; these entries lie outside the $K \times K$ CID matrix but are needed to close the sum below.

**From the bulk covariance to the CID matrix:** The usual sample covariance of two genes on the log2 bulk scale is

$$\mathrm{Cov}(b_g, b_h) \;=\; \frac{1}{n-1}\sum_{i=1}^{n}\left(b_{ig} - \bar{b}_g\right)\left(b_{ih} - \bar{b}_h\right), \qquad \bar{b}_g = \frac{1}{n}\sum_{i=1}^{n} b_{ig} = \log_2 G_g \qquad \text{(S6)}$$

and it splits into the entries of Eq. (S5) in three steps. First, Eq. (S4) replaces each centered bulk value by the sum of its $K + 1$ contributions, $b_{ig} - \bar{b}_g = \Sigma_k\, c_{ikg}$, and likewise $b_{ih} - \bar{b}_h = \Sigma_l\, c_{ilh}$.

Second, the centered bulk values average to zero over samples, so the contribution means sum to zero, $\Sigma_k \bar{c}_{kg} = 0$, and each contribution can be replaced by its own centered value, $c_{ikg} - \bar{c}_{kg}$, without changing the sum. Third, the product of the two sums expands into $(K + 1)^2$ cross-products, and since the covariance is bilinear, the sample average distributes over them:

$$
\begin{aligned}
\mathrm{Cov}(b_g, b_h) &= \frac{1}{n-1}\sum_{i=1}^{n}\left[\sum_{k=1}^{K+1}(c_{ikg} - \bar{c}_{kg})\right]\left[\sum_{l=1}^{K+1}(c_{ilh} - \bar{c}_{lh})\right] \\
&= \sum_{k=1}^{K+1}\sum_{l=1}^{K+1}\frac{1}{n-1}\sum_{i=1}^{n}(c_{ikg} - \bar{c}_{kg})(c_{ilh} - \bar{c}_{lh}) = \sum_{k=1}^{K+1}\sum_{l=1}^{K+1} C_{kl}(g,h)
\end{aligned}
\tag{S7}
$$

Each step is an identity, so no approximation enters: the bulk covariance equals the sum of all entries of the $(K + 1) \times (K + 1)$ matrix $C(g, h)$, i.e. $1^T C(g, h) 1$. Grouping these entries by cell type pair gives the within-cell type terms (the diagonal, $k = l \leq K$), the cross-cell type terms ($k \neq l$, both $\leq K$) and the $\eta$ terms ($k$ or $l = K + 1$):

$$
\mathrm{Cov}(b_g, b_h) = \underbrace{\sum_{k} C_{kk}(g,h)}_{\text{within cell type}} + \underbrace{\sum_{k \neq l} C_{kl}(g,h)}_{\text{cross cell type}} + \underbrace{\sum_{(k,l) \ni K+1} C_{kl}(g,h)}_{\eta \text{ terms}} \tag{S8}
$$

We also report each entry on the correlation scale, $\rho_{kl} = C_{kl} / (\mathrm{sd}(b_g) \cdot \mathrm{sd}(b_h))$, on which all entries plus the $\eta$ terms add up to the bulk Pearson correlation. A single entry can exceed 1 in absolute value when the contributions of different cell types cancel, e.g. when tumor and immune abundance trade off.

**Log-scale interaction term:** Log2 is not additive across cell types ($\log(a + b) \neq \log a + \log b$). When several cell types vary in the same samples, the weight $1 / L(T_{ig}, G_g)$ depends on all of them, and part of the log2 covariance falls in cross terms. In a simulation with two independently varying cell types, ~11% of the log2 covariance fell in cross terms, whereas the linear-scale cross covariance was 0. This share is a property of the log scale and is not evidence of cell-cell communication. Applying the same contributions to every gene yields $G \times G$ matrices of within-cell type, cross-cell type and $\eta$ covariance, which add up to the bulk log2 covariance matrix.

#### 3. Separating abundance from per-cell co-regulation (two-factor LMDI)

Two genes can co-vary within cell type k only because the amount of k varies across samples (e.g. T-cell infiltration), without any change in per-cell expression. To separate such abundance-driven covariance from co-regulation, we split each CID entry exactly into abundance, per-cell co-regulation and mixed contributions by a two-factor LMDI.

**Split of each contribution:** We write $Z_{ikg} = w_{ik} \, x_{ikg}$, with the mRNA fraction $w_{ik}$ and the per-cell expression $x_{ikg}$ obtained as described below (see **Normalization and cell type-resolved expression**), and factor each reference level in the same way, $Z^*_{kg} = w^*_{kg} \, x^*_{kg}$, with the per-cell reference set to the geometric mean of per-cell expression:

$$x^*_{kg} = \exp\left(\frac{1}{n}\sum_{i=1}^{n} \ln x_{ikg}\right), \qquad w^*_{kg} = \frac{Z^*_{kg}}{x^*_{kg}} \qquad (S9)$$

Since $\ln Z - \ln Z^* = \ln(w / w^*) + \ln(x / x^*)$, the logarithmic-mean identity splits each LMDI contribution exactly into an abundance contribution (a) and a per-cell expression contribution (e):

$$c_{ikg} = a_{ikg} + e_{ikg}, \qquad a_{ikg} = \frac{L\left(Z_{ikg}, Z^*_{kg}\right) \ln\left(w_{ik}/w^*_{kg}\right)}{L\left(T_{ig}, G_g\right) \ln 2}, \qquad e_{ikg} = \frac{L\left(Z_{ikg}, Z^*_{kg}\right) \ln\left(x_{ikg}/x^*_{kg}\right)}{L\left(T_{ig}, G_g\right) \ln 2} \qquad (S10)$$

**Computing the two contributions:** Both contributions can be computed directly from Eq. (S10). They share the weight $L(Z_{ikg}, Z^*_{kg}) / (L(T_{ig}, G_g) \ln 2)$ and differ only in the log ratio, $\ln(w_{ik} / w^*_{kg})$ for a and $\ln(x_{ikg} / x^*_{kg})$ for e. Since $Z_{ikg} = w_{ik} \, x_{ikg}$ and $Z^*_{kg} = w^*_{kg} \, x^*_{kg}$ by construction, the two log ratios add up to $\ln(Z_{ikg} / Z^*_{kg})$, and the logarithmic mean turns $L(Z_{ikg}, Z^*_{kg}) \cdot \ln(Z_{ikg} / Z^*_{kg})$ back into $Z_{ikg} - Z^*_{kg}$, the numerator of $c_{ikg}$ in Eq. (S4). Hence $a_{ikg} + e_{ikg} = c_{ikg}$ is an identity, and $e_{ikg}$ computed from Eq. (S10) equals $c_{ikg} - a_{ikg}$: on the real-gene deconvolution benchmark (see **Comparison of different deconvolution methods on real-gene pseudobulk**), the two differed by at most $1.4 \times 10^{-7}$, with correlations $\geq 0.9999$ for every gene and cell type.

**Zero handling:** The two routes differ only where a logarithm needs a floor. $Z_{ikg}$ is zero when a gene is not detected in a cell type, or when the deconvolution gives a cell type no mRNA in a sample ($w_{ik} = 0$). Inside logarithms only, we floor $w$ at $10^{-8}$ and $Z$ at $10^{-8} \cdot \max(Z^*_{kg}, 1)$. Computed directly, $a + e$ then splits the floored value instead of the true one and misses $c$ by $(Z_{\text{floor}} - Z_{ikg}) / (L(T_{ig}, G_g) \ln 2)$. We therefore compute $e_{ikg}$ as $c_{ikg} - a_{ikg}$, which places this small gap in the expression contribution and keeps $a + e = c$, and hence the A, E and M blocks and Eqs. (S7)–(S8), exact. The floor itself is not negligible for a single sample: $L(Z, Z^*)$ shrinks only logarithmically as $Z \rightarrow 0$ ($L(\varepsilon, Z^*) \approx Z^* / \ln(Z^*/\varepsilon)$, about $Z^*/18$ at $\varepsilon = 10^{-8}$), so a zero sample keeps a sizeable weight and its expression contribution depends on $\varepsilon$; zeros also lower the geometric-mean reference $x^*_{kg}$. In practice, the percent-expressing filter ($\geq 5\%$ of reference cells of the cell type) removes most such entries. On the benchmark, 3.5–11% of tested entries contained any zero sample (6.5% with the ground-truth cell type proportions), and raising the floor from $10^{-8}$ to $10^{-5}$ left the E and M effect sizes nearly unchanged (correlations $\geq 0.99$) and changed at most 0.06% of calls. The exception was CIBERSORT, which set 6.7% of sample × cell type fractions exactly to zero and thereby zeroed every gene of that cell type in those samples (89% of tested entries contained a zero sample). There, computing $x^*_{kg}$ over expressing samples only ($Z_{ikg} > 0$) raised the AUROC of the expression block from 0.93 to 0.98 (0.90 to 0.96 against the empirical null) and lowered its null false-positive rate from 0.28 to 0.22, while AUROCs in the other arms changed by at most 0.002. A larger floor such as $10^{-3}$ would be harmful, as it would relabel the abundance variation of rare cell states as per-cell expression.

**Choice of the per-cell reference:** The geometric-mean reference makes $\ln(x / x^*)$ average to zero across samples for every gene. If $w^*$ were instead the geometric mean of $w$, the arithmetic-versus-geometric mismatch between $Z^*$ and $w^*$ would leave a constant offset in $\ln(x / x^*)$; multiplied by a composition-dependent weight, this offset adds a factor shared by all genes to the expression contributions. In simulation, this produced positive T cell × T cell expression covariance in 300 out of 300 null gene pairs (mean $t = 17$). With the geometric-mean reference, the offset moves into the abundance contribution, where composition effects belong, and the bias disappeared (mean $t = 0.4$).

**Three blocks:** For an ordered gene pair $(g, h)$ and cell types $(k, l)$, the CID entry is decomposed into

$$C_{kl}(g,h) = \underbrace{\mathrm{Cov}(a_{kg}, a_{lh})}_{A_{kl}:\ \text{abundance}} + \underbrace{\mathrm{Cov}(e_{kg}, e_{lh})}_{E_{kl}:\ \text{co-regulation}} + \underbrace{\mathrm{Cov}(a_{kg}, e_{lh}) + \mathrm{Cov}(e_{kg}, a_{lh})}_{M_{kl}:\ \text{mixed}} \qquad \text{(S11)}$$

The three blocks are summarized in **Supplementary Table 3**.

#### 3.1 Normalization and cell type-resolved expression

**Bulk normalization:** We normalized raw counts $c_{ig}$ by trimmed mean of M-values (TMM) factors $f_i$[37] in edgeR[37]. With library size $\ell_i$, the effective library size is $N_i = \ell_i f_i$, and $y_{ig} = 10^6 c_{ig} / N_i$. Log2 expression is defined with a prior count scaled to each library, as in edgeR’s cpm(log = TRUE):

$$p_i = \bar{p}\, n \frac{N_i}{\sum_{j=1}^{n} N_j}, \qquad b_{ig} = \log_2\left(\frac{y_{ig} N_i / 10^6 + p_i}{N_i + 2p_i} \times 10^6\right) \qquad \text{(S12)}$$

where $\bar{p} = 2$ is the average prior count. All CID covariances are computed on $b_{ig}$, i.e. the scale used in downstream analyses.

**Cell type-resolved expression:** We deconvolved bulk CPM $y_{ig}$ with InstaPrism[38], a fast implementation of BayesPrism[4], against a single-cell reference. For the simulated tissues, we also estimated cell type fractions with MuSiC[43] and allocated the bulk to cell types with the reference mean profiles (equation (S30)). For the melanoma cohorts, we used the Biermann et al.[29] atlas at cell-state resolution ($K = 24$ states), after removing low-quality cells, doublets and contaminants. The posterior expected expression of each gene in each cell state gives $Z_{ikg}$, which sums over cell types to the input bulk ($\Sigma_k Z_{ikg} = y_{ig}$). The remainder $\eta_{ig} = T_{ig} - y_{ig}$ therefore carries only the prior count (~0.06 CPM in Liu et al.[33]).

**Cell type abundance:** We defined abundance as the mRNA fraction of each cell type, computed from the full deconvolution (i.e. all genes, before any gene subsetting):

$$w_{ik} = \frac{\sum_g Z_{ikg}}{\sum_g y_{ig}}, \qquad x_{ikg} = \frac{Z_{ikg}}{w_{ik}} \qquad \text{(S13)}$$

We refer to these fractions, which sum to one over the cell types of a sample, as share-scaled. With this choice, $x_{ik\cdot}$ sums to $\Sigma_g y_{ig}$, which after TMM normalization equals $10^6 / f_i$ instead of $10^6$. Hence, $\log x_{ikg}$ carries a factor $-\log f_i$ shared by all genes and cell types, which inflates the expression and mixed blocks when TMM factors vary with composition (see **Simulation framework**). To remove it, we close each cell type profile at $10^6$:

$$w_{ik}^{\mathrm{cpm}} = \frac{1}{10^6} \sum_g Z_{ikg}, \qquad x_{ikg} = \frac{Z_{ikg}}{w_{ik}^{\mathrm{cpm}}}, \qquad \sum_g x_{ikg} = 10^6 \qquad \text{(S14)}$$

such that the normalization factor moves into the abundance contribution ($\Sigma_k w^{\mathrm{cpm}}_{ik} = \Sigma_g y_{ig} / 10^6 \approx 1/f_i$, the sum running over the deconvolved genes; mrna_fractions(Z, scale = "cpm")). In Liu et al.[33], the share-scaled $w_{ik}$ agreed with InstaPrism’s fitted fractions $\theta_{ik}$ ($r = 1.000$ for all 24 states in both response groups), and $\Sigma_k w^{\mathrm{cpm}}_{ik}$ tracked $1/f_i$ ($r = 0.94$ in NR and 0.98 in RE; interquartile range 0.85–0.97). All Liu analyses reported here use $w^{\mathrm{cpm}}$.

**Size factor as a separate term:** Under this closure, the TMM size factor $s_i = \Sigma_k w^{\mathrm{cpm}}_{ik}$ ($\approx 1/f_i$) is shared by every cell type of a sample, and in the two-factor split it is therefore part of each abundance contribution. Since $f_i$ also tracks composition (in the real-gene benchmark, $\log f_i$ correlated with the log tumor mRNA fraction at Pearson $r = 0.44–0.70$ across the three cohorts, mainly through the samples of low tumor fraction; **Supplementary Figure S1**), this would mix a normalization offset into the abundance block. We therefore factor it out as a third LMDI factor, writing $Z_{ik} = s_i \cdot (w_{ik} / s_i) \cdot x_{ik}$:

$$c_{ikg} = \frac{L\left(Z_{ikg}, Z_{kg}^{*}\right)}{L\left(T_{ig}, T_{g}^{*}\right)} \left[ \ln \frac{s_i}{s^{*}} + \ln \frac{w_{ik}/s_i}{w_k^{*}/s^{*}} + \ln \frac{x_{ikg}}{x_{kg}^{*}} \right], \qquad (S15)$$

with $s^*$ the geometric mean of $s_i$. The expression contribution is unchanged, and the abundance contribution now reflects the closed composition $w_{ik} / s_i$ only. Every covariance term that involves the size factor contribution, $S \otimes S$, $S \otimes (A + E)$ and $(A + E) \otimes S$, is reported as a separate size block so that $A + E + M + \text{size}$ equals the LMDI total exactly. When the fractions already sum to one, the size factor contribution vanishes and the split reduces to the two-factor one. This is the case for the share-scaled fractions of Eq. (S13), where $s_i = 1$ for every sample; the factor $1/f_i$ then remains in the per-cell expression of every gene and cell type, and enters the E and M blocks instead. The CPM closure (Eq. (S14)) removes this factor from per-cell expression, at the cost of fractions that sum to $s_i$ instead of one, and the three-factor split in turn keeps $s_i$ out of the abundance block. Hence, neither the A nor the E block carries the normalization offset. In the ICB cohorts, the SD of $\log_2 s_i$ was 0.12–0.24. In the deconvolution benchmark (see **Comparison of different deconvolution methods on real-gene pseudobulk**), even at this spread (rescaled to SD 0.2, $r = 0.7$ with tumor fraction), separating the size factor changed null false-positive rates by $< 1\%$ and the mixed-block AUROC by $\leq 0.02$. We therefore adopt it to define the abundance block as composition alone, without a change in performance.

**Optional refinement:** Errors in $w$, and CPM closure within a cell type, add a factor shared by all genes to $\log x$. Assuming that most genes do not change per cell (i.e. the TMM assumption, applied per cell type), we moved the median per-cell log shift across well-expressed genes into abundance:

$$w'_{ik} = w_{ik} \exp\left(\underset{g \in G_k}{\mathrm{median}}\left[\ln x_{ikg} - 1/n \sum_{j} \ln x_{jkg}\right]\right) \qquad \text{(S16)}$$

where $G_k$ is the set of genes with $x_{ikg} \geq 10$ CPM in every sample ($\geq 200$ genes required). We used $w'$ for sensitivity analysis only.

#### 4. Composition-marginalized covariance by Pearson residuals

As an independent check on the co-regulation block, we compared bulk expression with its expected value from composition alone, and decomposed the covariance of the Pearson residuals. This removes all abundance-coupled covariance, including the recruitment-like part. The approach adapts Pearson residuals of a negative binomial model, used to stabilize variance in single-cell RNA-seq[69,70], with cell type composition as the only covariate.

**Moment decomposition:** Assuming that per-cell expression is independent of abundance, the covariance of products[71] splits the linear-scale bulk covariance into a co-regulation term and an abundance term:

$$\mathrm{Cov}(y_g, y_h) = \sum_{k,l} \mathrm{E}[w_k w_l]\, \mathrm{Cov}(x_{kg}, x_{lh}) + \sum_{k,l} \mathrm{Cov}(w_k, w_l)\, \mu_{kg}\, \mu_{lh} \qquad \text{(S17)}$$

where $\mu_{kg} = E[x_{kg}]$. In matrix form, the abundance term over all genes is $U \Sigma_W U^T$, where $U$ is the genes × cell types matrix of $\mu_{kg}$ and $\Sigma_W$ is the covariance matrix of the proportions. Subtracting it requires only the bulk, $W$ and $U$, and no samplewise cell type-specific expression.

**Composition-mean model:** The samplewise counterpart of the moment decomposition, on the CPM scale with $\lambda_i = N_i / 10^6$, is defined by

$$\beta_{kg} = \frac{\sum_i Z_{ikg}}{\sum_i w_{ik}}, \qquad \mu_{ig} = \sum_k w_{ik}\, \beta_{kg}, \qquad V_{ig} = \frac{\mu_{ig}}{\lambda_i} + \phi_g\, \mu_{ig}^2 \qquad \text{(S18)}$$

where $\beta_{kg}$ is the abundance-weighted mean per-cell expression, and $V_{ig}$ is the negative binomial variance on the CPM scale. The dispersion $\varphi_g$ is estimated by the method of moments:

$$\hat{\phi}_g = \max\left(0,\ \frac{\sum_i \left[\left(y_{ig} - \mu_{ig}\right)^2 - \mu_{ig}/\lambda_i\right]}{\sum_i \mu_{ig}^2}\right) \qquad \text{(S19)}$$

**Residuals and their attribution:** The Pearson residual splits exactly across cell types:

$$r_{ig} = \frac{y_{ig} - \mu_{ig}}{\sqrt{V_{ig}}} = \sum_k q_{ikg}, \qquad q_{ikg} = \frac{Z_{ikg} - w_{ik}\, \beta_{kg}}{\sqrt{V_{ig}}} = \frac{w_{ik}\left(x_{ikg} - \beta_{kg}\right)}{\sqrt{V_{ig}}} \qquad \text{(S20)}$$

Following Hafemeister & Satija[69], we clipped residuals at $\pm\sqrt{n}$ by scaling all contributions of a sample together, such that the split remains exact. The marginalized CID entry is then defined by $P_{kl}(g, h) = \mathrm{Cov}(q_{kg}, q_{lh})$, with $\Sigma_{kl}\, P_{kl} = \mathrm{Cov}(r_g, r_h)$.

The residuals have four properties:

- If per-cell expression does not vary ($x_{ikg} = \beta_{kg}$), then $q_{ikg} = 0$ regardless of the variation in $w_{ik}$, i.e. abundance alone creates no covariance.
- Recruitment-like covariance (per-cell expression of one gene with the abundance of another cell type) is also removed; hence, $P_{kl}$ estimates per-cell co-regulation only.
- $r_{ig}$ depends only on the bulk, $W$ and $\beta$. If $\beta$ is taken from an external reference instead of from $Z$, the total marginalized covariance does not depend on the deconvolved samplewise cell type-specific profiles, which are pulled toward the reference. $P$ is therefore a check that is independent of the samplewise deconvolution estimates.
- In expectation, the numerator of $r_g\, r_h$ estimates the co-regulation term of the moment decomposition; the residuals are its samplewise, variance-stabilized form.

### 5. Statistical inference

We tested each block entry by a studentized covariance statistic, since a plain permutation test over-rejects: in simulation, 38–58% of null entries reached $p < 0.05$ by a plain permutation test, compared with 5.0–5.8% by the studentized test (see **Simulation framework**).

**Rationale for studentization:** The contributions of both genes carry cell type composition-dependent scaling: in $a_{ikg}$, $e_{ikg}$ and $q_{ikg}$, sample $i$ is weighted by functions of $w_{i\cdot}$ that are shared across genes. Under the null of no co-regulation, the contributions of the two genes are therefore uncorrelated but not independent. On the other hand, permuting samples assumes exchangeability, which requires independence, and the permutation distribution becomes too narrow, since the variance of the sample covariance under heteroscedastic weighting exceeds what permutation reproduces. DiCiccio & Romano[39] showed that studentization restores validity: the studentized permutation test is exact under independence, and asymptotically valid for uncorrelated but dependent variables.

**Test statistic:** For a block entry with centered per-sample contributions $u$ and $v$ ($u = e_{kg}$ and $v = e_{lh}$ for E; $u = q_{kg}$ and $v = q_{lh}$ for P), let $d_i = u_i v_i$. The test statistic is defined by

$$t = \frac{\sum_{i=1}^{n} d_i}{\sqrt{\sum_{i=1}^{n} d_i^2 - 1/n \left(\sum_{i=1}^{n} d_i\right)^2}} \qquad \text{(S21)}$$

For M, $d_i = \tilde{a}_{ikg} \tilde{e}_{ilh} + \tilde{e}_{ikg} \tilde{a}_{ilh}$, where tildes denote centered contributions. $t$ has the form of a heteroscedasticity-consistent (sandwich) $t$ statistic for a covariance.

**P-values:** By default, $p = 2\Phi(-|t|)$. Alternatively, $p$ is obtained by a studentized permutation test, in which the contributions of gene $h$ ($a$ and $e$ jointly) are permuted across samples, and $p = \left(1 + \sum_{b=1}^{B} 1\left[\,|t_b^*| \geq |t|\,\right]\right)/(B + 1)$, where $1[\cdot]$ is the indicator function. Since abundance has been removed from $e$ and $q$, this permutes abundance-adjusted residuals, as in Freedman & Lane[72].

We used $B = 1,000$ permutations for the recovery analysis of the simulation, and $B = 200$ for the comparison of the plain and studentized permutation tests (see **Simulation framework**). With $K = 24$ cell states, each gene pair has $K^2 = 576$ entries, and the smallest attainable permutation p-value, $1/(B + 1)$, would require $B$ in the tens of thousands to survive multiple-testing correction. We therefore used the normal approximation by default.

**Multiple testing and filters:** We adjusted p-values by Benjamini & Hochberg[40] across the $K^2$ entries of each gene pair, separately for each block. An entry was called significant at adjusted $p < 0.05$ when both genes were detected (count > 0) in ≥ 5% of reference cells of their cell types (gene $g$ in sender $k$, gene $h$ in receiver $l$). We further applied $|\rho| \geq 0.01$ to remove noises.

**Calibration:** We assessed the false-positive rate on 250 random pairs of background genes per sample size, drawn from the simulation (see **Simulation framework**). The fractions of entries with normal-approximation $p$ below $\alpha$ are given in **Supplementary Table 8**.

The normal approximation was slightly liberal at $n = 25$ (E and M at 6.2–6.4% for $\alpha = 0.05$) and close to nominal at $n = 50$. The abundance block A is not calibrated against this null, since random background genes share composition-driven covariance. This check uses the simulated cell type-specific expression, which is free of deconvolution error. When $Z$ is estimated by deconvolution, the nominal p-values of the E and M blocks are anti-conservative (null false-positive rates of 13–34% with InstaPrism in the scMultiSim validation), and we therefore recommend the empirical-null recalibration described below as the default for these blocks. We applied it in every analysis of deconvolved data in this study (the deconvolution benchmark, the power analysis, the ICB cohorts and the spatial tiles), except for the primary melanoma network edges, which are preselected for strong bulk correlation and violate its assumption (see **Application to primary melanoma co-expression networks**).

**Empirical-null recalibration for deconvolved inputs:** When Z is estimated from bulk, the cell type-specific expression of each sample is the bulk re-allocated by the same fractions and reference profiles, so every gene pair tested in an entry (k, l) inherits the same estimation error. The studentized statistics t of the E and M blocks are then shifted and over-dispersed under the null instead of following $N(0, 1)$. Following Efron[41], for each directed entry (k, l) and block we estimated the null from the tested pairs by central matching, with $\mu_0$ (the median of t) and $\sigma_0$ (its interquartile range divided by $2\Phi^{-1}(0.75)$), and re-standardized

$$t^{\mathrm{emp}} = \frac{t - \mu_0}{\max(\sigma_0,\, 1)}, \qquad p^{\mathrm{emp}} = 2\,\Phi(-|t^{\mathrm{emp}}|), \qquad (\mathrm{S22})$$

followed by BH adjustment. Entries with fewer than 30 finite statistics used the fit pooled across entries of that block (in the deconvolution benchmark, with 159 tested pairs per cohort, 92% of entries had fewer than 30 expressed pairs and used the pooled fit), and flooring $\sigma_0$ at 1 ensures that the correction never makes a test more liberal than the nominal one. The fit assumes that most tested pairs in an entry do not interact, which holds for the E and M blocks of an LR screen; we did not apply it to the abundance block, where composition makes covariation pervasive by design. The nulls are estimated from all tested gene pairs whose genes pass the percent-expressing filter, then applied to every entry; BH adjustment stays within gene pair across cell type entries; the theoretical p-values are retained (p.nominal.*).

#### 6. Simulation framework

To validate CID against a known ground truth, we simulated bulk RNA-seq from known cell type proportions under the same model assumed by the decomposition, $Z_{ikg} = w_{ik}\, x_{ikg}$. The simulator plants three kinds of covariance: i) abundance-driven, ii) per-cell co-regulation, and iii) recruitment-like coupling between the per-cell expression of one cell type and the abundance of another.

**Design:** We simulated $K = 4$ cell types, $k \in \{Tu, Tc, My, Fb\}$ (tumor, T cell, myeloid, fibroblast), and $G = 6 + G_{bg}$ genes: six planted genes (A1, A2, B1, B2, L and R) and $G_{bg} = 3,000$ background genes. Validation results used $n = 120$ samples; calibration further used $n = 25$ and 50.

**Base per-cell profiles:** The base level of each background gene in each cell type is fixed across samples, and is defined by

$$S_{gk} \sim \mathrm{LogNormal}\left(3,\ \sigma_S^2\right), \qquad g \in \text{background} \qquad \text{(S23)}$$

where $\sigma_S = 1$ controls how distinct the cell type profiles are. The planted genes are cell type-specific, with fixed levels (**Supplementary Table 4**).

**Latent factors:** Each sample has a recruitment factor $r_i$ and a myeloid co-regulation factor $f_i$, independent of each other and of all noise terms:

$$r_i,\ f_i \overset{\text{iid}}{\sim} N(0,1) \qquad \text{(S24)}$$

**Composition:** Cell type abundance is logit-normal, and T-cell abundance further depends on $r_i$:

$$\zeta_{ik} = \mu_k + \tau_k\, \varepsilon_{ik} + 0.8\, r_i\, 1[k = \mathrm{Tc}], \qquad w_{ik} = \frac{e^{\zeta_{ik}}}{\sum_l e^{\zeta_{il}}} \qquad \text{(S25)}$$

where $\mu = (1.5, -0.5, -0.5, -0.8)$ and $\tau = (0.6, 0.5, 0.6, 0.6)$ for (Tu, Tc, My, Fb), and $\varepsilon_{ik} \sim N(0, 1)$. The mean shares at $n = 120$ are 67%, 13%, 11% and 9%, respectively.

**Per-cell expression:** Every gene in every cell type receives independent log-scale noise, the two planted per-cell effects are added, and each cell type profile is closed to $10^6$ (CPM):

$$\tilde{x}_{ikg} = S_{gk} \exp\left(\sigma_x\, \varepsilon_{ikg} + 0.5\, f_i\, 1[k = \mathrm{My},\ g \in \{\mathrm{B1}, \mathrm{B2}\}] + 0.6\, r_i\, 1[k = \mathrm{Tu},\ g = \mathrm{L}]\right),$$

$$x_{ikg} = 10^6\, \frac{\tilde{x}_{ikg}}{\sum_{g'} \tilde{x}_{ikg'}} \qquad \text{(S26)}$$

where $\sigma_x = 0.1$ is the SD of the per-sample, per-gene noise, on the same log scale as the planted effects (0.5 and 0.6). Closing each profile keeps per-cell expression and abundance separate, such that $w_{ik}$ is the mRNA fraction of cell type k.

**Bulk counts:** The true bulk CPM is the composition-weighted sum, library sizes vary log-normally, and counts are Poisson:

$$Y_{ig} = \sum_{k} w_{ik}\, x_{ikg}, \qquad l_i = \mathrm{round}(30 \times 10^6\, e^{0.2\,\varepsilon_i}), \qquad c_{ig} \sim \mathrm{Poisson}\left(l_i\, Y_{ig}/10^6\right) \qquad \text{(S27)}$$

**Cell type-resolved expression:** In place of deconvolution, the true cell type proportions are rescaled such that they add up to the observed bulk CPM, as in the output of InstaPrism:

$$\hat{Z}_{ikg} = \frac{w_{ik}\, x_{ikg}}{Y_{ig}}\, y_{ig}, \qquad y_{ig} = 10^6\, \frac{c_{ig}}{\sum_{g'} c_{ig'}} \qquad \text{(S28)}$$

**Analysis:** Each simulated dataset was processed by:

- log2 CPM of $c_{ig}$ with edgeR;
- mRNA fractions $\hat{w}_{ik}$ from $\hat{Z}$ ($r \geq 0.9999$ with the true $w_{ik}$);
- two-factor LMDI blocks and Pearson residuals;
- studentized tests, with BH adjustment across the $K^2 = 16$ entries of each gene pair.

Overall, each planted signal was recovered in its intended block and in none of the blocks it was designed to avoid (expected results, **Supplementary Table 5**; recovery at default settings with $n = 120$, on the correlation scale and with BH-adjusted p from 1,000 permutations, **Supplementary Table 6**).

**Null calibration:** Gene pairs drawn at random from the background share no factor; hence, any E, M or P call is a false positive. The false-positive rate is the fraction of all $K^2$ entries with $p < 0.05$. We compared i) the plain and studentized permutation tests on 150 pairs at $n = 120$ (200 permutations each), and ii) the normal approximation on 250 pairs each at n = 25 and 50 (see **Statistical inference, Calibration**).

**Noise sensitivity:** We varied $\sigma_S$ and $\sigma_x$ over {0.1, 0.2, 0.3, 0.5, 0.75, 1, 1.5, 2, 2.5, 3}, one at a time, holding the other at its default ($\sigma_S = 1$, $\sigma_x = 0.1$), with 50 datasets per level (n = 120). Each dataset was scored by detection (the target entry has FDR < 0.05 in its intended block), mismatch (the target entry is significant in a block it should not appear in: E, M or P for A1–A2; M for B1–B2; E or P for L–R) and the null false-positive rate ($p < 0.05$ on 40 background pairs per dataset). Detection rates by per-cell noise are given in **Supplementary Table 7**.

Per-cell noise determined detection: detection in E dropped once $\sigma_x$ reached the planted effect size (0.5), and P lost power earlier. M held up best, since half of its signal is abundance, which per-cell noise does not affect. Signals were missed but not mismatched, with mismatch at 0–3% at every level of both parameters. Calibration held up to moderate noise: null false-positive rates of E and M were 4.9–6.2% up to $\sigma_x = 1$ and 6.0–7.0% at $\sigma_x$ = 2–3, whereas P became conservative (0.9% at $\sigma_x = 3$). Profile distinctness had little effect: across $\sigma_S$, detection remained at 92–100% and null false-positive rates at 4.5–6.4%. This is expected under the ground-truth deconvolution stand-in, since the planted genes have fixed levels; in real data, profile distinctness acts mainly through deconvolution accuracy, which this design does not test. Finally, read depth confounds the results at high noise: large log-normal noise inflates the share of background genes in each library, and at level 3 the planted genes fell from ~11 to ~6 log2 CPM, so part of the loss at high noise reflects fewer reads.

**Validation with scMultiSim:** We further validated CID with scMultiSim[42], which simulates single cells with a ground-truth GRN within each cell and ligand-receptor signaling between neighboring cells on a spatial grid.

- <u>Cohort construction</u>: each bulk sample is one spatial tissue of 400 cells (Tumor, Fibro, Tcell, Myeloid) with logit-normal composition, summed into a pseudobulk and drawn with Poisson sequencing noise at ~20 million reads. All tissues share the 100-gene, 6-TF GRN GRN_params_100, the gene identity vectors, the cell type identities, and two LR pairs with fixed cell type interaction factors (Tumor → Tcell and Fibro → Myeloid). We simulated 5 cohorts of 80 tissues.
- <u>Planted signals</u>: a samplewise factor drives TF80 in Myeloid cells only (15 GRN targets; expected E at Myeloid × Myeloid). A recruitment factor raises a ligand per Myeloid cell and Tcell abundance (expected M at Myeloid → Tcell). A pair of Tcell markers carries abundance only (expected A). The two spatial LR pairs are expected at their sender → receiver entries. Nulls are 200 gene pairs with no shared regulator or regulatory path.
- <u>Arms</u>: CID was applied to the ground-truth cell type proportions, and to InstaPrism deconvolution against a separately simulated single-cell reference (1,800 cells). A third arm used MuSiC cell fractions estimated against the same reference, allocated to cell type-specific expression with the reference mean profiles (equation (S30)); its bulk counts were rebuilt with the seed of each cohort, so that all arms share the same sequencing noise. As an upper bound, the same tests were applied to the true per-cell profiles (oracle).
- <u>Settings and patches</u>: In the options passed to scMultiSim’s sim_true_counts(), we set grn.effect = 3 and intrinsic.noise = 0.5; within its cci list, the ligand-receptor effect was set to 15 (the effect column of cci$params) and max.neighbors = 4. We patched scMultiSim 1.2.0 only so that tissues can form a cohort: a cell-level seed separate from the gene-level seed, fixed cell type identity means, and one fixed kinetic-parameter mapping for all tissues.

With ground-truth proportions and CPM-closed abundance, E detected 55% of TF80 → target edges at Myeloid × Myeloid (oracle 53%; AUROC 0.85 against null pairs, compared with 0.82 for the oracle and 0.28 for the bulk correlation). M detected the Tumor → Tcell CCI in 4 of 5 cohorts, and the Fibro → Myeloid CCI and Myeloid → Tcell recruitment in 5 of 5. No planted signal was called in a block it was designed to avoid. Null false-positive rates were 5.8–7.6% across cell types (oracle 4.9%) and 10–12% within cell types, where the oracle shows that unconnected genes do co-vary (18%). With share-scaled abundance, the rates rose to 21–50%. With InstaPrism, they rose to 13–34%, GRN edges leaked into M (53%), and the GRN AUROC fell to 0.72. With MuSiC (cell fraction $r = 0.990–0.998$), they were 7.5–22.5%, GRN edges leaked into M (56%), the Tumor → Tcell CCI was lost, and the GRN AUROC was 0.75; in the extended design, CID ranked the designed LR entries highest with MuSiC-inferred cell type-specific expression (AUROC 0.91, compared with 0.80 with InstaPrism), at a null false-positive rate of 38%. Because proportions sum to one, M at a receiver was also significant for a second, compositionally anti-correlated sender (e.g. Fibro → Tcell alongside Tumor → Tcell).

#### 7. Comparison of different deconvolution methods on real-gene pseudobulk

**Cells:** To evaluate deconvolution methods, we built pseudobulk cohorts from the melanoma scRNA-seq atlas of Biermann et al.[29]. We mapped its fine annotation to six cell types: tumor cells, CAFs, CD8 T cells (TCF7+, TOX+ and cycling), macrophages (MDM and MDM FTL+), endothelial cells and B cells (activated and naive). We split the patients into two halves (16 each): the reference half served as the single-cell reference for every method, and the cohort half for the cells to construct the pseudobulk samples subject to deconvolutions. We kept up to 1,500 cells per cell type and genes detected in at least 10 cells (13,546 cells, 22,386 genes).

**Design:** Each of three cohorts had n = 100 samples. Per sample, we drew independent standard-normal latent factors $u_1$–$u_4$ (co-regulation), $r_1$–$r_4$ (recruitment) and s (abundance only). Cell type proportions followed a logistic-normal model,

$$\eta_{ik} = \mu_k + 0.6\,\varepsilon_{ik} + 0.8\,r_{ij}\,[k = \text{receiver of } j] + 0.7\,s_i\,[k \in \{\text{CAF, Endothelial}\}],$$

$$\pi_{ik} = \frac{e^{\eta_{ik}}}{\sum_l e^{\eta_{il}}} \qquad (S29)$$

with $\mu = (-1.5, -0.5, -0.5, -1.2, 0, 1.6)$ for B, CAF, CD8 T, endothelial, macrophage and tumor. We drew $N_{ik} = \max(50, \text{round}(50{,}000\ \pi_{ik}))$ cells of each type with replacement from the cohort half and summed their counts per type ($A_{igk}$). Every gene in every cell type received independent biological variation, $A_{igk} \cdot \exp(0.3\ \xi_{igk} - 0.045)$ with $\xi_{igk} \sim N(0, 1)$. For co-regulation, both the sender gene in the sender type and the receiver gene in the receiver type were multiplied by $\exp(0.6\ u_{ij} - 0.18)$: HLA-A (tumor) → CD8A (CD8 T), MIF (tumor) → CD74 (macrophage), FN1 (CAF) → ITGB1 (endothelial) and SPP1 (macrophage) → CD44 (tumor). For recruitment, only the ligand in the sender type was multiplied by $\exp(0.6\ r_{ij} - 0.18)$, while $r_{ij}$ raised the abundance of the receiver type: CXCL9 (macrophage) → CXCR3 (CD8 T), VEGFA (tumor) → FLT1 (endothelial), CXCL13 (CD8 T) → CXCR5 (B) and CSF1 (CAF) → CSF1R (macrophage). TGFB1 (CAF) → TGFBR2 (endothelial) was left untouched as the abundance-only pair. We chose these pairs as well-characterized single-gene CellChatDB interactions in the melanoma TME that are present in the six cell types as a sender or a receiver. The co-regulation pairs represent programs that act within a sample, such as MHC-I presentation by tumor cells to CD8 T cells (HLA-A → CD8A) and SPP1-CD44 signaling between macrophages and tumor cells. The recruitment pairs represent chemokine and growth-factor axes that are known to draw their receiver cells into the tissue, i.e. CXCL9-CXCR3 for CD8 T cells, VEGFA-FLT1 for endothelial cells, CXCL13-CXCR5 for B cells and CSF1-CSF1R for macrophages, so that a ligand rising with receiver abundance is the expected biology. Bulk counts were Poisson draws at 20 million reads per sample (log-normal SD 0.2) from the summed profiles. As nulls, we sampled 150 single-gene CellChatDB LR pairs[50] that carried no planted gene, and tested them in every sender → receiver entry.

**Deconvolution arms:** The true cell type-specific expression of each cohort was scored as the first arm. We ran InstaPrism with the reference half (100 iterations), using its samplewise cell type-specific expression (Z) directly. For methods that estimate only fractions, and for the true cell fractions as a control, we allocated the bulk with the fractions $\hat{w}_{ik}$ and reference profiles $\varphi_{kg}$ (mean raw counts per reference cell, which also converts cell fractions into mRNA shares),

$$\hat{Z}_{ikg} = y_{ig} \frac{\hat{w}_{ik} \, \varphi_{kg}}{\sum_{l} \hat{w}_{il} \, \varphi_{lg}}, \qquad (S30)$$

and derived the mRNA fractions by CPM closure as for the main analyses. Fractions came from InstaPrism ($\theta$), MuSiC (weighted estimates, with patients of the reference half as subjects)[43], xCell (v1.1.0 on bulk CPM; the Melanocytes, Fibroblasts, CD8+ T-cells, Macrophages, Endothelial cells and B-cells scores rescaled to sum to one)[45] and CIBERSORT[44]. We applied the same fraction-based arms to the extended scMultiSim cohorts (five cohorts of 80 samples), with 15 markers per cell type (detected in ≥ 10% of cells) for CIBERSORT and five random pseudo-subjects for MuSiC.

**Evaluation:** We ran CID on the planted and null pairs in every cohort and arm (the true cell type-specific expression, InstaPrism Z, and the bulk allocated by equation (S30) with the true, InstaPrism, MuSiC, CIBERSORT or xCell cell fractions), kept entries whose genes were expressed in ≥ 5% of the reference cells of their cell type, and excluded null entries within one cell type, where genes co-vary through shared cells. Planted entries counted as detected at BH $q < 0.05$ (over all candidates of a cohort and arm) with the planted sign; the null false-positive rate was the fraction of null entries with $p < 0.05$; AUROC compared signed $-\log_{10} p$ of planted and null entries. We report each result with nominal and empirical-null p-values. Fraction accuracy was the Pearson correlation between estimated and true cell fractions per cell type.

### 8. Power analysis by sample size

**Design.** To estimate how many samples CID needs, we pooled the five scMultiSim cohorts of each design (400 tissues per design; see **Simulation framework**) and drew subsamples of $n$ = 20, 30, 40, 60, 80, 120 and 160 tissues (20 replicates each), 240 and 320 tissues (10 replicates each) and all 400 tissues, without replacement. Bulk counts (Poisson sequencing noise at ~20 million reads), log-normalization and InstaPrism deconvolution were computed once on the pool, since all are samplewise except the TMM factors. Each subsample was scored with four inputs: i) the ground-truth cell type proportions; ii) InstaPrism inferred cell type specific expressions; iii) MuSiC inferred cell type specific expressions (equation (S30)); and iv) cell type specific expressions from the true cell fractions, as the upper bound of allocation. In the extended design, we also scored the ground-truth proportions with the planted genes excluded from normalization (see **Supplementary Section 1.2**). All arms shared the same pool, the same bulk noise and the same subsamples.

**Metrics.** For each subsample and input, we ran CID on all planted and null pairs and recalibrated the E and M blocks against the empirical null (equation (S22)). The planted entries were the 15 TF80 → target edges at Myeloid × Myeloid for E, and the CCIs (two in the original design, eight in the extended design) and the Myeloid → Tcell recruitment at their designed sender → receiver entries for M; nulls were 200 gene pairs with no shared regulator. We recorded i) per-entry detection, the fraction of planted entries with empirical-null $p < 0.05$ at their designed entry; ii) discovery, the fraction of planted entries with BH $q < 0.05$ over all candidate entries of the block (planted, null and non-driven GRN pairs, every sender → receiver entry); iii) the null false-positive rate, the fraction of null entries with $p < 0.05$, with nominal and empirical-null p-values; and iv) the AUROC of $|t^{emp}|$ for planted against null entries. Results are means over replicates (**Supplementary Table 9**).

**MuSiC.** From the single-cell reference, we computed for each cell type k the relative abundance $\theta_{gk}$ of gene g averaged over subjects, its cross-subject variance $\sigma^2_{gk}$ and the average library size per cell $S_k$, with design matrix $D_{gk} = \theta_{gk} S_k$. As the simulated reference has no donors, its cells were split at random into five pseudo-subjects per cell type, as in the deconvolution benchmark. For each bulk sample with relative abundance $y_g$ (scaled by 100), an initial non-negative least squares fit of y on D gave q, and the fit was iterated with gene weights defined by

$$v_g = \frac{1}{\nu + r_g^2 + \sum_k (q_k S_k)^2 \sigma_{gk}^2}, \qquad (S31)$$

where $r_g$ is the residual of the previous fit and $\nu = 10^{-4}$, until the cell fractions $p_k = q_k / \Sigma_l q_l$ changed by less than 0.01 ($\Sigma_k |\Delta p_k|$). On the extended scMultiSim mixtures, our implementation reproduced the fractions from the MuSiC package used in the deconvolution benchmark (Pearson $r \geq 0.998$ per cell type; mean absolute difference 0.004). On the pooled bulk, MuSiC fractions correlated with the true cell fractions at $r = 0.990–0.998$ (original design) and 0.985–0.991 (extended design).

#### 9. Application to primary melanoma co-expression networks

**Cohorts and networks:** We used the bulk RNA-seq counts of three primary melanoma cohorts: TCGA SKCM (n = 103)[30], Kunz et al.[31] (n = 56) and Badal et al.[32] (n = 51). The MEGENA co-expression network[24] of TCGA SKCM was taken from our previous work[11], and the networks of the Kunz and Badal cohorts were built for this study. The bulk networks had ~50,000 edges over ~18,500 genes per cohort. As a comparator, we used MEGENA networks built from the tumor-specific expression of each cohort, i.e. the tumor cell component of the InstaPrism deconvolution, with the tumor-specific count matrices normalized to log2 CPM.

**Deconvolution:** Counts were TMM-normalized to log2 CPM with prior count of 2 and deconvolved by InstaPrism against the Biermann et al.[29] reference at cell-state resolution, with the “Undetermined” state removed (24 states). The cell type-resolved expression was then summed into 7 major cell types (B/plasma, endothelial, epithelial, myeloid, stromal, T/NK and tumor cells), and abundance was closed at $10^6$ CPM per cell type over all deconvolved genes ($w^{cpm}$). The percentage of cells expressing each gene in each major cell type was computed from the reference count matrix (GEO GSE200218) as the fraction of cells with a nonzero count, after excluding CNS, low-quality and contaminating cells.

**CID on network edges:** Every edge with both genes resolved by deconvolution (40,512, 41,361 and 40,639 edges in Kunz, Badal and TCGA) was decomposed into its $7 \times 7$ cell type × cell type entries by the two-factor LMDI, with the TMM size factor as a separate term. For each entry, we computed the total CID covariance and its abundance (A), co-regulation (E) and mixed (M) blocks, each scaled by the product of the bulk standard deviations ($\rho$), and their studentized statistics. The per-gene LMDI contributions were computed once per gene and combined over edges. P-values were taken from the normal approximation of the studentized statistics and BH-adjusted across edges within each entry and block. We did not apply the empirical-null recalibration here: MEGENA edges are preselected for strong bulk correlation, so most tested pairs are not null, which violates the assumption of the recalibration. An alternative null fitted per entry on 50,000 random non-edge gene pairs (both genes in ≥ 5% of reference cells) retained only 0–14 tumor edges per cohort.

**Cell type networks:** A within-cell type network for cell type $k$ kept the edges whose $(k, k)$ entry passed BH-adjusted $p < 0.05$ with $\rho \geq 0.01$ (tumor networks) or $\rho \geq 0.05$ (cell type signature analysis), with both genes detected in ≥ 5% of reference cells of $k$, using the total, co-regulation or abundance block; edge weights were the $\rho$ of that block. Dominant-edge networks kept the edges whose largest total entry was $(k, k)$ and carried at least half of a positive bulk correlation, with the same detection filter. As controls, the bulk network was restricted to edges with both genes detected in $\geq 5\%$ of reference cells of the cell type, either with bulk weights over all such edges or over the edges of the CID total network.

**DepMap:** We used the CRISPR gene effect (Chronos)[46] of DepMap Public 25Q3[59] for the 75 cell lines of the skin lineage. For each network, node strength was the sum of the weights of the edges of each gene (0 for genes absent from the network), over the genes of the bulk network with DepMap scores. For each cell line, we computed the Spearman correlation between node strength and gene effect, with BH adjustment across cell lines within each network and cohort. Networks were compared by paired Wilcoxon tests over cell lines.

**Perturbation signatures:** Differentially expressed genes after shRNA knockdown in A375 cells from LINCS[47] were taken at fold change $> 1.2$ and FDR $< 0.05$, keeping signatures with $\geq 5$ genes. For each knocked-down gene present in a network, we tested its 5-step neighborhood for enrichment of the up- and down-regulated genes by one-sided FET, with the union of the genes of the compared networks of the cohort as background and BH adjustment across signatures within each network, cohort and direction.

**Cell type signatures:** MSigDB C8 cell type signatures (v2025.1)[48] were restricted to the union of the genes of the three bulk networks and kept when they retained $> 5$ genes. Signatures were grouped into families by their names: T/NK (_T_CELL, _NK_CELL, TCELL, NK_CELL; 32 signatures), B/plasma (_B_CELL, PLASMA; 18), myeloid (MACROPHAGE, MONOCYTE, MYELOID, DENDRITIC; 46), stromal (FIBROBLAST, STROMAL, PERICYTE; 57) and endothelial (ENDOTHELIAL; 50). The genes of each within-cell type network were tested against every signature by one-sided FET with the same background, with BH adjustment across signatures within each network. Specificity was the fraction of signatures enriched (FDR $< 0.05$) in the matched family minus the mean fraction in the other four families. As a size control, we drew 20 random gene sets of the same size as each CID network from the genes of the bulk network detected in ≥ 5% of reference cells of the cell type, and computed their specificity in the same way.

#### 10. Application to immune checkpoint blockade cohorts

**Cohorts:** We analyzed pre-treatment melanoma bulk RNA-seq from four ICB cohorts: Liu et al.[33] (anti-PD-1), Riaz et al.[34] (nivolumab, ipilimumab-naive and ipilimumab-progressed patients pooled), and Gide et al.[35] (anti-PD-1 alone, and anti-PD-1 + anti-CTLA-4). Liu was analyzed from its deposited raw counts. Riaz and both Gide cohorts were obtained from the CIDE compendium[68], which provides gene-level log2(TPM + 1) with clinical annotations. We did not use the other CIDE melanoma cohorts: Hugo et al.[36] has overall survival only and was used only as an independent check (see below), the PFS annotation of Cui et al. (2021) is identical to its OS event vector (a curation error), and the response coding of Campbell et al. (2023; n = 20) could not be resolved.

**Response groups:** In Liu, patients were grouped by their best overall response by RECIST (BR in the clinical annotation of Liu et al.[33]): responders (RE) had a complete or partial response (CR/PR), and non-responders (NR) had stable or progressive disease (SD/PD). Since the CIDE cohorts lack RECIST labels, we used progression-free survival (PFS) as a surrogate: patients with PFS ≥ 182 days (6 months) were RE, patients who progressed before 182 days were NR, and patients censored before 182 days were excluded. Each cohort was analyzed separately by response group (**Supplementary Table 10**).

**Rebuilding counts from TPM:** For the CIDE cohorts, we rebuilt expected counts from TPM. Given the CIDE value $v_{ig} = \text{log2}(\text{TPM}_{ig} + 1)$ of gene g in sample i, and the length $L_g$ of gene g, defined as the union of its exons in GENCODE v44 (basic annotation; exons merged per gene symbol)[49], the expected count is defined by

$$\mathrm{TPM}_{ig} = 2^{v_{ig}} - 1, \qquad c_{ig} = \mathrm{round}\left(D \cdot \frac{\mathrm{TPM}_{ig} L_g}{\sum_{g'} \mathrm{TPM}_{ig'} L_{g'}}\right) \qquad (S32)$$

where $D = 3 \times 10^7$ is a nominal sequencing depth. Since $\mathrm{TPM}_{ig} \propto c_{ig} / L_g$, this inverts the length normalization up to the per-sample depth, which TMM normalization then removes. Genes without a GENCODE length (3 per cohort) were dropped. The rebuilt counts were then processed exactly as raw counts (TMM normalization, log2 CPM with prior count 2, deconvolution and CPM-closed abundance; see above). We assessed the reconstruction against the deposited raw counts of the Riaz cohort (GEO GSE91061; hg19 knownGene, Entrez IDs mapped to symbols by org.Hs.eg.db) by i) per-gene Pearson correlation of TMM log2 CPM across samples, ii) agreement of gene-gene correlations, and iii) re-running the deconvolution and CID on the raw counts with the same NR and RE samples, also restricting the rebuilt counts to the raw-count gene universe (20,419 genes).

**Ligand-receptor pairs:** We retrieved interactions from CellChatDB.human[50] and kept those annotated as secreted signaling, those with a cytokine ligand, and those whose ligand or receptor matches an immune checkpoint family (PD-L1, TIGIT, CD226, CTLA4, SIRP, BTLA, CD96, PDCD, LAG, CD27/CD70, OX40, TIM, galectins, TNF and HLA), i.e. 1,350 interactions over 579 genes. Multi-subunit ligands and receptors were expanded into every ligand subunit × receptor subunit gene pair. The ligand is always gene g in sender cell type k, and the receptor is gene h in receiver cell type l. A sender → receiver call for an interaction requires every subunit gene pair to pass the significance and detection filters. The same interaction set was tested in every cohort; the testable gene pairs depend on the genes measured in each cohort (777 in Liu to 831 in Riaz), and cross-cohort summaries use the 764 gene pairs (~430,000 entries per response group) testable in all four cohorts.

**Per-cohort analysis:** Each cohort and response group was deconvolved by InstaPrism against the same Biermann et al.[29] reference at cell-state resolution (24 states), with abundance closed at $10^6$ CPM per cell state ($w^{cpm}$) and the TMM size factor as a separate LMDI term (see **Size factor as a separate term**). CID was run over the 1,350 CellChatDB interactions. Since the nominal p-values of the co-regulation and mixed blocks are anti-conservative on deconvolved bulk (**Supplementary Figure S5**), the co-regulation block, the mixed block and its two halves were recalibrated against the empirical null of each sender → receiver entry and response group, estimated from all tested gene pairs whose genes were detected in ≥ 5% of reference cells of their cell states (see **Empirical-null recalibration**); the abundance block used the theoretical null. Entries were called at BH-adjusted $p < 0.05$ within each gene pair, with both genes detected in ≥ 5% of reference cells of their cell states, and $|\rho| \geq 0.01$ (effect floor). All settings were identical across cohorts. Pearson-residual calls (**Figure 6a**) use the theoretical null.

**Cross-cohort summary:** Over the common entries, we measured i) concordance between every pair of cohorts as the Spearman correlation of entry effect sizes ($\rho$) over entries called in either cohort, per block and response group, together with their sign agreement; and ii) replication as the number of entries called in the same block and response group in at least two cohorts. To assess replication against chance, we computed the expected number of entries called in ≥ 2 cohorts if calls were placed independently in each cohort at its observed call rate.

**Mixed-block halves:** For a cross-state entry (ligand gene 1 in sender state k, receptor gene 2 in receiver state l), the mixed block is the sum of two covariances, which we tested separately for a focused set of axes:

$$\mathrm{M}_{\mathrm{send}} = \frac{\mathrm{Cov}(\mathrm{a}_{1\mathrm{k}},\, \mathrm{e}_{2\mathrm{l}})}{\mathrm{sd}(\mathrm{T}_1)\,\mathrm{sd}(\mathrm{T}_2)}, \qquad \mathrm{M}_{\mathrm{recv}} = \frac{\mathrm{Cov}(\mathrm{e}_{1\mathrm{k}},\, \mathrm{a}_{2\mathrm{l}})}{\mathrm{sd}(\mathrm{T}_1)\,\mathrm{sd}(\mathrm{T}_2)} \qquad (\mathrm{S}33)$$

where a and e are the LMDI abundance and per-cell expression contributions of each gene and cell state to the centered log bulk, and T is the log-normalized bulk. $M_{send}$ couples sender abundance with per-cell receptor expression in the receiver; $M_{recv}$ couples per-cell ligand expression in the sender with receiver abundance, i.e. a recruitment-like signal in the strict sense. Each half was tested with the same studentized statistic as the full blocks, $t = \Sigma x_i y_i / \sqrt{(\Sigma x_i^2 y_i^2 - (\Sigma x_i y_i)^2 / n)}$ over the n samples of a response group, with x and y the centered contributions, and recalibrated against the empirical null of its entry estimated from all tested gene pairs, as for the full blocks. The tested axes were MHC-I (HLA-A, -B, -C, -E, -F) → CD8A/CD8B/CD8B2 from tumor cells into cycling T cells and TOX+ CD8+ T cells; CXCL9/10/11 → CXCR3 from cycling myeloid cells, monocytes, MDM, CAFs and tumor cells into cycling T cells and NK cells; XCL1/XCL2 → XCR1 from cycling T cells and NK cells into cDC1; IFNG → IFNGR1/IFNGR2 from cycling T cells and NK cells into tumor cells; HLA-E → KLRC1/KLRK1 from tumor cells into NK cells and cycling T cells; and CXCL13 → CXCR3/CXCR5.

**Combination across cohorts:** For every entry tested in all four cohorts, the per-cohort recalibrated statistics of the co-regulation block, the mixed block and its two halves were combined by Stouffer’s method, $Z = \Sigma_c t_c / \sqrt{4}$, with two-sided p-values BH-adjusted across the sender × receiver entries of each gene pair and $\rho$ averaged over cohorts. The abundance block was combined on its theoretical statistics. An entry was called significant at FDR $< 0.05$ with $|\text{mean } \rho| \geq 0.01$ and the same sign as Z in $\geq 3$ of 4 cohorts. For the focused axes (Mixed-block halves), we report the Stouffer Z and the rank of each entry among all tested gene pairs of the same sender → receiver entry.

**Pooled per-sample view:** To inspect the receiver half of CXCR3 chemokines across cohorts, the centered per-sample contributions (per-cell ligand expression e in the sender, and receiver abundance a from the receptor, with the size factor contribution separate) were divided by their standard deviation within each cohort and response group, pooled over the four cohorts (NR $n = 133$, RE $n = 109$), and summarized by Spearman correlation. Standardizing within cohort removes between-cohort differences in scale, so each cohort contributes in proportion to its sample size. These correlations are nominal and not calibrated against the empirical null, and we report them as exploratory.

**Cell type networks:** For each CellChatDB pathway[50], ligand-receptor results were aggregated into three directed sender → receiver cell type networks: abundance (A block), co-regulatory (E block) and recruitment (receiver half of the mixed block, $M_{recv}$). An interaction was called for a sender → receiver pair when every ligand × receptor-subunit gene pair passed BH-adjusted $p < 0.05$ and $|\rho| \geq 0.01$, with both genes detected in ≥ 5% of reference cells of their cell states; its effect was the mean $\rho$ over its gene pairs. Each edge sums the called interactions of the pathway, with strength $\Sigma|\rho|$ and sign from $\Sigma\rho$. For the ICB cohorts, entries were first combined across the four cohorts by Stouffer’s method (see **Combination across cohorts**), on the recalibrated statistics for the co-regulatory and recruitment networks. MHC-I interactions with CD8B2 were excluded from the MHC-I networks, as CD8B2 reads may not be separated from CD8B.

**Abundance × co-regulation quadrants:** To read the abundance and co-regulation blocks together, the cohort-combined entries were averaged per CellChatDB pathway and per pathway × sender → receiver (edge), using cross-cell type entries with both genes detected in ≥ 5% of reference cells and excluding CD8B2. Each unit was placed in a quadrant by the signs of its mean co-regulation (x) and abundance (y) $\rho$: Q1 (+E, +A), Q2 (−E, +A), Q3 (−E, −A) and Q4 (+E, −A). At the pathway level, each axis was tested against a competitive null of 10,000 random sets of the same number of LR gene pairs, each with all its sender → receiver entries, which retains the dependence between the entries of a gene pair; Z is the deviation from the null mean in null standard deviations. At the edge level, Z was the mean of the entry Stouffer Z over the edge’s gene pairs (recalibrated statistics for co-regulation), which assumes fully dependent gene pairs and is therefore conservative. The two axes were combined by a chi-square test with 2 degrees of freedom and BH-adjusted within each response group, and a unit was called at $q < 0.05$ with $|Z| \geq 1.96$ on both axes. NR and RE were compared on the mean $\rho$ instead of $Z$, since $Z$ grows with sample size: pathway-level differences were tested against the same competitive null, and for each unit we reported the per-cohort differences and the number of cohorts sharing the sign of the combined difference; at the edge level, a difference was called consistent when it had the same sign in $\geq 3$ of 4 cohorts on both axes. The pathway-level tests use the effect sizes only and are therefore unaffected by the recalibration.

**Direct test of response differences:** A CID call in one response group only does not test the difference between groups, since the groups differ in size and calls near the significance threshold flip between groups by chance. We therefore tested NR − RE differences directly by permuting the response labels of whole samples within each cohort. For a pathway × sender → receiver triplet with gene pairs $(g, h) \in P$, sender $k$ and receiver $l$, the abundance and co-regulation $\rho$ of each gene pair were computed within each response group $G$ of cohort $c$ from the samplewise LMDI contributions (Eq. (S10)), recomputed on the samples of that group with the size factor as a separate term, and averaged over the gene pairs of the triplet. The test statistic for block $b$ was the NR − RE difference of this mean, averaged over the $C = 4$ cohorts:

$$\Delta^{\mathrm{b}} = \frac{1}{\mathrm{C}} \sum_{\mathrm{c}=1}^{\mathrm{C}} \left( \bar{\rho}^{\mathrm{b}}_{\mathrm{NR,c}} - \bar{\rho}^{\mathrm{b}}_{\mathrm{RE,c}} \right), \qquad \bar{\rho}^{\mathrm{b}}_{\mathrm{G,c}} = \frac{1}{|\mathrm{P}|} \sum_{(\mathrm{g,h}) \in \mathrm{P}} \rho^{\mathrm{b}}_{\mathrm{G,c}} (\mathrm{g, h;\ k, l}), \qquad \mathrm{b} \in \{\mathrm{A, E}\}$$

In each of $B = 5{,}000$ permutations, the response labels were shuffled among the samples of each cohort independently, keeping the group sizes, and $\Delta^b$ was recomputed, including the LMDI contributions and their within-group centering. The two-sided p-value was $p = \left(1 + \sum_{b=1}^{B} 1\left[\,|\Delta_b^* - \bar{\Delta}^*| \geq |\Delta - \bar{\Delta}^*|\,\right]\right)/(B + 1)$, where $\bar{\Delta}^*$ is the mean of the permutation distribution. For each cohort, we also report the permutation z-score of its own difference, $(\Delta_c - \text{mean } \Delta^*_c) / \text{SD}(\Delta^*_c)$, and their Stouffer combination, $Z = \Sigma_c z_c / \sqrt{C}$, which weights the cohorts equally. P-values were BH-adjusted over the triplets and blocks tested (7 triplets × 2 blocks).

The seven candidate triplets were chosen by the consistency of their NR − RE difference across cohorts (same sign in ≥ 3 of 4 cohorts on the tested block), irrespective of their quadrant call.

This permutation differs from the within-group permutation discounted above (see **Rationale for studentization**). There, the contributions of one gene were shuffled against those of the other within a group, which breaks the composition-dependent scaling that the two genes share, and the null distribution becomes too narrow. Here, whole samples are reassigned between the response groups, so that each sample keeps all its genes and its composition together, and samples are exchangeable between groups under the null of no response difference. Since the LMDI contributions are recomputed in every permuted group, the null distribution also includes the centering of the contributions within each group. A label permutation tests equality of the joint distribution in the two groups, and not equality of $\rho$ alone; hence, when the groups differ in the spread of the contributions, it can be anti-conservative or conservative. For the MHC-I → CD8 axis, where the groups differed in spread (see below), we therefore also estimated the standard error of each cohort’s difference by 2,000 bootstrap resamples of samples within each response group, and combined the cohorts by inverse-variance weighting, which allows unequal spread.

**Checks of the MHC-I → CD8 axis:** Four further checks were run on the same samplewise contributions. (i) The spread of the per-cell expression contribution was compared between groups by a Brown-Forsythe test[74] on absolute deviations from the group median, scaled within cohort and adjusted for cohort. (ii) The label permutation above was applied per gene pair and per sender (2,000 permutations), and the NR − RE difference of each MHC-I gene pair was ranked among all LR gene pairs of the same sender → receiver entry. (iii) The per-cell IFNG contribution of cycling T cells was correlated with the per-cell HLA-B contribution of tumor cells, and the HLA-B × CD8A correlation was recomputed as a partial correlation given a bulk interferon score, i.e. the mean z-score of log2(TPM + 1) of STAT1, IRF1, TAP1, PSMB9,

PSMB8, GBP1, GBP5, B2M, NLRC5, IRF9, IFI35 and PARP14 (Riaz and both Gide cohorts), with or without first regressing the score on the log abundance of tumor, T cell and myeloid states. (iv) The per-cell HLA-B contributions were correlated between sender cell states, and the tumor and non-tumor contributions were each tested against CD8A per cycling T cell given the other. Correlations were combined over cohorts by Stouffer’s method on Fisher-transformed values; these Z values are nominal and were not recalibrated against the empirical null.

**Leave-one-cohort-out and independent cohort:** For the two triplets with a nominally significant difference, we repeated the label permutation test on each subset of three cohorts, with the same permutation draws (5,000 per cohort) and the same statistic. As an independent check, we applied the test to the pre-treatment melanoma cohort of Hugo et al.[36] (13 NR and 14 RE), prepared from the CIDE compendium and deconvolved as the Riaz and Gide cohorts. Since HLA-A was not available in this cohort, the triplets were restricted to the gene pairs present in its inputs (**Supplementary Table 21**).

#### 11. Spatial validation of the recruitment-like block

**Slide-seqV2 data:** We used the Slide-seqV2[53] spatial transcriptomes of melanoma metastases from Biermann et al.[29] (GEO GSE185386): 16 sections from 11 patients, i.e. 11 sections of brain metastases from 7 patients (MBM05 × 3, MBM06, MBM07, MBM08, MBM11 × 3, MBM13 and MBM18) and 5 sections of extracranial metastases from 4 patients (ECM01 × 2, ECM06, ECM08 and ECM10).

**Single-nucleus reference:** To match the nuclear and spatial readouts, we built the InstaPrism reference from the snRNA-seq nuclei of Biermann et al.[29] only, after removing doublets, contaminating, undetermined, low-quality and CNS cells (24 cell states, 108,456 nuclei). As in refPrepare(), raw counts were summed per state over genes detected in > 20 nuclei (30,692 genes), normalized to sum to one per state, floored at $10^{-8}$ and renormalized. The percentage of nuclei expressing each gene was computed per state and used as the detection filter of CID.

**Tiles as pseudobulk samples:** Each section was cut into square tiles on a fixed grid, the bead counts of each tile were summed, and tiles with ≥ 20,000 UMI and ≥ 50 beads were kept as pseudobulk samples. We chose the tile size on the three deepest sections (MBM07, MBM11 rep2 and ECM10; 25–31 million UMI) by comparing 100–500 µm tiles for the number of tiles and the number of ligand-receptor genes detected in at least half of them. 200 µm tiles gave 166–173 tiles per section with a median of 143,082–186,298 UMI per tile, and 160–329 ligand-receptor genes detected in ≥ 50% of tiles, compared with 104–192 for 100 µm tiles, whereas ≥ 300 µm tiles left fewer than 90 tiles. Two third replicates had too few beads to tile (MBM05 rep3 and MBM11 rep3; 6,307 and 9,627 beads), and two sections were nearly pure tumor (MBM07 and MBM13), leaving 12 sections with 116–194 tiles each (median 61,321–180,977 UMI per tile).

**Deconvolution and CID across tiles:** Tile counts were scaled to CPM and deconvolved by InstaPrism against the single-nucleus reference at cell-state resolution, and the cell type-resolved expression was obtained by allocating each tile’s CPM over states in proportion to the posterior state fractions and reference profiles (equation (S30)), with abundance closed at $10^6$ CPM per state over all deconvolved genes ($w^{cpm}$). The tile bulk was TMM-normalized to log2 CPM with prior count 2. Within each section, CID was run across tiles on the ligand-receptor interactions defined above, restricted to genes detected (≥ 1 count) in ≥ 50% of tiles (285–638 genes per section) and to cell states that made up ≥ 1% of the tile mRNA in ≥ 10% of tiles (3–7 states), by cid_lr_workflow() with the two-factor LMDI, the size factor contribution separate and the empirical-null recalibration per sender → receiver entry. A cross-state entry (ligand subunit × receptor subunit gene pair, sender state $k \neq$ receiver state $l$) was called in the receiver half of the mixed block ($M_{recv}$; equation (S33)) at BH-adjusted $p < 0.05$ and $|\rho| \geq 0.01$, with ≥ 5% of reference nuclei expressing the ligand in k and the receptor in l. Unlike the ICB analysis, a call here is a single gene pair, without requiring every subunit gene pair of the interaction to pass.

**Marker-defined bead classes:** As ground truth independent of the deconvolution reference, each bead was assigned to one of six classes by marker counts alone: tumor (MLANA, PMEL, TYR, DCT, TYRP1; ≥ 2 counts in total), myeloid (C1QA, C1QB, C1QC, CD163, CD14, LYZ, TYROBP, FCER1G, P2RY12, CX3CR1), stromal (COL1A1, COL1A2, COL3A1, DCN, LUM, RGS5), endothelial (PECAM1, VWF, CLDN5, CDH5), T/NK (CD3E, CD3D, CD2, CD8A, NKG7, GZMB) and B/plasma (JCHAIN, MZB1, CD79A), each with ≥ 1 count. Beads that reached the threshold of no class or of more than one class were left unassigned. Reference states were mapped to these classes (tumor cells → tumor; MDM, monocytes, cycling myeloid cells, microglia, dendritic and mast cells → myeloid; CAFs and pericytes → stromal; endothelial cells → endothelial; T, NK, Treg and Tfh-like cells → T/NK; B and plasma cells → B/plasma).

**Bead assignment rule:** The marker sets are canonical lineage genes fixed before the analysis, taken neither from the snRNA-seq reference nor from the deconvolution, so the classes do not depend on the reference used by CID. For each bead, we summed the raw UMI counts of the genes in each marker set (Slide-seqV2 beads are ~10 µm). A marker class was called present when its summed count reached the threshold (≥ 2 for tumor, ≥ 1 for the other five). A bead was assigned only when exactly one class was present; beads with no class or with two or more classes were left unassigned and excluded from the sender and receiver sets, and no cell type was imputed for them. Across the 16 sections (460,206 beads), 53.0% of beads were assigned: 81.6% tumor, 12.8% myeloid, 3.6% stromal, 0.9% endothelial, 0.6% T/NK and 0.4% B/plasma, with the myeloid and stromal share higher in the brain metastases MBM06, MBM08 and MBM11 (**Supplementary Table 12a**).

**Ligand-dependent receiver enrichment:** For each section, radius $r \in \{25, 50, 100, 200\}$ µm, sender class k, receiver class l and ligand g tested by tile CID, we took the sender beads with ≥

3 neighbors within r (fixed-radius nearest neighbors; dbscan, Hahsler et al.[73]), required ≥ 100 of them, and computed for each sender bead b the fraction $f_b$ of its neighbors within r that belong to class l. This extends the cell-proximity (neighborhood) enrichment tests of Giotto and Squidpy[54,55] by conditioning on ligand detection in the sender bead, an idea related to the ligand-conditioned spatial models of MISTy[56]. To compare sender beads with and without the ligand at the same sequencing depth, using log total UMI as the depth covariate[69], we then fitted

$$f_b = \beta_0 + \beta_1 \, 1[y_{bg} > 0] + \beta_2 \mathrm{log} u_b + \varepsilon_b, \qquad t_g = \hat{\beta}_1 / \widehat{se}(\hat{\beta}_1) \qquad (S34)$$

where $y_{bg}$ is the count of ligand g on bead b and $u_b$ its total UMI, i.e. whether sender beads expressing the ligand have more receiver neighbors than sender beads that do not, at the same depth. Ligands detected on fewer than 10 sender beads, or absent from fewer than 10, were skipped. As in the empirical-null recalibration of CID, t was recalibrated across all tested ligands of the same section, radius, sender and receiver class (≥ 20 ligands):

$$z_g = \frac{t_g - \mathrm{median}_{g'}(t_{g'})}{\max(\mathrm{IQR}_{g'}(t_{g'})/1.349,\ 1)} \qquad (S35)$$

**Comparison of tile calls with bead enrichment:** The tile CID entries were mapped to class pairs and collapsed into axes of ligand × sender class × receiver class, keeping entries with ≥ 5% expressing nuclei and different sender and receiver classes. An axis was called if any of its entries was called in $M_{recv}$, abundance-only if any entry was called in the abundance block (BH-adjusted $p < 0.05$, $|\rho| \geq 0.01$) and none in $M_{recv}$, and uncalled otherwise. Each axis took the sign of the $M_{recv}$ $\rho$ of its strongest called entry (or of its strongest entry if uncalled), and the bead statistic was signed accordingly ($s \cdot z$), so that a positive value means agreement in direction. Called and abundance-only axes were each ranked against uncalled axes by AUROC (Mann–Whitney) at each radius. We assessed the significance of the called axes by permuting the called labels among axes within each sender × receiver class pair (300 permutations; p =

(number of permuted AUROC ≥ observed + 1) / 301). For patients with two sections (MBM05, MBM11 and ECM01), the calls of one section were also evaluated on the beads of the other. Summaries across sections used the sections with ≥ 3 evaluable called axes.

#### 12. Computational complexity

For $n$ samples, $G$ genes, $K$ cell types and $P$ gene pairs, the per-gene LMDI decomposition costs $O(nGK)$ time and stores three $n \times G \times K$ arrays (abundance, co-regulation and size factor contributions). Each block of the $K \times K$ cell type covariance of a gene pair costs $O(nK^2)$, so that testing $P$ pairs costs $O(PnK^2)$ time and $O(PK^2)$ memory for the output table, and the empirical null adds $R$ random gene pairs at the same per-pair cost, $O(RnK^2)$. We benchmarked CID on the TCGA primary melanoma inputs ($n = 103$, $K = 7$; single thread, 2.1 GHz Intel Xeon; **Supplementary Table 24**). Runtime grew linearly with the number of gene pairs (2.2 s for 2,500 pairs to 32.7 s for 40,000 pairs, ~0.8 ms per pair), with sample size (1.9, 3.2 and 6.3 s for 25, 50 and 103 samples at 10,000 pairs) and, for the per-gene decomposition, with gene count (0.8 s for 1,000 genes to 7.0 s for 8,000 genes), whereas moving from 7 cell types to 24 cell states (a 12-fold increase in $K^2$) increased the pair runtime 8-fold (2.2 to 17.7 s for 2,500 pairs).

In practice, CID on a primary melanoma network (~40,600 edges, plus 50,000 random gene pairs for the empirical null) took 1.2–2.1 min per cohort, and the LR analysis of an ICB cohort (1,350 CellChatDB interactions in both response groups, with the empirical null) took 3.6–3.9 min, after InstaPrism deconvolution (52 s for the 103 TCGA samples on 2 cores). Testing all pairs among the 15,843 deconvolved TCGA genes ($\sim 1.3 \times 10^8$ pairs) would take ~28 h on a single thread by extrapolation, with an output table of ~6.5 kB per pair at $K = 7$. CID is therefore applied to a pre-selected set of gene pairs, such as network edges or LR pairs, and the computation parallelizes across pairs, since pairs are independent given the per-gene contributions.
